# Single-specimen long-read genomics uncovers diverse patterns of genome evolution across tardigrades

**DOI:** 10.64898/2026.12.12.773528

**Authors:** Witold Morek, Lewis Stevens, Amjad Khalaf, Łukasz Michalczyk, Mark Blaxter

**Author notes:** Corresponding author: Witold Morek. Research Institute for Microbial Diseases (RIMD), Osaka University, 3-1 Yamadaoka, Suita, Osaka 565-0871, Japan. Joint Senior Authors (Łukasz Michalczyk, Mark Blaxter).

## Abstract

Tardigrades, commonly known as water bears, are microscopic ecdysozoan animals famous for their ability to withstand extreme environmental conditions, including long-term desiccation and freezing. Understanding the mechanistic basis of tardigrade extremotolerance promises to impact advances in healthcare and biotechnology. To date, genomic resources for tardigrades remain scarce, and do not represent the diversity of the phylum. This is largely because tardigrades are small, with around 1,500 cells per specimen, meaning genomic analysis has required amassing many thousands of individuals to yield sufficient DNA and RNA. The currently available genomes are thus derived from a few species, representing limited diversity, that can be readily cultured. Here, we employed a new ultra-low-input protocol, Picogram Input Multimodal Sequencing, to generate long-read genomic and transcriptomic data from individual specimens of 13 tardigrade species that represent the major terrestrial lineages. We used these data to generate genome assemblies that are of equivalent or higher quality to existing genomes. Using the transcriptomic data from the same specimens, we predict from 13,000 to 26,000 genes in each species. These high-quality genomes permit a first exploration of genome biology across tardigrade diversity. The high contiguity of the genomes allowed us to explore the conservation of synteny in the phylum. Our analysis of protein-coding gene structure revealed a remarkable, ancestral genome-wide loss of introns in echiniscids, where ∼40% of genes were intronless. We identified contrasting distributions and copy-number evolution of genes associated with extremotolerance. Notably, phylogenetic analysis supported three independent horizontal acquisitions of bacterial catalases throughout the phylum. We also recovered complete genomes of novel Rickettsiales bacteria, which are likely tardigrade endosymbionts, along with a parasitic microsporidian. Together, our results highlight the potential of single-individual genomics for otherwise difficult-to-sequence meiofauna, and reveal deep differences in genome architecture and independently evolved protein repertoire across Tardigrada.

## Introduction

Tardigrades, also known as water bears, are microscopic eight-legged animals that inhabit a broad range of habitats across all ecosystems [1]. Tardigrades are famous for their outstanding cryptobiotic abilities that allow them to survive extreme environmental conditions, including direct exposure to the near-absolute zero temperatures and vacuum of outer space (e.g. [2–5]). However, not all tardigrades exhibit cryptobiosis [6] and the molecular mechanisms of extremotolerance likely evolved independently in different lineages [7]. Most research on tardigrade molecular genetics and extremotolerance is carried out on a small number of relatively closely related, parthenogenetic species that can be maintained in culture [8]. This necessarily limits understanding, and, as in other areas in biological science, it is likely that a wider phylogenetic sampling of tardigrade species will be transformative in elucidating mechanistic details of their extraordinary traits.

Anhydrobiosis, the ability to withstand complete desiccation, is intensively studied in tardigrades (e.g. [8–10]). Alongside expansions of known animal stress-resistance genes (e.g. catalases, Cu/Zn superoxide dismutases or glutathione S transferases), a number of tardigrade-specific protein families have been implicated in tardigrade anhydrobiosis [7,10,11]. Tardigrade-specific proteins involved in resistance to temperature and desiccation are classified into sequence families, named after their localisations (cytosolic abundant heat-soluble, CAHS [12]; mitochondrial abundant heat-soluble, MAHS [13], secretory abundant heat-soluble, SAHS [12]), their function (e.g. Damage suppressor, Dsup [14]) or after the first species they were found in (e.g. *Echiniscus testudo* abundant heat-soluble, EtAHS [15]). A common feature of these proteins is the presence of substantial regions that are predicted to be natively disordered (i.e. they do not form a stable secondary structure in solution). Likely this natively disordered property is critical to their roles in extremotolerance. While individual species possess different numbers of copies of these proteins, there is no clear link between gene copy number and cryptobiotic potential [7], suggesting that regulation of transcription may be of crucial importance [11,16].

The majority of work on extremotolerance has focussed on just two model species with high quality genomes, *Hypsibius exemplaris* [17] (previously identified as *Hypsibius dujardini* [18]), and *Ramazzottius varieornatus* [11,14,19]. Both of these species are members of superfamily Hypsibioidea, in the order Parachela within the class Eutardigrada [20]. This relatively close phylogenetic relatedness limits the generality of conclusions drawn, and makes it difficult to disentangle the roles of loci in general tardigrade biology from extremotolerance specifically. More than 1,500 tardigrade species have been described, but their true diversity is undoubtedly underestimated [21]. Tardigrade taxonomy is largely stable at the level of orders, and superfamilies, but the exact relationships within and between families remain an area of active research (e.g. [22–25]). The two classes, Heterotardigrada and Eutardigrada [26], split about ∼550 million years ago [27,28]. Whereas Eutardigrada is predominantly limno-terrestrial, most heterotardigrade lineages are marine, with only single species-rich monophyletic family Echiniscidae found in terrestrial habitats.

As with other meiofaunal taxa, genomic analysis of tardigrades has been limited by the small amount of DNA and RNA that can be obtained from a single specimen. Individual tardigrades are microscopic, with average body lengths of less than 0.5 mm, and contain around 1,500 cells [29]. Currently known tardigrade genome sizes are in the 50-150 Mb range, meaning that individual animals contain only 150 to 450 pg of DNA. Most genome sequencing technologies require masses in the microgram to multi-nanogram range, meaning that genome sequencing of tardigrades (and other meiofauna) has focussed on those few species that have been maintained in culture and are thus available in bulk [10]. Recently, approaches that can successfully generate high-quality genomic DNA through long-range amplification from meiofaunal specimens have been developed [30,31]. Coupled with high-accuracy long reads, these protocols allow us to approach the genomics of tardigrade diversity unbiased by our ability to culture the organisms or collect the several thousand individuals needed for standard genomics methodologies.

Here, we deploy a recently developed method, picogram input multimodal sequencing (PiMmS; [32,33]) and long read sequencing to generate genomes and transcriptomes of single individuals representing 13 species from both tardigrade classes, Heterotardigrada and Eutardigrada. We include high quality, complete genomes for the three major limno-terrestrial orders (heterotardigrade Echiniscoidea, and eutardigrade orders Apochela and Parachela). We use these genomes to explore the evolution of chromosomal synteny and patterns of heterozygosity in sexual and parthenogenetic species, and identify a striking pattern of genome-wide loss of introns in Echiniscidae. The high quality of the genomes permits detailed analyses of the evolution of previously-identified cryptobiosis-related gene families across the phylum, including those enhancing resistance to oxidative stress and tardigrade-specific proteins. Additionally, we recovered complete genomes of organisms sequenced alongside the tardigrades, which include previously unknown tardigrade-specific bacterial cobionts and parasitic microsporidia. More broadly, the ability to generate high-quality genome resources from even the smallest specimens promises to be transformative in understanding the full diversity of Earth’s biota.

## Results

### High-quality reference genomes from individual tardigrades

Using the PiMmS protocol [32], we processed a total of 32 specimens belonging to 13 species (1 to 6 specimens per species), representing the three limno-terrestrial orders (heterotardigrade Echiniscoidea and eutardigrade Apochela and Parachela; Supplementary Table 1). We generated between 4.9 and 19.0 Gb of PacBio HiFi data per individual tardigrade, with read N50 values ranging from 7.4 to 10.5 kb (Table 1; Supplementary Table 2). Estimated coverage ranged from 13- to 90-fold. For three parthenogenetic species (*Echiniscus dentatus*, *Milnesium tardigradum* and *Milnesium simonae*) read sets from multiple individuals from the same collection were pooled prior to assembly to increase sequencing coverage. The raw reads were assembled using hifiasm [34]. We screened the primary assemblies for sequences derived from non-target organisms, identifying and removing up to 1973 contigs (mean 234) that mostly matched bacterial species (discussed below). The assemblies were also purged of haplotypic duplication. The span of the cleaned assemblies ranged from 67.7 Mb (*Echiniscus meridionalis*) to 191.7 Mb (*Macrobiotus polonicus*). Importantly, the assemblies of five Echiniscidae species are the first reference genomes available for the class Heterotardigrada.

**Table 1.** Metrics of newly sequenced Tardigrade genomes.

| **Species** | **ToLID\*** | **assembly span [Mb]** | **number of contigs** | **contig N50 [kb]** | **contig L50** | **BUSCO\*\* completeness [%]** | **heterozygosity [%]** |
|---|---|---|---|---|---|---|---|
| **Class Heterotardigrada, Order Echiniscoidea, Family Echiniscidae** |  |  |  |  |  |  |  |
| *Barbaria jenningsi* | ttBarJenn2 | 104.9 | 1,126 | 157.2 | 208 | 78.9 | 1.60 |
| *Echiniscus quadrispinosus* | ttEchQuad1 | 91.6 | 531 | 339.5 | 70 | 81.2 | 1.61 |
| *Echniniscus meridionalis* | ttTesMeri1 | 67.7 | 513 | 215.7 | 106 | 78.8 | 0.39 |
| *Echiniscus dentatus* | ttEchDent1, ttEchDent2 | 109.9 | 1,084 | 205.3 | 161 | 78.4 | 3.15 |
| *Echiniscus draconis* | ttEchDrac2 | 126.0 | 2,628 | 66.3 | 577 | 78.9 | 2.07 |
| **Class Eutardigrada, Order Apochela, Family Milnesiidae** |  |  |  |  |  |  |  |
| *Milnesium tardigradum* | ttMilTard1, ttMilTard2 | 83.4 | 67 | 2,019.9 | 10 | 89.8 | 0.04 |
| *Milnesium variefidum* | ttMilVari1 | 87.0 | 959 | 155.4 | 114 | 87.8 | 1.93 |
| *Milnesium eurystomum* | ttMilEury3 | 107.7 | 71 | 3,637.9 | 10 | 90.6 | 0.26 |
| *Milnesium simonae* | ttMilSimo1, ttMilSimo2, ttMilSimo3 | 68.3 | 48 | 5,259.1 | 6 | 90.5 | 0.13 |
| *Milnesium gagei* | ttMilGage2 | 90.8 | 102 | 1,534.7 | 16 | 90.6 | 0.02 |
| *Milnesium emersoni* | ttMilEmer2 | 102.2 | 237 | 1,177.1 | 28 | 91.0 | 0.01 |
| **Class Eutardigrada, Order Parachela, Superfamily Macrobiotoidea, Family Macrobiotidae** |  |  |  |  |  |  |  |
| *Macrobiotus polonicus* | ttMacPolo2 | 191.7 | 1,458 | 283.0 | 183 | 89.8 | 2.30 |
| *Macrobiotus scoticus* | ttMacScot4 | 136.5 | 54 | 8,636.2 | 6 | 89.8 | 3.45 |

\* ToLID: Tree of Life Identifier, an alphanumeric code that uniquely identifies each specimen from which genome data is generated. See https://id.tol.sanger.ac.uk/.
\*\*BUSCO metazoa\_odb10 gene set

The assemblies were highly contiguous, with contig N50 values up to 8.6 Mb, with a mean of 1.7 Mb (Fig. 1A, Table 1). Several assemblies included likely chromosome-length contigs, some exceeding 10 Mb in length. Quality assessment using Benchmarking Using Single Copy Orthologues (BUSCO; eukaryota_odb10 gene set [35]) identified completeness ranging from 78.4% to 91.0% (mean 83.4%). There were noticeable differences in assembly quality between eutardigrades and heterotardigrades. Eutardigrades had a higher contiguity than heterotardigrades (mean contig N50 2.84 Mb vs 0.20 Mb; Mann-Whitney U-test exact two-tailed p = 0.045), suggesting intrinsic differences in achievable contiguity of the genomes, perhaps due to repeat content. Eutardigrades also had a higher BUSCO completeness (mean 90.0% vs 79.2%; p = 0.002; Fig. 1B), a finding that may reflect assembly quality. However, eutardigrade genome assemblies that had contiguities comparable to those of heterotardigrades still showed a higher BUSCO completeness, suggesting that the reduced scores for heterotardigrade genomes may be a product of a phylogenetic bias in BUSCO gene sets, an issue that has been reported in other lineages [36,37]. Overall, our PiMmS assemblies were comparable to, and in some cases exceeded, the quality of publicly available tardigrade genome sequences generated using bulk extractions from several thousand individuals.

**Figure 1:**
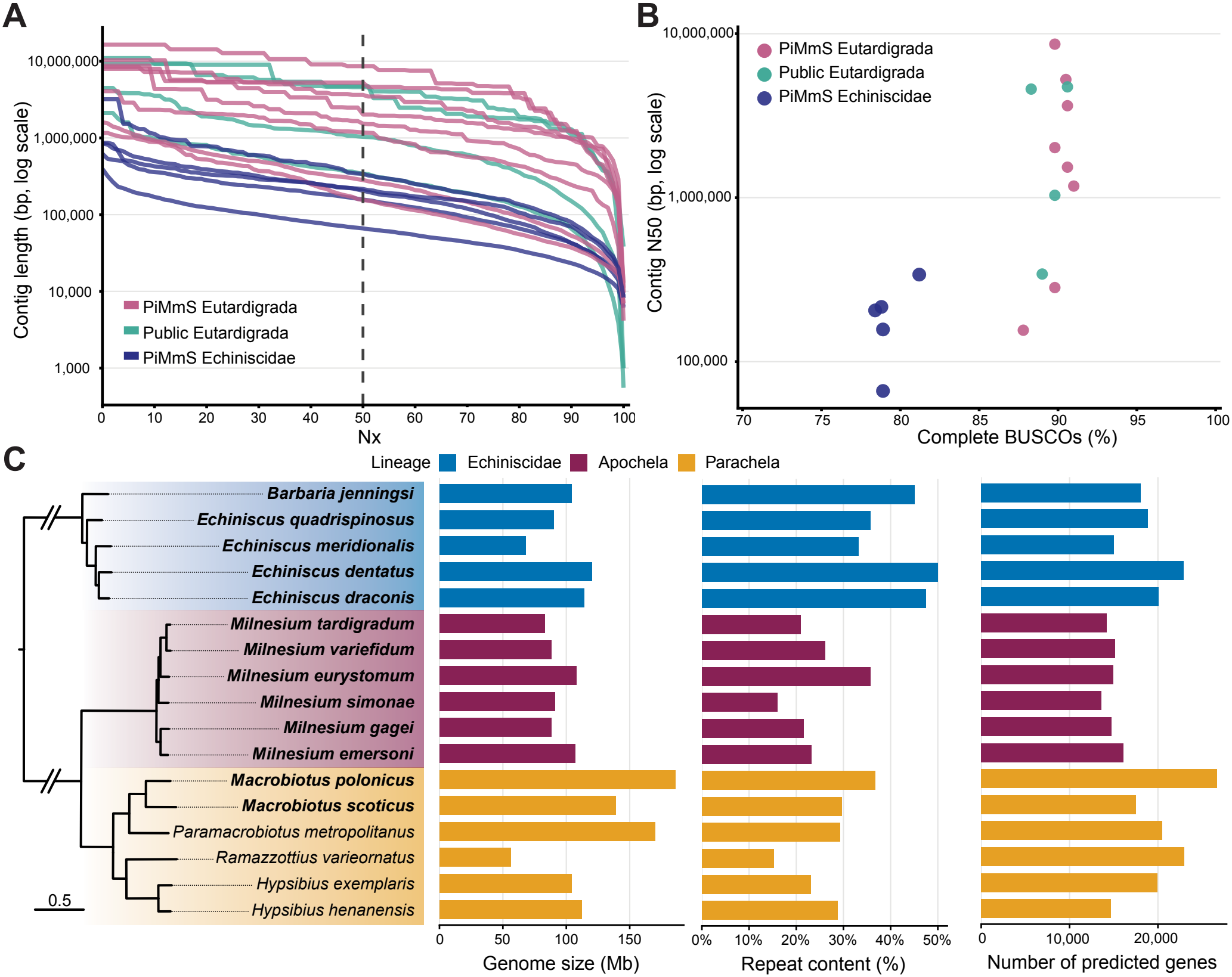
Thirteen new and four previously sequenced tardigrade genomes. A. Nx Plot showing the contiguity of the newly generated tardigrade genome assemblies compared to previously published assemblies. Representatives of publicly-available Eutardigrada, PiMmS-sequenced Eutardigrada, and PiMmS-sequenced Echiniscidae are shown in different colours. The x-axis is the Nx metric, corresponding to fraction of the total assembly span, while the y-axis shows the contig length in bp. B. Scatter plot of BUSCO completeness (eukaryota_odb10 gene set) compared to assembly N50 of Tardigrada genomes. Points are coloured as in part A. C. Phylogeny of newly sequenced (in **bold**) and previously published tardigrade species (regular font); bar plots from left to right show variation of genome size (assembly span), repeat content and number of predicted genes. Colours indicate Echiniscidae (blue), Apochela (burgundy) and Parachela (orange).

### Genome annotation using single-specimen cDNA

We also isolated full-length poly(A) cDNA from some of the same individuals as the genome data using the PiMmS protocol. We sequenced cDNA from 10 species, generating between 0.45 and 3.60 Gb of PacBio HiFi data per individual. These transcriptome datasets had read N50 values of approximately 1.3 kb, with the exception of *Barbaria jenningsi*, with N50 of 697 bp (Supplementary Table 3). After filtering, between 0.5 M and 3.8 M, reads with poly(A) tails per species were retained. Excluding *Barbaria jenningsi*, BUSCO completeness scores for the unassembled transcriptomes ranged from 63.1% to 90.5%.

We predicted protein-coding genes in our new genomes using the long-read transcriptome data, using the BRAKER pipeline [38–40] followed by two rounds of refinement with PASA [41] (see Methods). We inferred between 13,397 to 26,701 protein-coding genes. These gene counts were similar to those predicted by others for the previously publicly available tardigrade genomes [11,42]. Clear phylogenetic differences in gene number were apparent (Fig. 1C), with *Milnesium* species (order Apochela) consistently possessing fewer predicted genes (average ∼14,700) than the other examined lineages (average ∼19,900). The predicted proteomes show BUSCO completeness scores ranging from 81.6% to 94.9% (mean 89.6%). In all but one case (*Macrobiotus polonicus*), BUSCO completeness of the predicted proteome exceeded that obtained from the corresponding genome assembly (Supplementary Table 5). Proteome BUSCO completeness was markedly higher in Eutardigrada than in Heterotardigrada (mean 93.3% vs 83.4%, respectively), which was consistent with differences observed in the analysis of genome assemblies.

The repetitive content of genome assemblies, annotated with Earl Grey [43], ranged from 16.0% in *Milnesium simonae* to 49.9% in *Echiniscus dentatus* (mean 32.8%). Repeat fraction also showed a clear phylogenetic pattern (Fig. 1C): Apochela had the lowest proportion (23.9% on average), Parachela intermediate (33.1%), and the Echiniscidae the highest (42.3%). In each species, 47.6–86.0% of the total repetitive sequence was not assigned to a repeat class, as expected given the scarcity of information on repetitive elements in tardigrades [44]. Among the classified fraction of repeats, the most abundant classes were long interspersed nuclear elements (LINE retrotransposons; especially abundant in Echiniscidae), DNA transposons (Echiniscidae and Apochela), and the “other” category (which included simple repeats, microsatellites, and RNA-associated repeats; abundant in Parachela) (Supplementary Table 4).

### Heterozygosity levels vary across reproductive modes

In dioecious (male-female) species, heterozygosity is expected to reflect demographic history, effective population size, and population structure. However, in parthenogenetic species (i.e. at least facultatively), contrasting heterozygosity patterns may arise depending on how cell division occurs. Generally speaking, in meiotic (automictic) parthenogenesis, reduction in the number of chromosomes followed up by their duplication results in an immediate loss of heterozygosity, whereas, in ameiotic (mitotic/apomictic) parthenogenesis, homologous chromosomes diverge and thereby heterozygosity increases with time.

The high quality sequencing data derived from single tardigrade individuals allowed us to directly measure heterozygosity and infer different reproductive modes. We estimated genome-wide heterozygosity by aligning PacBio HiFi long reads to the corresponding assemblies and identifying heterozygous single nucleotide polymorphisms (SNPs). Heterozygosity estimates obtained from read mapping were generally concordant with estimates obtained from k-mer spectra using GenomeScope2 (Fig. 2B–C; Supplementary Table 2). Differences between the approaches were associated with datasets with lower coverage, such as *Milnesium variefidum*, or complex k-mer profiles derived from samples containing substantial non-target sequence, as in *Macrobiotus polonicus*.

**Figure 2:**
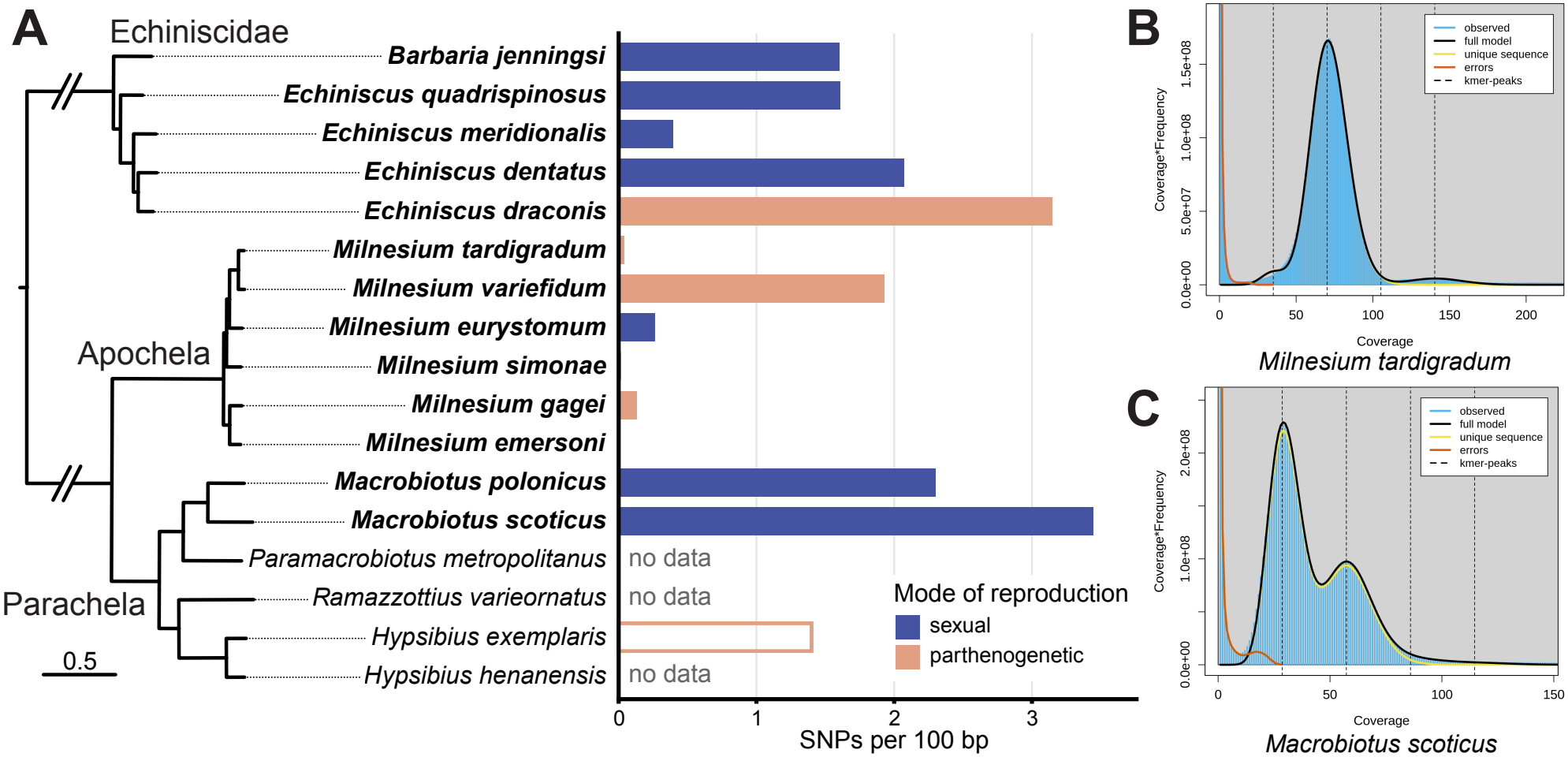
Genome wide heterozygosity and reproductive mode in tardigrades. A. The levels of heterozygosity, expressed as the number of SNPs per 100 bp, among the investigated species. Publicly available genomes were generated from pools of specimens, meaning we could not infer the heterozygosity; the estimate for *Hypsibius exemplaris* is from [45] who quantified genome-wide heterozygosity from single-individual sequencing data and independently confirmed heterozygosity at selected loci using PCR-based genotyping. B. K-mer (31-mer) spectra plot generated with GenomeScope2 of *Milnesium tardigradum*, as an example of highly homozygous parthenogenetic species. C. K-mer (31-mer) spectra plot generated with GenomeScope2 of *Macrobiotus scoticus*, as an example of highly heterozygous dioecious species.

Levels of heterozygosity were highly variable between species, ranging from 0.01% in the most homozygous genome (in *Milnesium tardigradum*) to 3.45% in the most heterozygous (in *Macrobiotus scoticus*; see Fig. 2A for more details). Across our dataset, levels of heterozygosity were bimodal: species had heterozygosity of either ≤0.51% or ≥1.58%,. While we recognise that our sample set is small, there was no clear relationship between the mode of reproduction and heterozygosity level (Fig. 2A). Dioecious species showed considerable variation in heterozygosity, from 0.21% in *Milnesium eurystomum* to 3.45% in *Macrobiotus scoticus*. Parthenogenetic species occurred among both the least- and most-heterozygous taxa (e.g. 0.01% in *Milnesium tardigradum,* 1.93% in *Milnesium variefidum* and 2.39% in *Echiniscus dentatus*), suggesting that these species most likely exhibit distinct modes of parthenogenesis.

Heterozygosity among echiniscids (Heterotardigrada) had a wide range, from 0.36% in *Echiniscus meridionalis* to 3.15% in *Echiniscus draconis* (mean for the five species: 1.67%). Among *Milnesium* species (Apochela) heterozygosity was comparatively low, ranging from 0.01% in the parthenogenetic *Milnesium tardigradum* to 0.51% in dioecious *Milnesium eurystomum*; with the single exception of the strongly heterozygous parthenogenetic *Milnesium variefidum* (1.93%; mean for the six species: 0.37%). The two dioecious *Macrobiotus* species (Parachela) were highly heterozygous (2.32–3.35%), even though *Macrobiotus polonicus* was sampled from a laboratory strain, maintained in a continuous culture for nearly a decade prior to sequencing and therefore potentially subject to inbreeding.

### Chromosome synteny is detectable within Parachela but not across Eutardigrada

The pattern of karyotype evolution in tardigrades remains almost entirely unknown. Cytogenetic observations in a few species have demonstrated haploid chromosome counts of 5 to 7, with triploid and tetraploid species and populations described [42,46–48]. Genomic data have been critical in resolving the dynamics of karyotype evolution in many taxa, including the definition of ancestral linkage group sets that model the likely karyotype of the last common ancestors of major taxa [49]. Only two chromosome-level tardigrade genomes have been published, those of *Hypsibius henanensis* (N = 6; [42]) and *Hypsibius exemplaris* (N = 5; [46]). While our assemblies are not chromosome-level, their high contiguity, especially the very long, near-chromosome length contigs, allowed us to run an initial analysis of synteny conservation in Tardigrada. We annotated all genomes with the Arthropoda BUSCO gene set (1,013 genes; 62.1–76.0% completeness) and compared the positions of shared BUSCO genes in pairwise Oxford dot plots.

The chromosome-level assemblies of *Hypsibius henanensis* and *Hypsibius exemplaris* showed strong chromosome-scale synteny and extensive collinearity, with a single fusion or fission event. BUSCO genes located on chromosome 4 (chr4) and chr6 of *Hypsibius henanensis* are found predominantly on chr1 of *Hypsibius exemplaris* (Fig. 3A). The next-most phylogenetically related species, *Ramazzottius varieornatus*, also within superfamily Hypsibioidea, retained recognisable syntenic blocks, including collinear fragments, particularly those corresponding to chr4 of *Hypsibius henanensis*. Thus, while gene-order and linkage-group synteny is conserved within Hypsibioidea, this has already decayed in comparisons outside *Hypsibius*.

**Figure 3.**
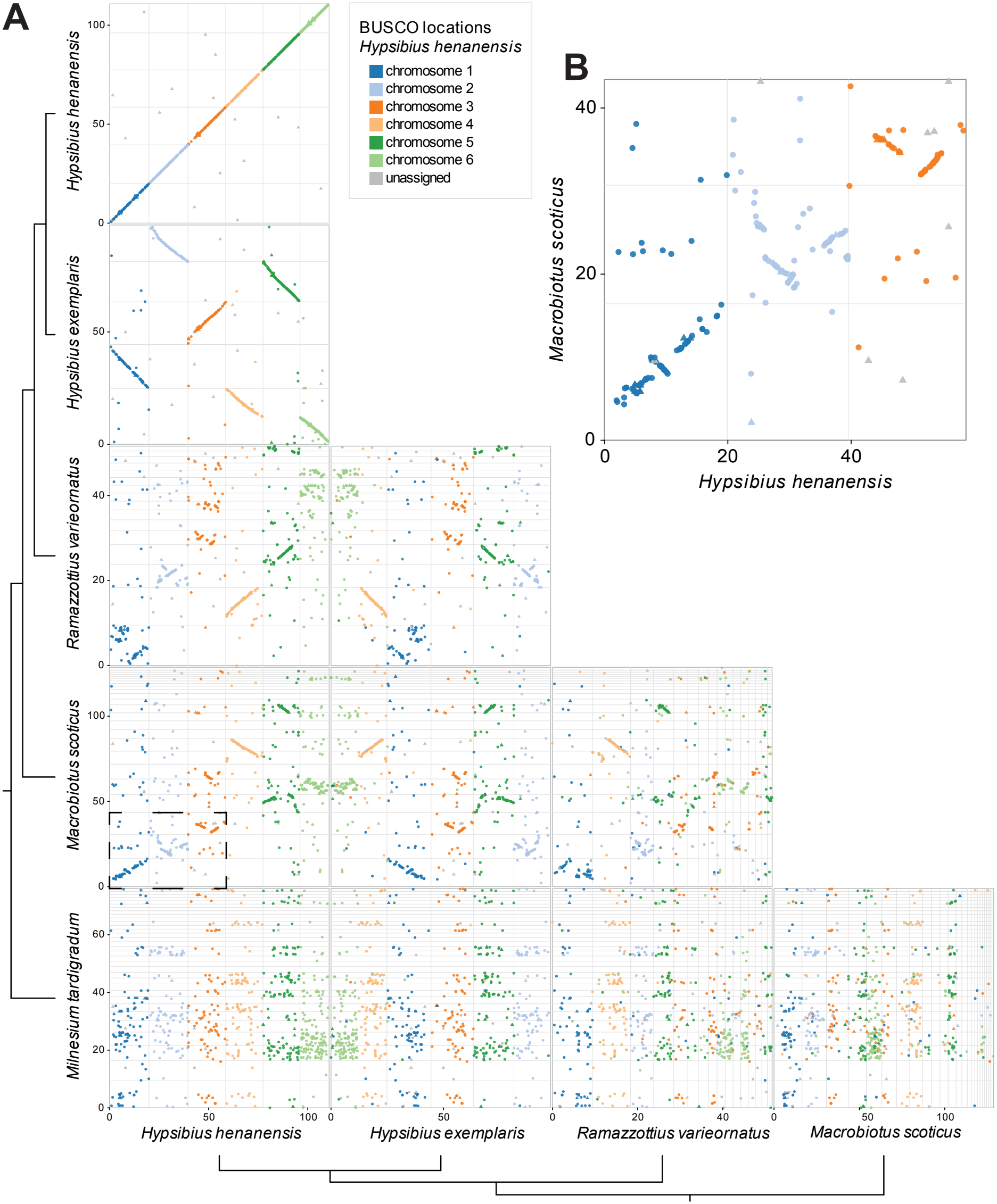
Synteny between tardigrade genomes. D. Oxford dot plots of BUSCO genes mapped between five tardigrade species: *Hypsibius henanensis, Hypsibius exemplaris, Ramazzottius varieornatus, Macrobiotus scoticus* and *Milnesium tardigradum*. Colours refer to the position of BUSCO genes on the Hypsibius henanensis chromosomes. Only contigs ≥1 Mb are shown. X and Y axes scales are in megabases. The schematic phylogeny shows the relationships between the compared species. The dashed rectangular indicates the enlarged section shown in panel B. E. Synteny between the three longest contigs of *Macrobiotus scoticus* and chromosomes 1-3 of *Hypsibius henanensis*.

Conservation of synteny with *Hypsibius* decayed further deeper into tardigrade phylogeny. In the more distantly related *Macrobiotus scoticus*, belonging to a different superfamily within Parachela (Macrobiotioidea), blocks of linkage synteny were still recognisable, including regions with gene order synteny spanning local inversions compared to *Hypsibius henanensis* chr4 (Fig. 3B). Comparisons between *Macrobiotus scoticus* and *Paramacrobiotus metropolitanus* also revealed smaller collinear blocks distributed across multiple contigs (Supplementary Figure 1). The observed pattern suggests that reconstruction of the ancestral linkage groups of Parachela might be possible.

In comparisons involving *Milneisum*, no syntenic conservation was evident, with BUSCO genes originating from multiple *Hypsibius henanensis* chromosomes occurring together on individual *Milnesium* contigs (Fig. 3; Supplementary Figure 1). A direct comparison between *Milnesium eurystomum* and *Milnesium tardigradum* revealed distinct blocks of corresponding BUSCO genes but little conservation of gene order (Supplementary Figure 1).

Finally, in echiniscids, assessment of synteny conservation was compromised by the generally lower assembly contiguity achieved. However, even in the longer contigs no large-scale syntenic conservation was detected, either in comparison to chromosomal *Hypsibius* assemblies or between heterotardigrade assemblies (Supplementary Figure 1). Together, our results suggest presence of distinct genome organisation across major tardigrade lineages.

### Analysis of gene structure evolution identifies major intron loss in Echiniscidae

The new tardigrade assemblies had a nearly three-fold variation in span, from 68 Mb to 192 Mb. Since genome size evolution can be driven by changes in repeat and mobile element content, changes in gene number and changes in gene structure, including changes in the number and length of introns, we analysed these characteristics in all available assemblies. Repeat content (linear R^2^ = 0.72) and total protein coding gene count (linear R^2^ = 0.66) were positively correlated with total genome span (Fig 1C), suggesting that much of the difference in span was driven by changes in these features. However, we also noted a remarkable pattern in gene structure evolution across the phylogeny.

First, we compared the number of exons per gene, median exon length, and median intron length across species (Fig. 4A), which revealed pronounced differences between Heterotardigrada (Echiniscidae) and Eutardigrada (Apochela and Parachela). Echiniscids had substantially fewer exons per gene and markedly longer exons than eutardigrades, together with an exceptionally high proportion of single-exon genes, which exceeded 40% in all examined species (Fig. 4A). This proportion is among the highest recorded for animals [50]. The high proportion of intronless genes was not driven by lineage-specific or poorly supported gene predictions: when the analysis was restricted to conserved single copy orthologues shared among all seventeen examined species, 37% to 45% of genes were single-exon in echiniscids, whereas substantially lower proportions were observed in eutardigrades (Supplementary Figure 2). The long-read transcriptome data independently supported this marked reduction in intron density. Among expressed loci reconstructed directly from splice-aware cDNA alignments, 42 to 51% of heterotardigrade loci were classified as intronless, compared with only 4 to 10% in eutardigrades (Supplementary Table 6). Finally, we examined whether unusual splice-site usage could result in unrecognised introns and contribute to the observed pattern. Annotation-derived introns were overwhelmingly canonical, with >99% of GT-AG splice junctions across all analysed genomes. This was independently supported by over 12,000 high-confidence splice junctions derived directly from long read cDNA alignments, of which 98.7% were GT-AG and 99.6% belonged to the recognised GT-AG, GC-AG or AT-AC classes. Finally, we explicitly searched for missed introns within single-exon loci (N = 9,654) and found only a single candidate in *Barbaria jenningsi*. Together, these analyses indicate that the high prevalence of intronless genes in echiniscids represents a genuine feature of their gene architecture rather than an artefact of gene prediction.

**Figure 4.**
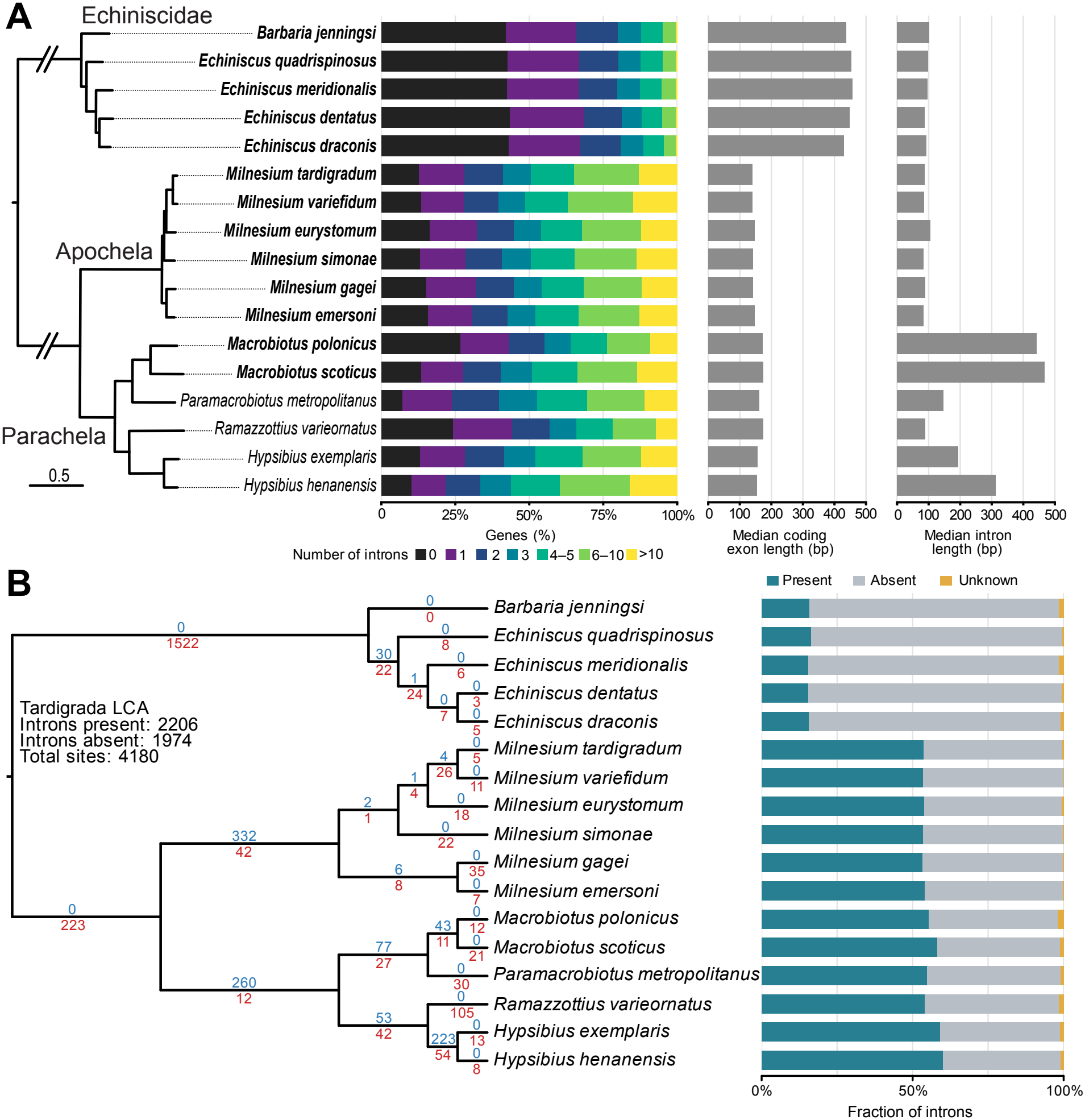
Tardigrade gene architecture and evolution of introns. A. Pattern of number of introns per gene, the median length of exons, and the median length of introns across sequenced Tardigrada. B. Schematic phylogeny of Tardigrada showing Dollo parsimony reconstruction of intron evolution among orthologous proteins present in a single copy among all species (under the assumption of an intron-rich ancestor). The numbers above or below branches indicate gains (in blue) and losses (in red) of introns. The stacked barplot indicates the fraction of present, absent and unknown state of introns in each species. Only introns where homology was confidently called (i.e. not allowing for any base pair difference in the position within the inferred coding transcript alignment) were analysed.

We investigated how strongly intronless loci are conserved among the five echiniscid species. To account for gene duplication and orthology relationships, we compared intronless genes using hierarchical orthogroups (HOGs) inferred with OrthoFinder (see following section), restricting the analysis to HOGs where all members were intronless (N = 5,948). Within this set, 42 to 46% were shared across all five echiniscids, whereas only 4 to 9% comprised species-specific HOGs (Supplementary Figure 3). We identified 4,180 homologous intron positions in 417 single-copy orthologous loci present in each of 17 the tardigrade species, and reconstructed intron gain and loss along the phylogeny using Dollo parsimony. Ambiguous root states were resolved in favour of ancestral intron presence, consistent with an intron-rich animal ancestor [51,52]. We identified a major loss of introns along the branch leading to the last common ancestor of the sampled Echiniscidae. In contrast, Eutardigrada showed a mixture of intron gains and losses (Fig. 4B). Analogous analysis restricted to Echiniscidae species (2,529 loci with 5,060 homologous intron positions) indicated a pattern of a generally balanced ongoing gain and loss of introns (675 losses *vs* 574 gains; Supplementary Figure 4), similar to that seen in Eutardigrada.

Intronless genes can be formed through retrocopy formation, where a reverse-transcribed, spliced mRNA (i.e. already lacking introns) is inserted back into the genome via LINEs [53]. As noted above, LINEs were common in echinscid genomes (Supplementary Table 4). If recent retrotranspositions were responsible for a substantial proportion of these genes, we would expect to be able to identify highly similar multi-exon parental homologues for some or all of the intronless genes. We compared all the single-exon genes from each echiniscid species (6,387 to 9,792 genes) against the respective genomes to identify potential multi-exon homologous matches. Under stringent similarity and coverage criteria (≥70% sequence identity and ≥80% coverage), we found that only 2.1 to 6.6% of the loci (137–649) had close, near-full-length multi-exon homologs. Thus, only a small subset of single-exon genes was consistent with a parent–retrocopy relationship, meaning retroposition is unlikely to account for the widespread occurrence of intronless genes in Echiniscidae.

### Protein orthogroup repertoires differ across tardigrade lineages

We used OrthoFinder [54] to cluster the predicted tardigrade proteins into orthogroups (OGs) and examine the conservation and distribution of protein-coding gene families across tardigrades. The number of OGs per species was considerably less variable than the number of predicted protein-coding genes, ranging from 7,806 to 9,560 OGs compared with 13,397–26,701 genes (Fig. 1). Differences among the three sampled lineages were nevertheless apparent, with *Milnesium* species having the smallest OG repertoires (mean ∼7,960 OGs per species), whereas echiniscids had the largest (mean ∼9,310). Across all species 19,562 OGs were identified, of which 5,409 were detected in all three orders. The number of OGs detected exclusively within a single order differed substantially, with 4,972 restricted to Parachela and 4,713 to Echiniscoidea, compared with only 1,918 in Apochela (Fig. 5A). Only 417 OGs were universal strict single-copy orthogroups but this may be partly underestimated by residual haplotype duplication in some genome assemblies (Supplementary Table 2). We next examined how gene family copy number contributes to proteome size and OG diversity. At the protein level, 50–78% of proteins belonged to OGs represented by multiple copies within a given species, indicating that multi-copy gene families contribute substantially to total proteome size (Supplementary Fig. 5).

**Figure 5:**
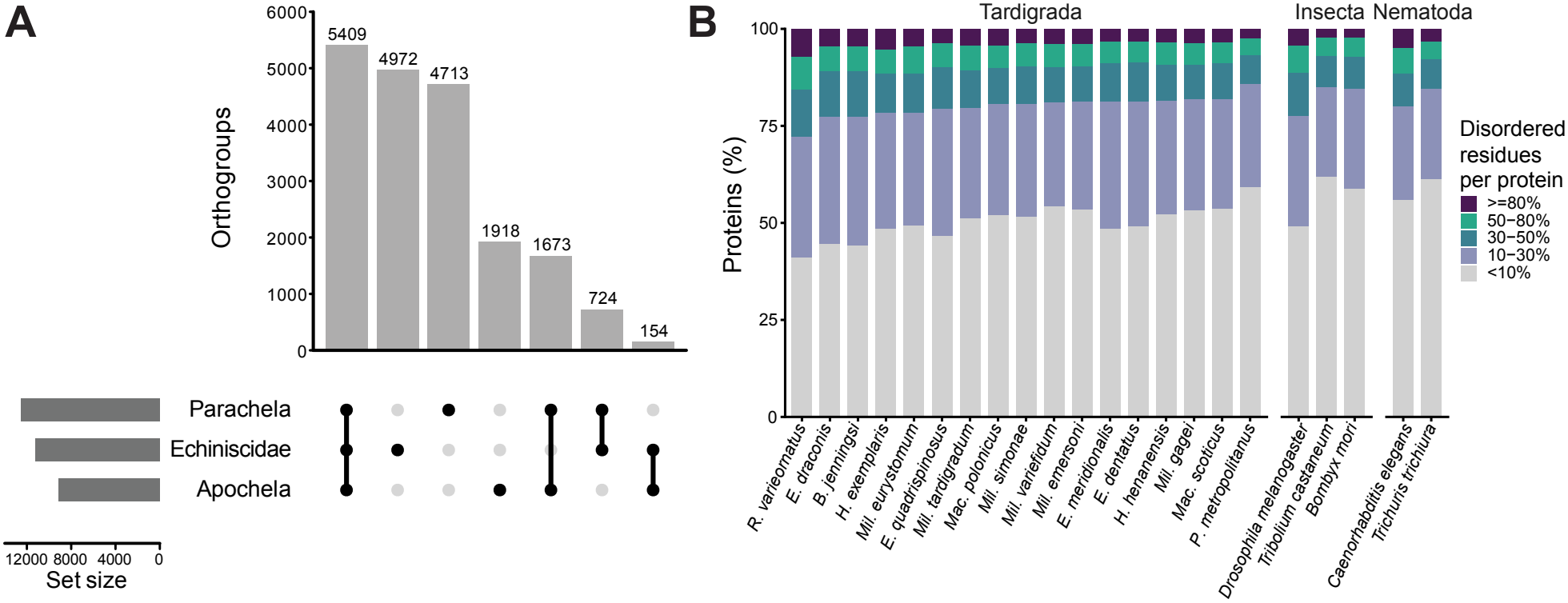
Distribution of orthogroups and proportions of intrinsically disordered proteins among tardigrades. A. Upset plot illustrating the distribution of shared and lineage-restricted orthogroups, clustered by lineage (Echiniscidae, Apochela, Parachela). Note the high number of unique OGs within Echiniscidae and Parachela but not Apochela. B. Fraction of intrinsically disordered proteins present among tardigrade proteomes, compared with five other representatives of Ecdysozoa. Proteins with >30% of residues indicated as disordered were classified as intrinsically disordered proteins. The genera abbreviations are as follows: *H.* = *Hypsibius*; *B.* = *Barbaria*; *E.* = *Echiniscus*; *Mac*. = *Macrobiotus*; *Mil*. = *Milnesium*; *P*. = *Paramacrobiotus*.

To provide a broad functional overview of tardigrade protein repertoire, we predicted protein domains using InterProScan [55]. Across all species, we annotated more than 4,800 distinct Pfam domains and compared their distribution among the three sampled lineages (Supplementary Table 7). Most Pfam domains were shared among orders, with only 93 (1.9%) detected exclusively in Echiniscoidea, 104 (2.1%) in Apochela, and 401 (8.3%) in Parachela. The larger number of Parachela-restricted domains may partly reflect the greater phylogenetic breadth represented within this order, with three families sampled. The most abundant Pfam domains were generally represented by hundreds of copies across all three lineages, indicating a broadly shared core domain repertoire, while their copy numbers varied substantially among species and lineages (Supp. Fig. X).

Tardigrade proteomes have previously been reported to contain high numbers of intrinsically disordered proteins (IDPs), i.e. proteins lacking a stable structure in solution, many of which were linked with extremotolerance, especially desiccation [12,56]. To assess the prevalence of the IDPs, we used flDPnn [57] to identify predicted IDPs across the complete proteomes of all 17 tardigrade and 5 ecdysozoan outgroup species. Proteins in which at least 30% of residues were predicted to be disordered were classified as IDPs, as in [58]. IDPs constituted between 14.2% of the proteome in *Paramacrobiotus metropolitanus* to 27.8% in *Ramazzottius varieornatus* (Fig. 5B). Variation was pronounced among species, especially among Parachela, but without an obvious lineage-level pattern. Notably, the examined insect and nematode species showed broadly similar fractions of IDPs, with values overlapping those observed across tardigrades in all disorder categories. Thus, we found no evidence of proteome-wide elevated levels of disordered proteins among tardigrades, despite their established adaptations allowing them to withstand extreme environmental conditions.

### Evolution of stress tolerance proteins is marked by gene duplication and horizontal gene transfer

To investigate the evolution of extremotolerance among tardigrades, we searched for protein families previously associated with resistance using BITACORA [59]. Catalase, an enzyme responsible for decomposition of toxic hydrogen peroxide, was detected in a variable number of copies among species (Fig. 6A). All *Milnesium* species possessed a single copy, whereas other tardigrades had three to six paralogous copies. As the catalases of *Hypisbius exemplaris* and *Ramazzottius varieornatus* have previously been proposed to originate through horizontal gene transfer (HGT; [11,14]), we reconstructed a phylogeny of catalases from diverse ecdysozoans, a broad range of bacterial lineages, and the closest non-redundant database matches to tardigrade catalases. The resulting phylogeny supported an HGT origin for the tardigrade catalases, but did not recover a monophyletic clade of tardigrade catalases (Fig. 6B; Supplementary Figure 6). Catalases from the three tardigrade lineages occupied distinct positions in the tree, consistent with independent acquisition events followed by lineage-specific duplication. The topology of the catalase tree was tested using constrained maximum-likelihood analysis against alternatives in which the three tardigrade catalase clades were forced to share either a single origin or each of the three possible pairwise combinations. All constrained topologies had substantially poorer likelihoods than the unconstrained maximum-likelihood tree (ΔlnL = 6,899–7,221) and were strongly rejected by approximately unbiased tests (AU, *P* < 10^-40^ for all constrained topologies), whereas the unconstrained topology was not rejected (AU, *P* = 1.000). In Echiniscidae, the closest non-tardigrade homologues were identified in Vulcanomicrobiota species, and a deep division into two subclades was present, suggesting an early duplication following acquisition in the common ancestor of the sampled echiniscids. *Milnesium* catalases formed a distinct lineage closely associated with Actinobacteria and amoebozoan sequences, although the direction and precise source of this transfer remain unresolved. Within Parachela, where the closest non-tardigrade sequences derived from Pseudomonadota bacteria, the horizontally-acquired catalase repertoire subsequently underwent multiple duplications, producing three major paralogous catalase lineages represented across the sampled species.

**Figure 6:**
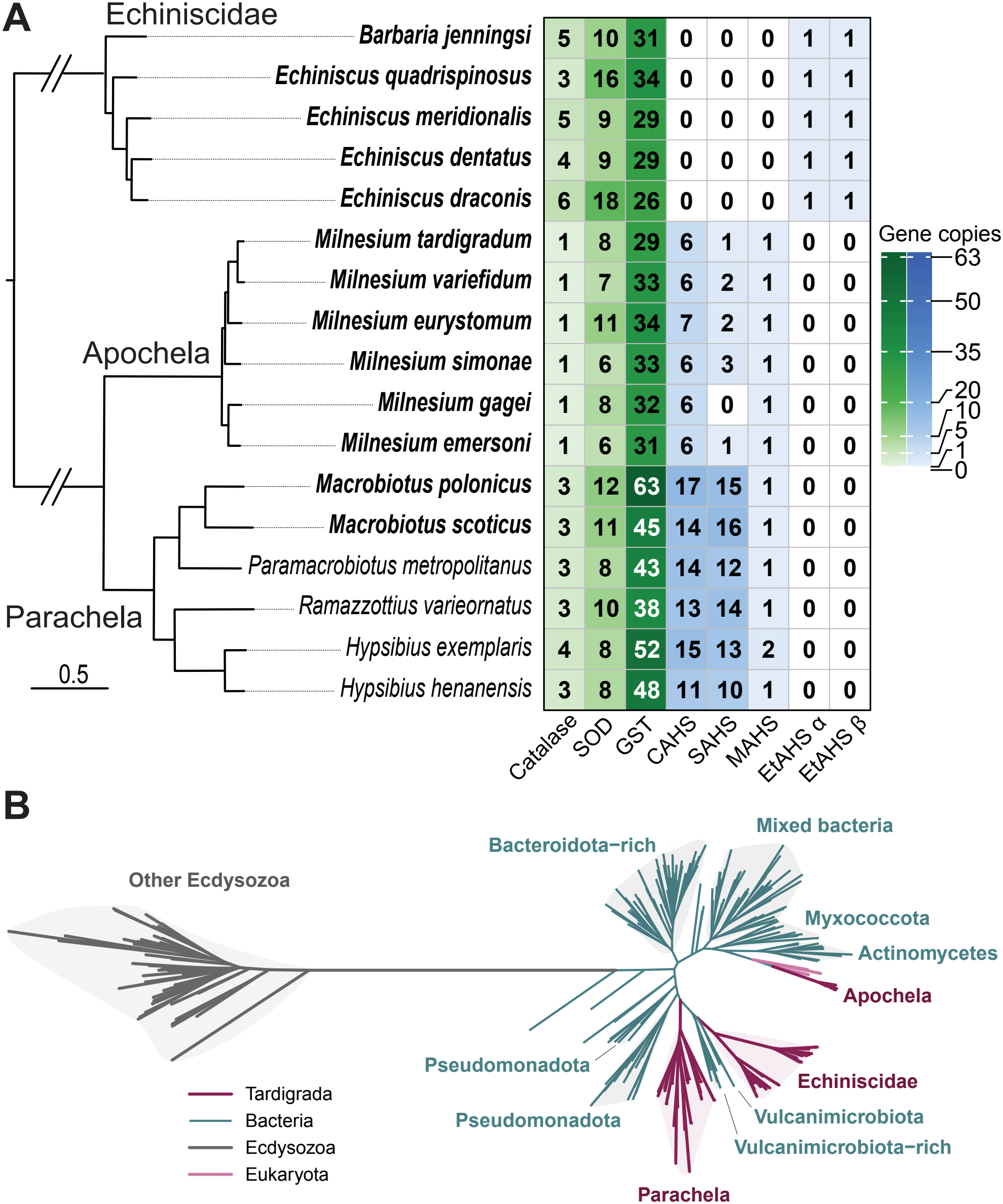
Evolution of cryptobiosis-associated gene families. A. Heatmap of the copy number variation within gene families entailed in anhydrobiosis in the sequenced tardigrade genomes. General metazoan enzymes entailed in detoxification are shown in green, whereas the tardigrade abundant heat soluble protein families are shown in blue. CAHS, SAHS and MAHS are absent in Echiniscidae but present in Eutardigrada, while EtAHS α and β in are found only in Echiniscidae. B. Unrooted phylogenetic tree of catalase sequences of tardigrades, bacteria and ecdysozoans, showing the likely independent HGT origin of tardigrade sequences from bacteria. Major bacterial clades are labeled based on the lowest congruent taxonomy level present within the clade.

Cu/Zn superoxide dismutase (SOD) is another component of oxidative stress resistance systems, catalysing the transformation of superoxide into oxygen and hydrogen peroxide. SOD has also been implicated in cryptobiosis. We detected 6–18 copies of SOD per species (Fig. 6A). Copy numbers were generally higher in Echiniscidae (9–18) and *Macrobiotus* (11–12), compared to *Milnesium* species (6–8, with the exception of *Milnesium eurystomum* with 11). Phylogenetic reconstruction indicated a complex history of repeated, independent gene duplication, including several lineage-specific radiations, rather than a basal expansion shared across Tardigrada (Supplementary Figure 7).

Glutathione S transferases (GST) are critical enzymes for detoxification, including oxidative stress byproducts. GSTs were the largest of the three investigated enzyme families, with 26–63 copies detected per species (Fig. 6A). The highest copy numbers were found in Parachela. Echiniscidae had 29–34 GST copies per species, with 98 of the 149 proteins (65.8%) belonging to a single large echiniscid-specific radiation. Eutardigrade GSTs were distributed among multiple clades, with both lineage-wide and species-specific duplication events contributing to each species’ repertoire (Supplementary Figure 8).

We investigated five tardigrade-specific anhydrobiosis-related IDP families previously implicated in extremotolerance. Within the CAHS family, we detected pronounced lineage-specific differences in copy number (Fig. 6A). CAHS proteins were not detected in Echiniscidae. In *Milnesium*, we identified six CAHS subfamilies, with each species having a representative of each (*Milnesium eurystomum* had two members of one subfamily). Parachela species had 11–18 copies each distributed among multiple CAHS lineages, as previously described [7], but relationships among these groups remained poorly resolved (Supplementary Figure 9).

The secreted IDP family, SAHS, includes members with non-disordered domain similar to fatty-acid binding proteins (FABP). No high-confidence SAHS candidates were detected in Echiniscidae. In *Milnesium*, we recovered 1 to 3 high-confidence SAHS candidates in five species, but no strong candidate was detected in *Milnesium gagei* (Fig. 6A). The *Milnesium* sequences did not form a single, well-supported monophyletic clade relative to SAHS and FABP loci from other taxa (Supplementary Figure 10). We identified additional FABP-domain proteins in *Milnesium*, encoding substantially longer proteins with repeated FABP-like domains and a markedly different architecture from canonical SAHS. In Parachela, we identified 10–16 SAHS copies per species distributed among several well-supported clades and accompanied by numerous lineage- and species-specific duplications.

In contrast to the extensive copy-number variation observed for CAHS and SAHS, MAHS had a highly conserved distribution, with no candidates identified in Echiniscidae and a single high-confidence copy detected in each newly sequenced eutardigrade species (Fig. 6A; Supplementary Figure 11). Conversely, in all five analysed echiniscid species we recovered one high-confidence copy each of EtAHS α and EtAHS β (Fig. 6A; Supplementary Figures 12–13) and none in any eutardigrade species. Thus, each major analysed tardigrade clade has a unique repertoire of genes implicated in extremophilic physiology, with both shared and lineage-restricted components contributing to their particular abilities.

### Tardigrade harbour diverse bacteria and parasitic microsporidia

The microbiomes of meiofauna include commensals that play roles in nutrition and metabolism as well as pathogens and parasites. Tardigrades have been earlier associated with clades of intracellular alphaproteobacteria (Rickettsiales) through 16s ribosomal small subunit (16S) PCR amplicon sequencing and ultrastructural analyses [60–62]. Rickettsiales are intracellular bacteria, and include numerous obligate endosymbionts of animals, including *Wolbachia* [63]. The separation of tardigrade sequence from that of the cobiome is essential if the biology of both host and microbiome is to be understood [64–66]. We screened our data for presence of bacterial and other cobionts (non-target organisms) to assure the integrity of the genome assemblies and to identify their microbial associates.

We identified 16S sequences from Rickettsiales bacteria in all sequenced individuals of *Echiniscus* (Fig. 7A). From six of seven Rickettsiales specimens, we assembled complete, circular genomes with spans of 1.15 to 1.38 Mb. Using the 16S loci from these genomes we placed them within the previously described diversity of tardigrade and other animal-symbiotic and environmentally-isolated sequences. The rickettsiales genomes from *Echiniscus quadrispinosus*, *Echiniscus dentatus* and *Echiniscus draconis* clustered with sequences isolated from other echiniscid tardigrades, in a lineage basal to *Neorickettsia* (Fig. 7B). The two Rickettsiales bacteria identified in *Echiniscus meridionalis* clustered with bacterial sequences previously isolated from *Echiniscus trisetosus* (Fig. 7B) [65]. Note that these bacteria are distinct from the taxa identified as the possible sources of catalase HGTs.

**Figure 7:**
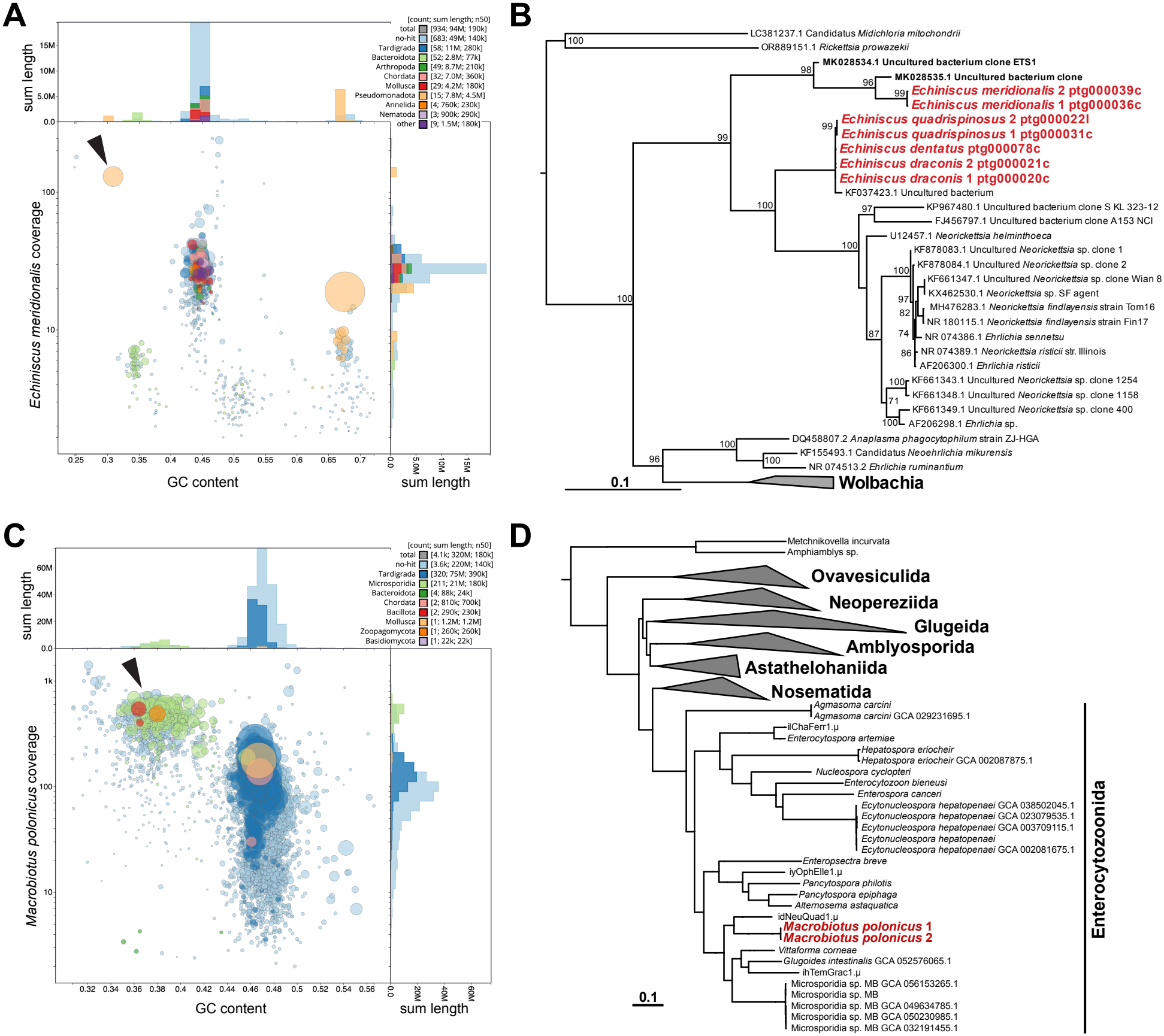
Cobionts of tardigrades. A. BlobToolKit plot of *Echiniscus meridionalis* primary genome assembly with complete circular bacterial genome (indicated by black arrowhead), classified within Rickettsiales: Ehrlichiaceae. B. Phylogenetic tree of Ehrlichiaceae family, based on 16S SSU marker showing the position of the newly sequenced tardigrade bacteria. The sequences previously obtained from tardigrades are shown in bold. C. BlobToolKit plot of *Macrobiotus polonicus* primary genome assembly with large number of short contigs (indicated by black arrowhead) belonging to a parasitic microsporidial species. D. Phylogenetic tree of Microsporidia based on 600 BUSCO genes (microsporidia_odb10), showing the position of newly recovered microsporidium infecting tardigrade (*Macrobiotus polonicus*) Major clades were collapsed for simplicity, the Enterocytozoonida clade shown in full.

We selected one of the *Echiniscus meridionalis*-associated Rickettsiales genomes as a representative for metabolic annotation. The genome showed substantial reduction of metabolic pathways, particularly those associated with respiration and biosynthesis. This reduced metabolic repertoire strongly supports an obligatory endocellular symbiosis [67]. These widely-distributed, tardigrade-associated Rickettsiales, sitting outside crown Neorickettsia, suggest that there are distinct endosymbiont lineages associated with Tardigrada. (Fig. 7B).

We were also able to assemble microsporidian genomes from both sequenced specimens of *Macrobiotus polonicus* (Fig. 7C). The two assemblies represent the same microsporidian species and the genomes are, to our knowledge, the first to be assembled from tardigrade hosts. The assembled genomes were nearly at chromosome level (21 and 17 contigs, respectively; a chromosome count of ∼10 is expected [68]). The assemblies had a BUSCO completeness of ∼71-72% (microsporidia_odb10), comparable to values obtained for other sequenced representatives of the same lineage. Phylogenetic reconstruction placed the species within Enterocytozoonida (Fig. 7D), clustering with a microsporidian recovered from the long-legged fly *Neurigona quadrifasciata* [68]. Strikingly, the microsporidian genome sizes were only 2.7 and 2.9 Mb, placing them among the smallest microsporidian and eukaryotic genomes known [69]. K-mer and heterozygosity analyses suggest that both isolates were tetraploid, as is common in Microsporidia [70].

## Discussion

### PiMmS enables genomic investigation of ‘unsequenceable’ tardigrades

Small-bodied organisms such as tardigrades do not contain enough DNA for standard genome sequencing approaches: a single tardigrade, with ca. 1,500 cells, contains less than 0.5 ng of DNA and most lowest-input methods require many nanograms of input material. While a small number of inbred dioecious or clonal parthenogenetic tardigrade strains have been established, some of them are notoriously difficult to maintain in the long term, and many species fail to reproduce under lab conditions at all [71]. The alternative, collecting multiple individuals of wild organisms, is often infeasible and is undesirable as assembling multiple haplotypes of heterozygous species lead to assembly artefacts [72]. Moreover, samples may also be acquired from remote locations, and these near-irreplaceable samples have historically not been accessible to genomic analysis. The PiMmS method, therefore, represents an important technical advance, as it enables accurate long-read genome and transcriptome sequencing from single specimens. The long-range PCR amplification protocol used in PiMmS also avoids the creation of chimeric reads, a common issue with phi29 replicase multiple displacement amplification (MDA) methods [73–75], and combining PiMmS PCR with MDA promises to further enhance the method. Thus, PiMmS is particularly useful for analysing rare and currently unculturable taxa.

We found consistent differences in assembly quality between Heterotardigrada and Eutardigrada (Fig. 1), with echiniscids consistently exhibiting lower contiguity. This suggests that intrinsic biological properties, such as repeat content and other sequence features, of heterotardigrade genomes interact differently with the PCR amplification, sequencing, or assembly [76,77]. We also observed differences in BUSCO completeness scores, but these likely reflect lineage-specific divergence or genuine absence of orthologues rather than assembly quality [36,37,78]. Despite these biases, the newly generated single-specimen assemblies have metrics comparable to or exceeding previous contig-level tardigrade references for cultured, clonal species such as *Hypsibius exemplaris* [11].

### Diversity in genome content and architecture in Tardigrada

Our new tardigrade assemblies reveal diverse patterns of genome organisation in the phylum. We identified differences in heterozygosity of the sampled specimens from both dioecious and parthenogenetic species, suggesting differences in standing population size or population structure. In the parthenogens, heterozygosity ranged from near 0%, suggesting reproduction through duplication of a haploid genome, to 2.4%, indicating an accumulation of variation independently in two non-recombining haplotypes as observed in *Hypsibius exemplaris* [45].

Although our assemblies are not chromosome-level, several contained multi-megabase contigs that likely approach chromosome-scale contiguity. We used these to investigate the pattern of change in gene order and linkage in the phylum. Gene order synteny decayed with phylogenetic distance in Parachela (Fig. 3) but we identified some conservation of the synteny, suggesting conservation of linkage groups. The gradual loss of gene order conservation is reminiscent of the pattern observed in other taxa, such as Nematoda [79], where gene order changes rapidly while linkage groups evolve more slowly. While the current assemblies are highly contiguous, having broad phylogenetic representation of tardigrade chromosome-level genomes is needed to reliably infer pattern and process in synteny evolution. We are developing low-input chromatin conformation capture (Hi-C) sequencing protocols that will allow us to scaffold the PiMmS genomes into chromosome-level assemblies.

Gene structure differed markedly between heterotardigrades and eutardigrades. Echiniscids had fewer but longer coding exons, a reduced number of introns generally, and an exceptionally high proportion of intronless genes, among the highest reported in animals [50,80]. By mapping the presence or absence of homologous introns across orthologous genes, we found that the majority of these introns were lost in the ancestor of Echiniscidae. In some taxa, genome miniaturisation is associated with a reduction in the number of repeats and other non-coding sequences and loss of genes. Still, echiniscid genomes are not the smallest among tardigrades (spans of 60 to 120 Mb), thus it will be interesting to explore the dynamics of the change in gene structure by sequencing more basal marine Heterotardigrada.

We clustered the proteomes of the 17 species by sequence similarity to explore shared and divergent patterns of gene family evolution. Despite a two-fold variation in predicted gene number, the number of orthogroups present in each species varied only up to 25%, showing that variation in gene family copy number is a major driver of proteome size change. Both Echiniscoidea and Parachela had twice the proportion of order-specific orthogroups compared to Apochela. This difference cannot be explained by insufficient taxonomic sampling within Apochela, as the *Milnesium* species we analysed span more than a 100 million years of evolution [28]. The high proportion of orthogroups found exclusively in Echiniscidae had previously been suggested from analyses of *Echiniscoides sigismundi* [16,81]. Thus, additional data from marine heterotardigrades will be valuable for determining whether this is a common feature of Heterotardigrada. Recent analysis of *Cucumibius annulatus*, a eutardigrade distantly related to the species analysed here, also identified substantial species-specific orthogroup content and gene-family expansions [82]. Thus, considerable unsampled diversity also likely remains to be described within Eutardigrada.

### Evolution of extremotolerance-associated genes

Several protein families have been implicated in the molecular mechanisms of tardigrade extremotolerance, including families with macromolecule protection, oxidative-stress response and DNA repair functions [10,12]. These extremotolerance-associated proteins have diverse evolutionary origins, ranging from broadly conserved metazoan families to tardigrade-specific proteins and horizontally acquired genes [7,11,83]. Our phylogenetically broad sampling across the three terrestrial tardigrade orders allowed us to reassess the evolutionary trajectories of these gene families.

Among the oxidative stress-associated genes, catalases were shown to have originated via horizontal gene transfer (HGT) from bacteria in two model tardigrade species, *Hypsibius exemplaris* and *Ramazzottius varieornatus* [11]. We found catalases with evidence of origin through HGT in all species, but the catalases in each order originated through independent HGT from different donors (Fig. 6). This suggests a strong adaptive advantage of bacterial-type enzymes under anhydrobiosis in terrestrial tardigrades. In Echiniscoidea and Parachela subsequent gene duplications resulted in 3 to 6 copies per species, whereas Apochela retained a single copy state. Few other metazoans have multiple catalase loci [84]. The origin of the *Milnesium* catalases is particularly intriguing, as their closest relatives were amoebozoan sequences that themselves appear to represent horizontally acquired bacterial-type catalases. This leaves the immediate donor unresolved and questions simple direct bacteria-to-tardigrade HGT. An amoeba-mediated transfer represents a possible scenario as *Milnesium* is exclusively carnivorous and has been reported to feed on diverse prey including amoebae [85,86].

The evolution of tardigrade-specific temperature- and desiccation-resistance related IDP families have been explored in detail in a few species [7,10,83]. Our broad genomic sampling enhances understanding of evolution of these IDP proteins. MAHS, CAHS and SAHS families were only found in eutardigrades. Specifically, MAHS was present in one copy in most eutardigrade species. The CAHS family was present as six paralogous groups in all *Milnesium* species, but two to three times that number with complex relationships were found in parachelans (Fig. 6). SAHS also had a smaller repertoire in *Milnesium* (0–3 candidates) than in Parachela, where 10–16 copies were recovered. The frequent lineage- and species-specific duplications observed suggest that additional paralogs and diversity are likely to be found with further increased taxonomic sampling.

In our analysis we detected a single high-confidence copy of each of EtAHS α and β in each Echiniscoidea species (Fig. 6) while previous work had suggested up to 4 copies per species [7,15]. We wonder whether assembly artefacts due to read chimeras might have inflated gene counts in the MDA-generated assemblies screened previously [74] and suggest that resequencing using the PiMmS PCR approaches will distinguish biology from artefacts.

The strikingly different distributions of currently recognised extremotolerance-associated IDP families between Eutardigrada and Heterotardigrada corroborate the hypothesis that the molecular machinery underlying anhydrobiosis evolved independently in the two classes [7]. Whether these repertoires arose through independent origins of desiccation resistance or through recruitment of ancestral stress-response genes (e.g. those involved in osmobiosis) remains unresolved. Genomic sampling of marine tardigrade lineages will be critical for identifying putative ancestral stress-response components that may have subsequently been recruited during the evolution of terrestrial anhydrobiosis.

### Symbiotic associations of tardigrades: perspective from sequencing data

Single-specimen PiMmS sequencing can recover data not only from the target organism, but also the organisms associated with it. Because the tardigrade genome is much larger, only cobionts present in significant numbers will be sequenced to sufficient depth to permit assembly. Previous analyses of the microbial communities associated with water bears have used marker gene metabarcoding approaches to identify tardigrade cobionts. Metabarcoding necessarily samples microbes present not only within the specimens processed but also those from the environment that happen to adhere to the specimens, are part of the organisms’ food, or contaminate the sample [64,65]. These metabarcoding approaches reveal a diversity of bacterial species associated with tardigrades, but in contrast to genomic analyses they cannot reveal the biochemical or physiological roles of the microbes. Moreover, analyses of tardigrade microbiomes have highlighted the difficulty of distinguishing host-associated bacteria from environmental and technical contaminants [66]. Our data allowed us to assemble first complete, circular genomes for several Rickettsiales bacteria associated with tardigrades. These genomes were relatively small (1.1 to 1.4 Mb) and pathway analysis supports their identification as likely intracellular symbionts [67]. Phylogenetic analysis showed that they represent two clades of Rickettsiales previously described from 16S barcode data in related tardigrades [65]. Currently, these two 16S clades include only the new genomes, the tardigrade-derived metabarcoding sequences and a number of soil-derived metabarcoding sequences (that could also have been derived from tardigrades in the sediment samples). Whether these clades are restricted to tardigrades, and the biological nature of their associations (i.e. whether they are pathogenic or supportive endosymbionts) remains to be discovered.

We also recovered two Enterocytozoonida microsporidian genomes from two individuals of *Macrobiotus polonicus*. Microsporidia have previously been reported in tardigrades [87]. The compact genomes (2.7 and 2.9 Mb) are at the lower end of the size range known for Microsporidia [69]. Genome reduction is a characteristic feature of microsporidian evolution and is particularly pronounced in Enterocytozoonida, where extensive loss of metabolic pathways, including glycolysis, can result in strong dependence on host-derived metabolites [68,88]. Thus, PiMmS is also effective in the discovery and description of eukaryotic microbes associated with meiofaunal taxa.

### Outlook: single specimen data for phylogenomics, population genomics and functional genomics of meiofauna

We have shown that high-quality tardigrade reference genomes can be generated from single individuals. This breakthrough enables not only wide phylogenetic sampling of these fascinating meiofauna, but also opens up the possibilities of carrying out high-resolution, specimen-based population genomics and, using the transcriptomic component of PiMmS, functional genomics studies. Even with a dozen single-specimen genomes, we have been able to reveal substantial differences in genome organisation, gene architecture, and gene-family evolution across Tardigrada, and thus hint at how much of tardigrade genomic diversity remains unexplored. An especially important gap is the lack of reference genomes for marine heterotardigrades (former order Arthrotardigrada), which have an evolutionary and ecological history distinct from the limno-terrestrial taxa studied here. Their sequencing would answer questions regarding the deep evolution of tardigrade genome architecture and stress-associated traits. In order to obtain a better insight into tardigrade genome evolution, we are now adapting chromatin conformation capture (Hi-C) methods, which would enable the scaffolding of contig-level assemblies into chromosome-level assemblies [89,90], to accommodate the very small amounts of material available from a pool of a few wild-collected tardigrades. These advances will make it possible to reconstruct how the genomes, chromosomes, reproductive modes, and stress-tolerance mechanisms of tardigrades (and other meiofaunal phyla) have evolved and are evolving.

## Methods

### Sampling and specimens

All sequenced species, except a single species sourced from a lab strain (*Macrobiotus polonicus*), were collected in the wild (see Supplementary Table 1 for collection data). Specimens from field samples were identified under the light microscopy and individually frozen in -70 °C prior to DNA extraction. Species sampled included dioecious as well as parthenogenetic taxa. The mode of reproduction was determined based on the sex of at least 50 random individuals per species. When males were not detected, the species was classed as parthenogenetic, either obligatory or facultative, as the latter type, with males appearing only occasionally, could not be excluded based on such data. Species identifications were made using morphological characters and verified with DNA barcoding. Details of collected specimens are given in Supplementary Table 1. Paragenophore vouchers, i.e. specimens representing the same species form the same sample or population [91], are stored at the Institute of Zoology and Biomedical Research, Jagiellonian University, Poland.

We used the following previously-sequenced tardigrade genomes in our analyses: *Hypsibius exemplaris* GCA_002082055.1 [11], *Hypsibius henanensis* GWHDUDB00000000 [42], *Ramazzottius varieornatus* GCA_001949185.1 [14] and *Paramacrobiotus metropolitanus* GCA_019649055.1 [92].

### Single specimen sequencing

We utilised the PiMmS protocol [32,33] to generate both genomic and transcriptomic libraries. Prior to nucleic acid extractions each specimen was manually disrupted with a fine needle to ensure high efficiency of the extraction. The extraction followed PiMmS, with an 1h digestion at 55 °C in TNES with addition of DTT. Afterwards each DNA extract was salted out, using standard ethanol and NaCl precipitation; purified and sheared to ∼8-10 kbp fragments with Megaruptor. The libraries were then amplified using 17-21 cycles of long-range PCR, with the optimal cycle number being assessed using qPCR. The PCR-amplified libraries were prepared for PacBio HiFi sequencing using the SMRTbell Express Template Prep 2.0 kit as per the manufacturer’s instructions. Finally, the samples were size-selected with the BluePippin gel electrophoresis system (0.75% DF Marker S1 6–10 kb High pass cassettes) with an 8 kb size cut-off. The final libraries were quantified with Qubit dsDNA HS assay to determine the concentrations and the fragment length was analysed with Femto pulse. Sequencing was carried out by Scientific Operations (currently Genomic Platforms) at the Wellcome Sanger Institute. 2-4 libraries were sequenced per PacBio Sequel IIe flow cell. Multiplexing was achieved with 8 pairs of indexing TreSeq primers added during PCR amplification. Some of the pools were sequenced twice to provide a sufficient amount of data for genome assembly.

In addition, for each specimen mRNA was isolated and reverse transcribed into complementary DNA library (cDNA), according to the PiMmS protocol. The cDNA samples required 21–25 PCR cycles of amplification. The libraries were assessed with Qubit dsDNA HS assay and TapeStation D5000 system, to determine the DNA concentrations and mean fragment lengths, respectively. Full-length cDNA were subject to SMRTbell Express Template Prep 2.0 library preparation and were sequenced on ¼ of the PacBio Sequel IIe flow cells by the Scientific Operations core at the Wellcome Sanger Institute.

For each species we processed 2-6 specimens and aimed to sequence two genomic and single cDNA libraries of the highest quality. The libraries of each type for a given species were chosen based on the profile, total yield and the number of PCR cycles required for amplification. As a result, 32 genomic and 12 transcriptomic libraries were sequenced, representing 13 and 10 species, respectively. The lower number of sequenced transcriptomes is a result of many libraries being too degraded for sequencing.

### Genome assembly and long read transcriptome processing

We used lima v2.6.0 (available at https://lima.how/) to remove TruSeq adapters and pbmarkdup v1.0.2 (available at https://github.com/PacificBiosciences/pbmarkdup) to remove PCR duplicates. Any residual adapter sequence was removed with HiFiAdapterFilt. To count *k*-mers (specifically 31-mers) Jellyfish 2.3.0 [93] was used for each set, and GenomeScope 2.0 [94] was used to estimate genome size and heterozygosity. To generate primary assemblies for each specimen, we used hifiasm v0.16 [34]. We then identified and removed contamination using BlobToolKit 2.6.5 [95]. Any contig that could not be confidently assigned to a contaminant was retained in the assembly. We removed residual haplotypic duplication from each assembly using purge_dups 1.2.5 [96]. We used seqkit v2.1.0 [97] and BUSCO 5.7.1 [35] with the eukaryota_odb10 lineage to calculate assembly metrics and assess biological completeness. Base-level accuracy and *k*-mer completeness were assessed using Merqury 1.3 [98].

To quantify genome-wide single nucleotide polymorphism (SNP) variation, raw HiFi reads were aligned to the corresponding genome assemblies using minimap2 v2.28 [99] and the resulting alignments were sorted using SAMtools v1.20 [100]. Variants were subsequently called using bcftools v1.20 [101]. SNP density was calculated as the number of retained SNPs per 100 bp.

For the cDNA datasets, the PacBio HiFi reads were demultiplexed by barcode and processed using the Iso-Seq pipeline (available at https://github.com/PacificBiosciences/IsoSeq). Full-length non-concatemer (FLNC) reads were generated using isoseq3 refine with the corresponding adapter sequences, requiring the presence of a poly(A) tail (--require-polya) and a minimum read quality of 0.9 (--min-rq 0.9). FLNC reads were subsequently clustered using isoseq3 cluster to generate consensus transcript sequences, and high-quality consensus transcripts were retained for downstream analyses. Transcriptome completeness was assessed using BUSCO v5.7.1 with the eukaryota_odb10 lineage dataset.

### Chromosomal synteny and collinearity

We used arthropoda_odb10 BUSCO dataset as a set of conserved genomic markers, given all tardigrade species are equally distant from the arthropod reference lineage and this dataset provides a larger number of markers than more universal datasets such as eukaryota_odb10. The completeness of tardigrade genomes estimated using arthropoda_odb10 ranged from 62.1% to 76.0%. We selected *Hypsibius henanensis* [42] as the focal reference species, because of its high-quality chromosome-level assembly. Using a custom Python script OPD.py (available in the Zenodo repository), we generated Oxford plots based on the genomic positions of complete or duplicated BUSCOs shared between each pair of compared genomes. Only contigs or scaffolds ≥1 Mb were included. BUSCO markers were coloured according to their chromosome assignment in *Hypsibius henanensis*.

### Repeat content and protein-coding gene prediction

Prior to gene prediction, we soft-masked the repeat content of the assemblies using RepeatModeler v2.0.5 [102] and RepeatMasker v4.1.7 [103], with the masked fraction constituting from 14.0% to 45.9% (mean 29.4%). In parallel we annotated the repetitive content of the genomes with Earl Grey v3.0 [43] with unclassified repeats comprising the largest repeat category in most genomes.

The protein-coding gene prediction was performed with the BRAKER [38,39] pipelines, depending on the available transcriptomic data. For species with transcriptomic data, separate BRAKER1 and BRAKER2 predictions were generated. BRAKER1 used transcriptome alignment evidence, whereas BRAKER2 used protein evidence from a custom database comprising proteins from 10 phylogenetically diverse ecdysozoan species and 4 publicly available tardigrade annotations (Supplementary Table 5). The BRAKER1 and BRAKER2 predictions were subsequently combined using TSEBRA [40]. TSEBRA parameters were adjusted so that intron support was not required for a prediction to be retained, because requiring such support markedly reduced BUSCO completeness. The resulting annotation was further refined through two iterative PASA v2.5.3 annotation-update rounds [41] to improve transcript structures and gene models.

In parallel we used StringTie v.2.2.1 [104] and TransDecoder v.5.7.1 (available at https://github.com/TransDecoder/TransDecoder/releases/tag/TransDecoder-v5.7.1) to identify candidate protein-coding sequences within these transcript models. The transcript-derived StringTie/TransDecoder annotations were then combined with the BRAKER+PASA annotation using AGAT v1.4.1 (available at https://github.com/NBISweden/AGAT) treating the BRAKER+PASA gene set as the primary annotation and adding non-redundant transcript-supported models from the StringTie/TransDecoder annotation. Final annotations were assessed using AGAT annotation statistics and BUSCO with the eukaryota_odb10 lineage.

Proteins predicted for species with transcriptome dataset were subsequently added to the protein evidence database. This expanded database was then used for BRAKER2 prediction of species without transcriptomic data, which were used as the final annotations for those species.

### Intronless loci validation and analysis

To confirm the high fraction of intronless genes, we aligned HQ Iso-Seq consensus transcripts to corresponding genome assemblies, using a splice aware tool, pbmm2 (https://github.com/PacificBiosciences/pbmm2) with the Iso-Seq preset. Mapped transcripts were collapsed into expressed isoforms and loci using Iso-Seq collapse, retaining isoforms supported by ≥3 FLNC reads and with ≥500 bp total exon length. A locus was classified conservatively as intronless only when all retained isoforms at that locus were single-exon.

To assess whether unusual splice-site usage could result in systematic failure to recognise introns, splice junctions were additionally characterised from both genome annotations and Iso-Seq alignments. Iso-Seq junctions were retained from primary alignments with mapping quality ≥20, required at least 10 bp of aligned sequence flanking each splice junction, and were considered high-confidence when supported by ≥3 HQ Iso-Seq alignments. Junctions were classified according to their donor–acceptor dinucleotides as GT–AG, GC–AG, AT–AC or other. To specifically test for hidden introns within loci classified as intronless, we restricted the analysis to genes for which all annotated CDS-bearing isoforms consisted of a single CDS and searched for reproducible splice junctions lying strictly within the annotated coding sequence.

For the analysis of intron evolution, we selected strict single copy orthologous loci from five Echiniscidae species (N = 2,529) and independently across all 17 analysed tardigrades (N = 417). Each orthologous loci was aligned with MAFFT v7.525 [105]. CDS coordinates from the corresponding GFF annotations were used to project intron positions and phases onto the protein sequence alignments. Homologous intron sites were defined by an identical MAFFT alignment column and intron phase. Only exact homologous intron positions were retained (i.e. placed exactly in the same position), which accounted for approximately 93% of mapped intron positions. This resulted in 5,060 homologous intron sites for the five-species echiniscid dataset and 4,180 sites for the 17-species dataset.

Conservation of intronless genes among the five echiniscids was assessed using hierarchical orthogroups (HOGs) inferred with OrthoFinder [54]. HOGs for which the gene-structure state could not be mapped unambiguously, i.e. with a mix of proteins encoded by intron-rich and intro-less genes in a given species, were excluded. For each species, a HOG was classified as intronless when all its members’ genes were intronless. The resulting species-specific sets were intersected to quantify HOGs shared among one to five species (totalling 5,948 HOGs). Intersections were visualised as a five-set Venn diagram using the R package ggVennDiagram [106].

Ancestral intron states and branch-specific gains and losses were reconstructed using custom script implementing Dollo parsimony (available in the Zenodo repository). Each homologous intron site was permitted a single evolutionary origin followed by any number of independent losses [107]. For the last common ancestor, when the state could not be directly inferred from the data (equal probability of loss or gain), reconstruction was resolved conservatively in favour of intron presence, following the assumption of intron-rich metazoan ancestor. This root-rich assumption was applied only to root-sensitive sites and did not assume that all introns were present in the last common ancestor. The same method was applied independently to the five-species echiniscid and 17-species tardigrade datasets.

To assess whether the high abundance of intronless genes could be explained by recent retrotransposition, single-exon proteins were searched against the complete predicted proteome using DIAMOND v2.1.9 in protein–protein search mode [108]. Self-matches and alternative isoforms of the same gene were excluded, and hits to intron-containing genes were identified from the gene models. We performed a less and more stringent screens to identify potential retrocopy genes: permissive retained homologues with ≥40% amino-acid identity, ≥60% query coverage and E ≤ 1×10-10; stringent screen retained homologues with ≥70% amino-acid identity and ≥80% coverage of both the query and subject proteins.

### Protein-coding gene analysis and gene mining

To assess the functional composition of the predicted proteomes, protein domains, including Pfam annotations, were identified using InterProScan v5.61 [55]. OthoFinder [54] was run with default parameters, using protein sets of 17 species containing only the longest isoform of each gene as input. For the UpSet analysis, species were grouped into the three major tardigrade lineages represented in the dataset: Echiniscidae, Apochela and Parachela. Orthogroup intersections among lineages were visualised as an UpSet plot in R using the ggplot2 package [109].

Intrinsically disordered protein fractions were predicted using flDPnn [57] across the proteomes of the 17 tardigrade species and five additional ecdysozoan species, retaining only the longest isoform per gene. For each protein, we calculated the proportion of residues predicted to be disordered and classified proteins with ≥30% predicted disordered residues as intrinsically disordered proteins (IDPs) [58].

Gene-family mining we performed using BITACORA [59], in full mode i.e. using the genome assemblies, gene annotations and family-specific HMM profiles. For each gene family in question we provided a custom set of reference protein sequences, spanning closely related panarthropods and including more distantly related taxa such as nematodes or mammals, where appropriate. For tardigrade-specific gene families (CAHS, MAHS, SAHS, EtAHS α and β), we used the reference sequences identified by [7]. Candidate genes were manually curated to exclude partial or truncated hits and likely false positives based on sequence-alignment and HMM scores. In parallel, candidate proteins (with the exception of CAHS, MAHS, SAHS, EtAHS proteins) were analysed with InterProScan to verify the presence of expected protein domains. Candidates lacking the relevant domains were excluded from further analyses. Finally, phylogenetic trees were generated for each protein family. Protein sequences were aligned using MAFFT v7.525 [105] and maximum-likelihood phylogenies were inferred using IQ-TREE v2.4.0 [110]. The resulting trees were visually inspected.

The catalase phylogeny was further evaluated using constrained maximum-likelihood analyses to test alternative topologies in which the three tardigrade catalase clades were forced either to form a single monophyletic group or to support each of the three possible pairwise groupings. Analyses were performed in IQ-TREE v2.4.0 using the same protein alignment and substitution model as for the unconstrained analysis. The likelihoods of the constrained and unconstrained topologies were compared using topology tests implemented in IQ-TREE, including the approximately unbiased (AU) test.

### Tardigrade phylogeny

The phylogeny was inferred from 417 sets of orthologues that were single-copy in all 17 analysed species, identified using OrthoFinder. Protein sequences for each orthologue were individually aligned with MAFFT v7.525 [105] and poorly aligned regions were removed using trimAl v1.4.1 [111] with the -automated1 option. The resulting trimmed alignments were concatenated into a supermatrix comprising 371,499 amino-acid positions. The supermatrix was treated as unpartitioned and analysed using the posterior mean site frequency (PMSF) approach in IQ-TREE v2.4.0 [110]. First, a guide tree was inferred under the LG+F+G4 model. Site-specific amino-acid frequency profiles were then estimated using the LG+C20+F+G4 mixture model while fixing the guide-tree topology and these estimated profiles were subsequently used for the final PMSF tree inference. Branch support was assessed using 1,000 SH-aLRT replicates and 1,000 ultrafast bootstrap replicates. No outgroup was included in order to maximise the number of sampled single-copy orthologues within Tardigrada. The resulting tree was rooted following the well established Heterotardigrada-Eutardigrada split and converted to an ultrametric schematic representation for visualisation; these transformations did not alter the inferred topology.

### Cobiont analyses

The primary genome assemblies were screened for contaminants with MarkerScan [112] and BTK, which identified the presence of Rickettsiales bacteria and Microsporidia in some assemblies. The Rickettsiales assemblies and SSU sequences were recovered using the MarkerScan. We selected several Rickettsiales representative SSU sequences from NCBI Nucleotide (accessions shown in Fig. 7), aligned all the sequences using MAFFT (--local-pair, –maxiterate 1000, v.7.525), trimmed the resultant alignment using trimAl (-automated1, v.1.4.1), and estimated a phylogeny from the final trimmed alignment using IQ-TREE (-m MFP, -B 1000, version 3.1.4 [113]). The final tree figure was generated using iTOL, and manually annotated using InkScape. We also annotated the *Echiniscus meridionalis* (ttEchMeri2) Rickettsiales genome using Bakta [114], and inferred metabolic pathway completeness using KofamKOALA [115] and KEGG Mapper [115].

For the microsporidian cobionts, we extracted putative microsporidian contigs using BTK by filtering for GC content, read depth, and protein content following the workflow used by [68]. We mapped the raw reads back to isolated contigs using minimap2 (version 2.28), and extracted mapping reads using samtools v.1.19.2. We then re-assembled the mapping reads separately using hifiasm v.0.25.0, with parameter-l0 to disable purging, and then ran BlobToolKit a second time on the re-assembled reads, filtering out any non-microspordian sequences that were missed in the first round of filtering. Finally, a haploid representative for each resultant genome assembly was generated using GERBIL (GitHub: https://github.com/Amjad-Khalaf/gerbil). We then downloaded all publicly available microsporidian genomes, ran BUSCO (microsporidia_odb10, v,5.4.3), and aligned each BUSCO locus separately using MAFFT (--local-pair, –maxiterate 1000, v.7.525). We generated a concatenated supermatrix of all the resultant BUSCO alignments using catfasta2phyml, and trimmed the resultant supermatrix using trimal (-automated1, v.1.4.1). Finally, we estimated a phylogeny for the trimmed supermatrix using IQ-TREE (-m MFP, -B 1000, v.3.1.4). The final tree figure was generated using iTOL, and manually annotated using InkScape.

## Data availability

The newly assembled genomes of tardigrades, bacteria and microsporidia; proteome and repeat annotations, ortholog clustering, analysed protein sequences together with all phylogenetic trees were deposited in a public Zenodo repository (https://doi.org/10.5281/zenodo.25017010).

## Acknowledgements

We would like to thank Katarzyna Vončina and Piotr Gąsiorek for their help in securing the specimens for sequencing. We are grateful to the Scientific Operations Team for handling the sequencing of our samples. WM is especially grateful to Erna King and Manuela Kieninger for their assistance in the lab with the PiMmS protocol. Christopher Laumer is acknowledged for help in troubleshooting the PiMmS protocol. Samples were collected under permits No: CN35-285316 issued by CapeNature, OP 3570/2018 and within a project “Reconstruction of the phylogeny of the order Apochela (Tardigrada: Eutardigrada)” carried within iSimangaliso Wetland Park, a UNESCO World Heritage Site; both issued by Ezemvelo KZN Wildlife, all to WM.

This research was funded by the Wellcome Trust award 220540/Z/20/A (Sanger Institute core award) and by the Polish National Science Centre (via the Maestro programme, grant no. 2023/50/A/NZ8/00636). For the purpose of Open Access, the author has applied a CC BY public copyright licence to any Author Accepted Manuscript version arising from this submission.

## Use of AI

ChatGPT (OpenAI, GPT-5.6) was used to assist with code development. All generated code and resulting outputs were reviewed and checked for errors. ChatGPT was also used to assist with grammar and language editing of the original manuscript draft; all suggested changes were reviewed and manually accepted or rejected by the authors.

## Supplementary materials

Supplementary Table 1. Collection data of specimens sequenced in this study.

Supplementary Table 2. Extended details and QC of generated sequencing data and statistics of assembled genomes.

Supplementary Table 3. Extended details and QC of generated transcriptomic data.

Supplementary Table 4. Summary of repeat content of newly sequenced tardigrade species.

Supplementary Table 5. Summary of gene prediction metrics.

Supplementary Table 6. Statistics of cDNA read data mapping to genome assemblies and independent inference of intronless genes.

Supplementary Table 7. List of Pfam domains detected in tardigrade protomes per lineage.

Supplementary Table 8. List of accession numbers of the analysed proteins entailed in tardigrade extremotolerance.

**Supplementary Figure 1**. **Synteny between tardigrade genomes (distinct set).** Oxford dot plots of BUSCO loci mapped between eight tardigrade species: *Hypsibius henanensis, Paramacrobiotus metropolitanus, Milnesium simonae, Echiniscus dentatus, Macrobiotus scoticus, Milnesium eurystomum, Echiniscus quadrispinosus* and *Echiniscus meridionalis*. In all plots the colours refer to the position of BUSCO loci on the *Hypsibius henanensis* chromosomes; only contigs ≥0.5 Mb were plotted. X and Y axes scales are in megabases. The schematic phylogeny shows the relationships between the species compared.

**Supplementary Figure 2. Gene structure among 417 single copy orthologs.** Pattern of number of exons per gene, the median length of exons and the median length of introns among the set of 417 conserved single copy orthologues shared across all seventeen examined species.

**Supplementary Figure 3. Venn Diagram of HOGs overlap between five investigated Echiniscidae species.** The Venn diagram shows the overlap between intronless genes among five investigated Echiniscidae, indicating number of intronless genes and fraction of shared genes per species. Note that although the 5-species core set is the same, the shared fraction is different between species due to the variable total number of intronless genes in a given species.

**Supplementary Figure 4. Dollo reconstruction of intron gain/loss between five investigated Echiniscidae species.** Schematic phylogeny of Echiniscidae, showing Dollo parsimony reconstruction of intron evolution among orthologous proteins present in a single copy among all species (under the assumption of an intron-rich ancestor). The numbers above branches indicate gains (G) and losses (L) of introns. Only introns where homology was confidently called (i.e. not allowing for any base pair difference in the position within the inferred coding transcript alignment) were analysed.

**Supplementary Figure 5. Distribution of top 50 most abundant Pfam domains among the sampled tardigrade species.** Distribuiton and copy-number variation of the top 50 most abundant Pfam protein domains among investigated tardigrade species, with grouping by lineage. The domains are listed from most to least abundant (sum of all accurances across species) and the z-scores were calculated with the regards to the mean among all species. The classification of Pfam doiminas was done with InterProScan.

**Supplementary Figure 6. Unrooted phylogenetic tree of cataleses.** Maximum-likelihood phylogenetic tree of catalase protein sequences from bacteria, tardigrades, other ecdysozoans and selected eukaryotes, inferred using IQ-TREE. Node values indicate ultrafast bootstrap support (%). The scale bar represents amino acid substitutions per site.

**Supplementary Figure 7. Phylogenetic tree of Cu/Zn superoxide dismutase (SOD). M**aximum-likelihood phylogenetic tree of Cu/Zn superoxide dismutase protein sequences from tardigrades and selected animals, inferred using IQ-TREE. Node values indicate ultrafast bootstrap support (%). The scale bar represents amino acid substitutions per site.

**Supplementary Figure 8. Phylogenetic tree of Glutathione S transferases (GST).** Maximum-likelihood phylogenetic tree of Glutathione S transferases protein sequences from tardigrades and selected animals, inferred using IQ-TREE. Node values indicate ultrafast bootstrap support (%). The scale bar represents amino acid substitutions per site.

**Supplementary Figure 9. Phylogenetic tree of CAHS.** Maximum-likelihood phylogenetic tree of cytosolic abundant heat-soluble, CAHS protein sequences from tardigrades inferred using IQ-TREE. Node values indicate ultrafast bootstrap support (%). The scale bar represents amino acid substitutions per site.

**Supplementary Figure 10. Phylogenetic tree of SAHS.** Maximum-likelihood phylogenetic tree of secretory abundant heat-soluble, SAHS protein sequences from tardigrades inferred using IQ-TREE. Node values indicate ultrafast bootstrap support (%). The scale bar represents amino acid substitutions per site.

**Supplementary Figure 11. Phylogenetic tree of MAHS.** Maximum-likelihood phylogenetic tree of secretory abundant heat-soluble, SAHS protein sequences from tardigrades inferred using IQ-TREE. Node values indicate ultrafast bootstrap support (%). The scale bar represents amino acid substitutions per site.

**Supplementary Figure 12. Phylogenetic tree of EtAHS alpha.** Maximum-likelihood phylogenetic tree of *Echiniscus testudo* abundant heat-soluble alpha, EtAHS alpha protein sequences from tardigrades inferred using IQ-TREE. Node values indicate ultrafast bootstrap support (%). The scale bar represents amino acid substitutions per site.

**Supplementary Figure 13. Phylogenetic tree of EtAHS beta.** Maximum-likelihood phylogenetic tree of *Echiniscus testudo* abundant heat-soluble beta, EtAHS alpha protein sequences from tardigrades inferred using IQ-TREE. Node values indicate ultrafast bootstrap support (%). The scale bar represents amino acid substitutions per site.

