## Supplementary figures and images for "Single-specimen long-read genomics uncovers diverse patterns of genome evolution across tardigrades"

### Supplementary Figure 1

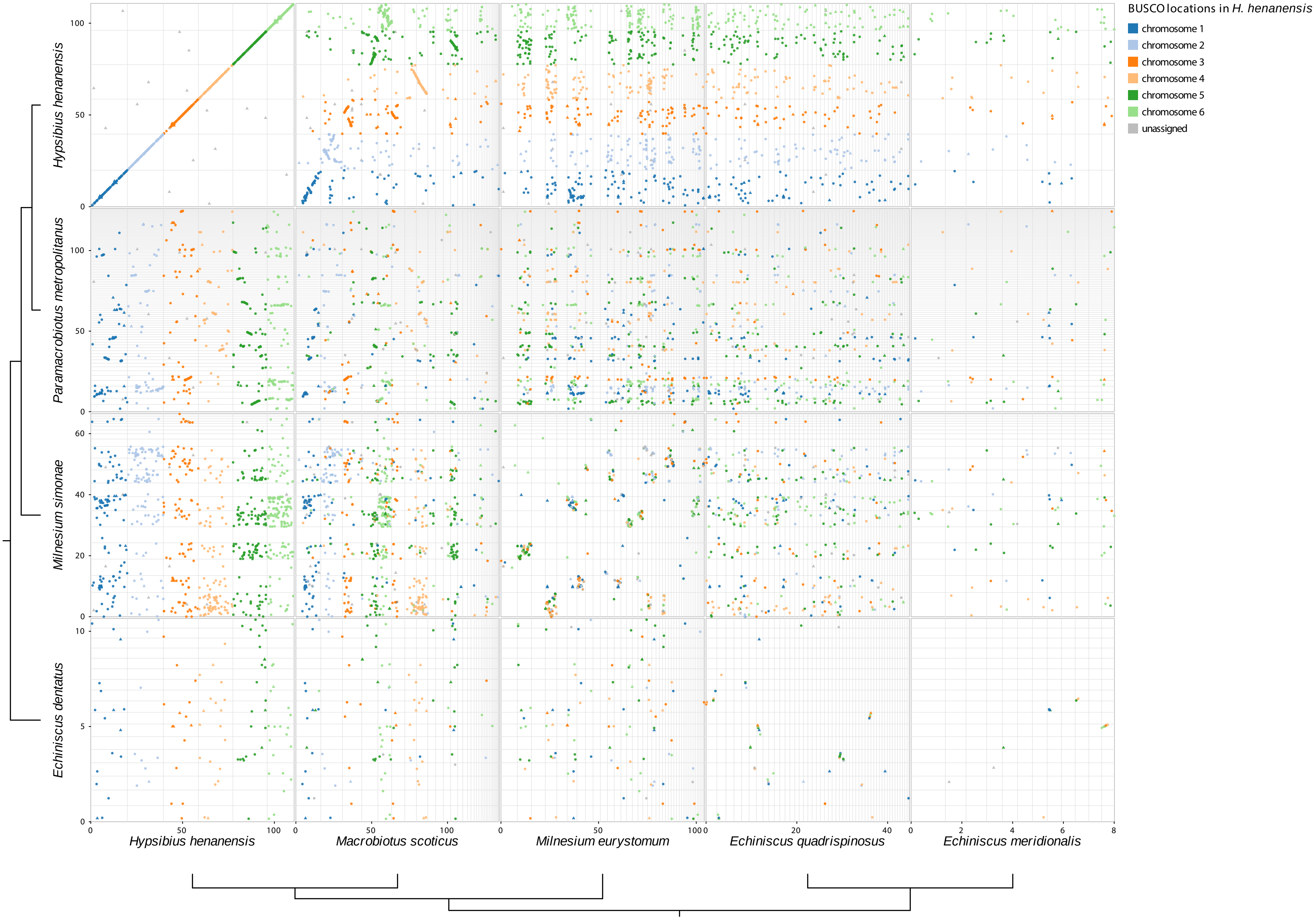

BUSCO locations in *H. henanensis*
chromosome 1
chromosome 2
chromosome 3
chromosome 4
chromosome 5
chromosome 6
unassigned
*Hypsibius henanensis*
0
50
100
*Paramacrobiotus metropolitanus*
0
50
100
*Milnesium simonae*
0
20
40
60
*Echiniscus dentatus*
0
5
10
0
50
100
*Hypsibius henanensis*
0
50
100
*Macrobiotus scoticus*
0
50
100
*Milnesium eurystomum*
0
20
40
*Echiniscus quadrispinosus*
0
2
4
6
8
*Echiniscus meridionalis*

### Supplementary Figure 2

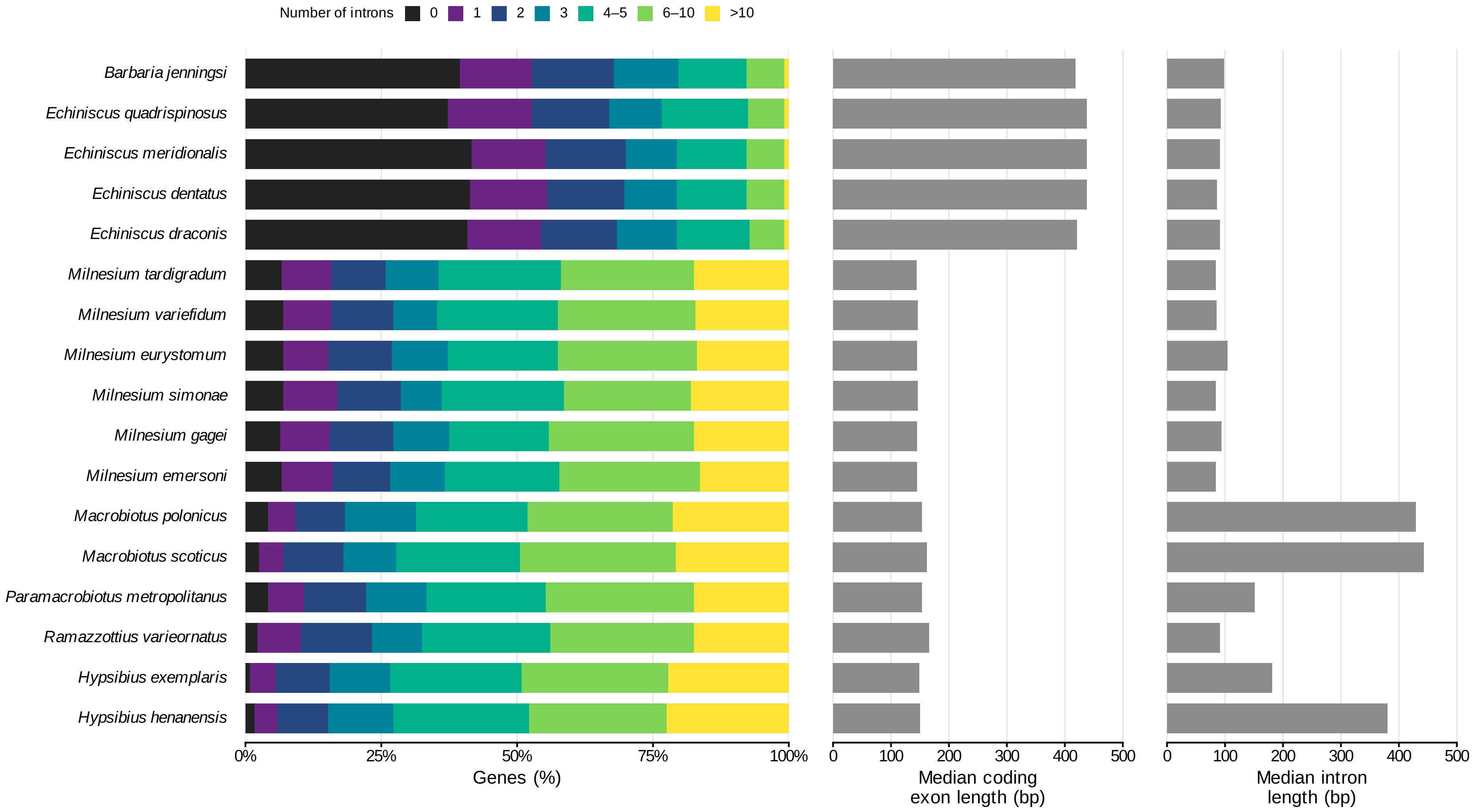

Number of introns
0
1
2
3
4–5
6–10
>10
Barbaria jenningsi
Echiniscus quadrispinosus
Echiniscus meridionalis
Echiniscus dentatus
Echiniscus draconis
Milnesium tardigradum
Milnesium variefidum
Milnesium eurystomum
Milnesium simonae
Milnesium gagei
Milnesium emersoni
Macrobiotus polonicus
Macrobiotus scoticus
Paramacrobiotus metropolitanus
Ramazzottius varieornatus
Hypsibius exemplaris
Hypsibius henanensis
0% 25% 50% 75% 100%
Genes (%)
0 100 200 300 400 500
Median coding exon length (bp)
0 100 200 300 400 500
Median intron length (bp)

### Supplementary Figure 3

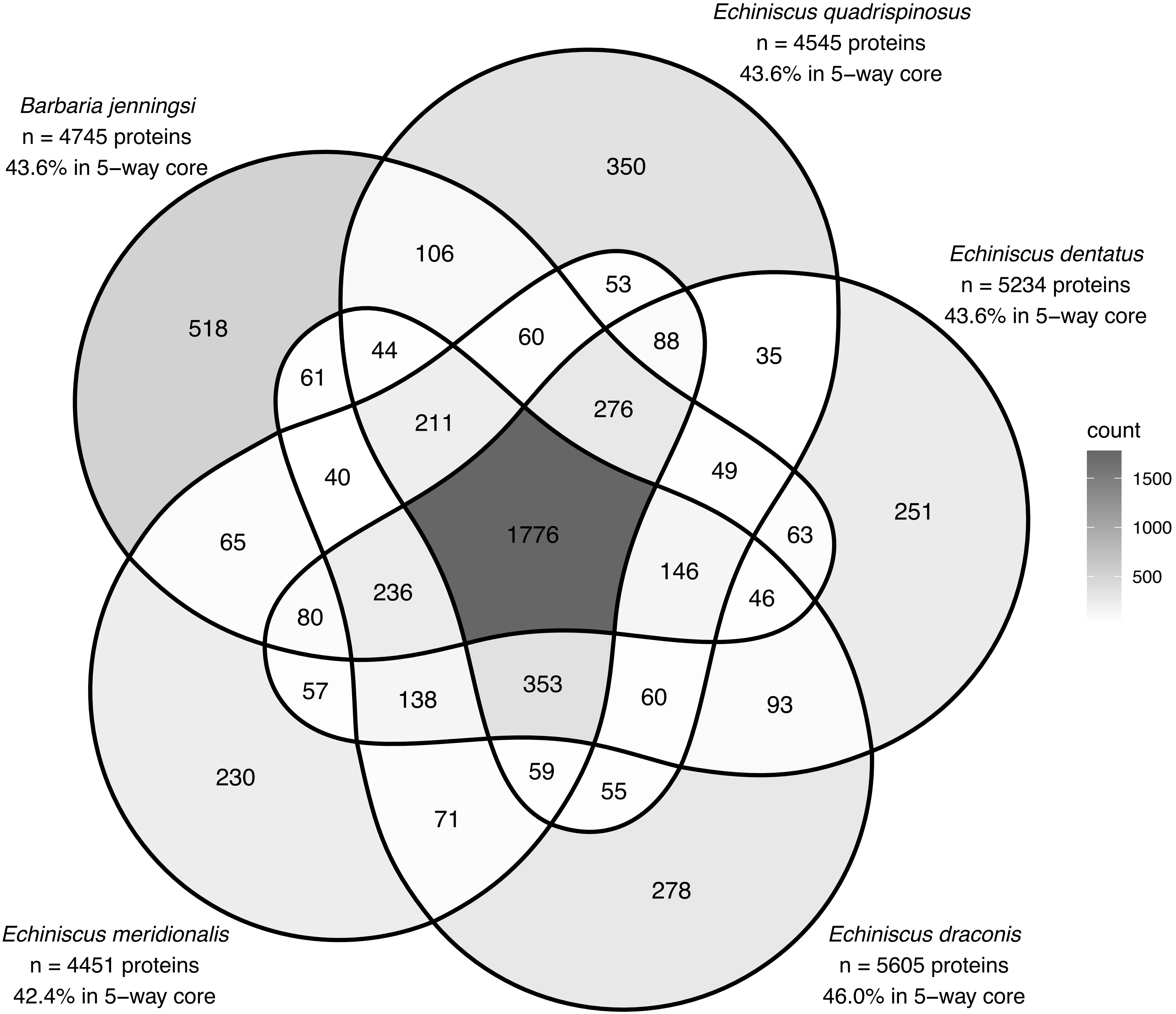

*Echiniscus quadrispinosus*
n = 4545 proteins
43.6% in 5−way core
*Barbaria jenningsi*
n = 4745 proteins
43.6% in 5−way core
*Echiniscus dentatus*
n = 5234 proteins
43.6% in 5−way core
*Echiniscus meridionalis*
n = 4451 proteins
42.4% in 5−way core
*Echiniscus draconis*
n = 5605 proteins
46.0% in 5−way core
350
106
53
518
60
88
35
44
61
276
211
49
40
251
1776
63
65
146
236
46
80
353
57
138
60
93
59
230
55
71
278
count
1500
1000
500

### Supplementary Figure 4

#### Root–rich / loss–preferred intron reconstruction within Echiniscidae

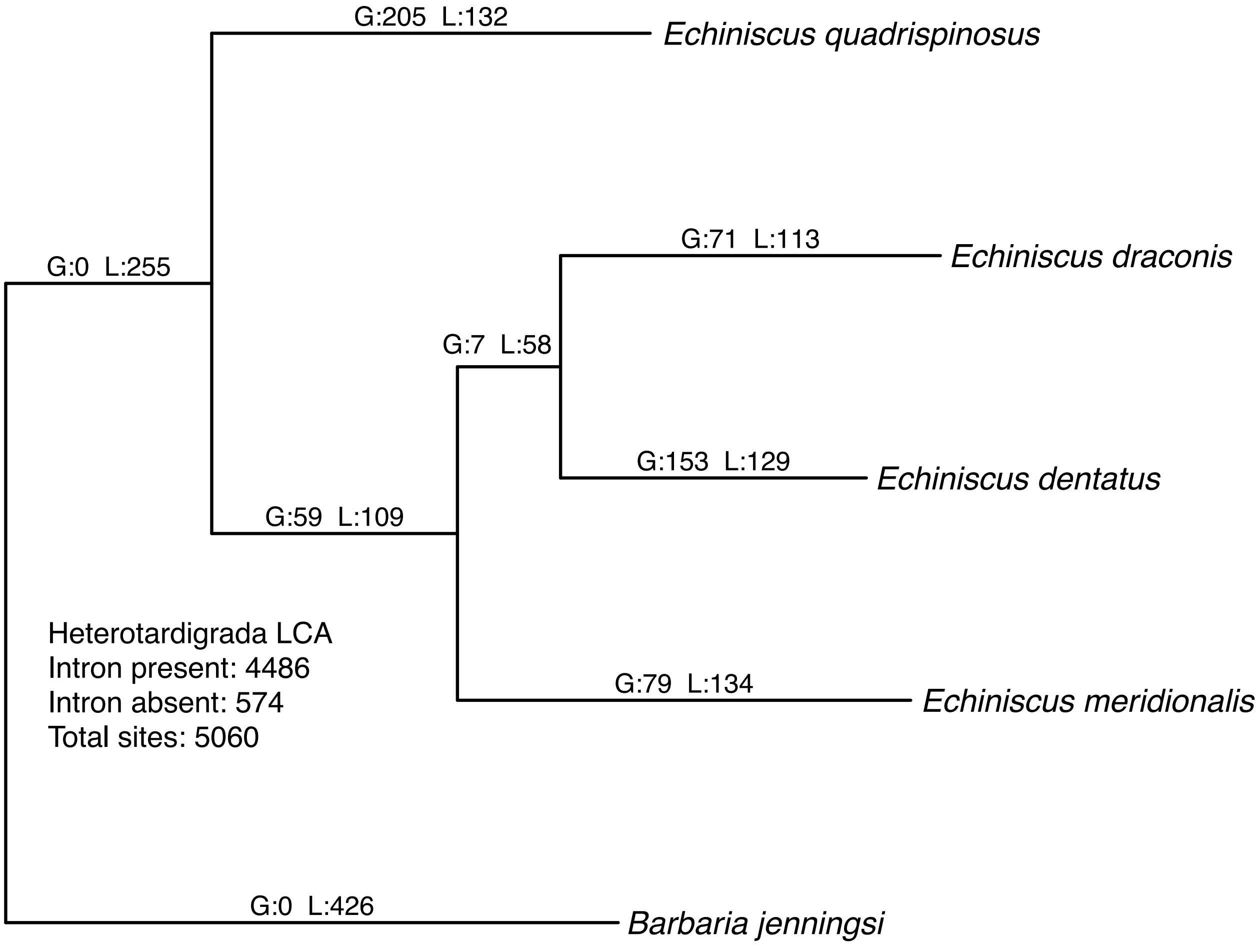

### Supplementary Figure 5

#### Top 50 Pfam domains by total abundance

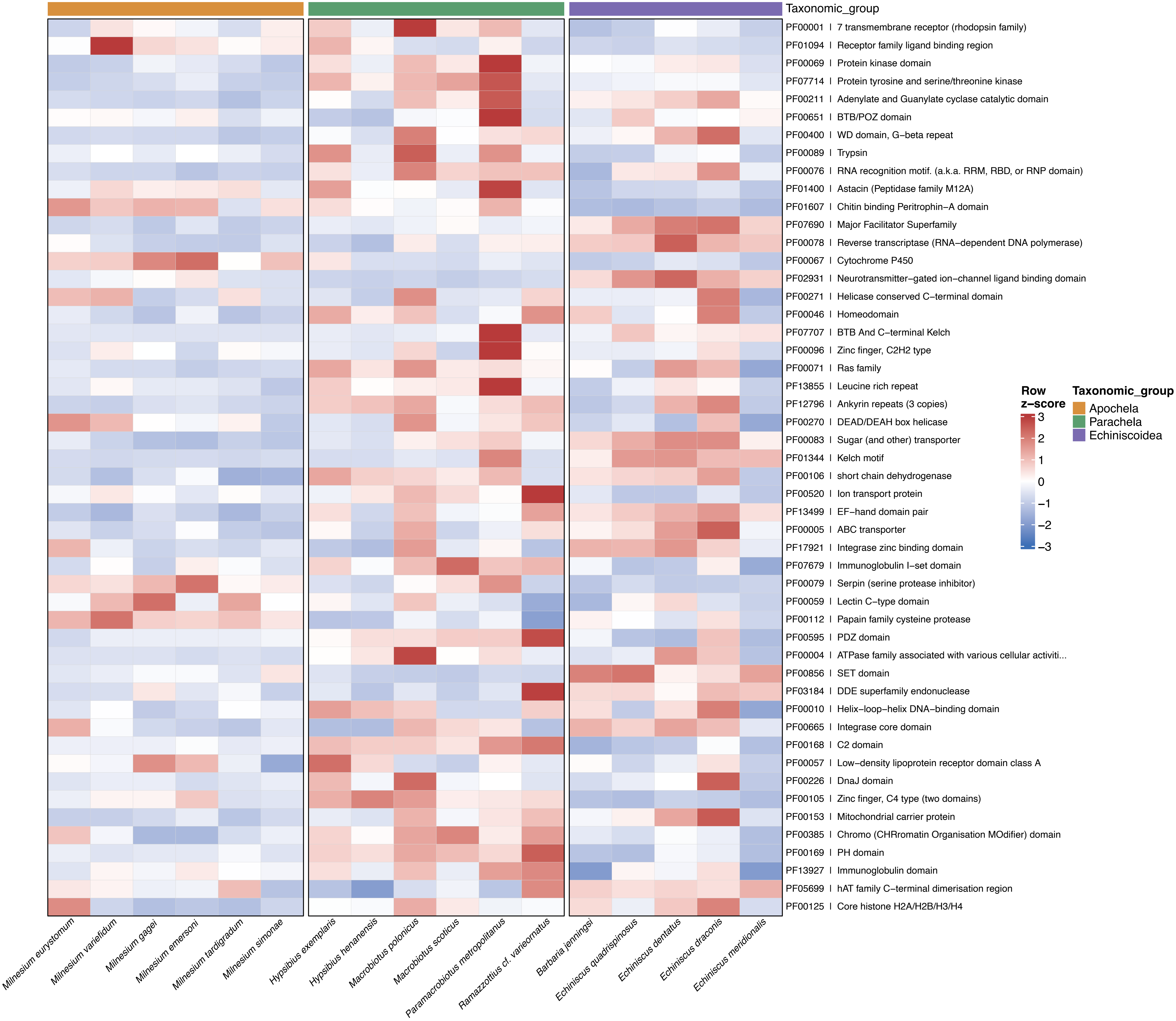

### Supplementary Figure 6

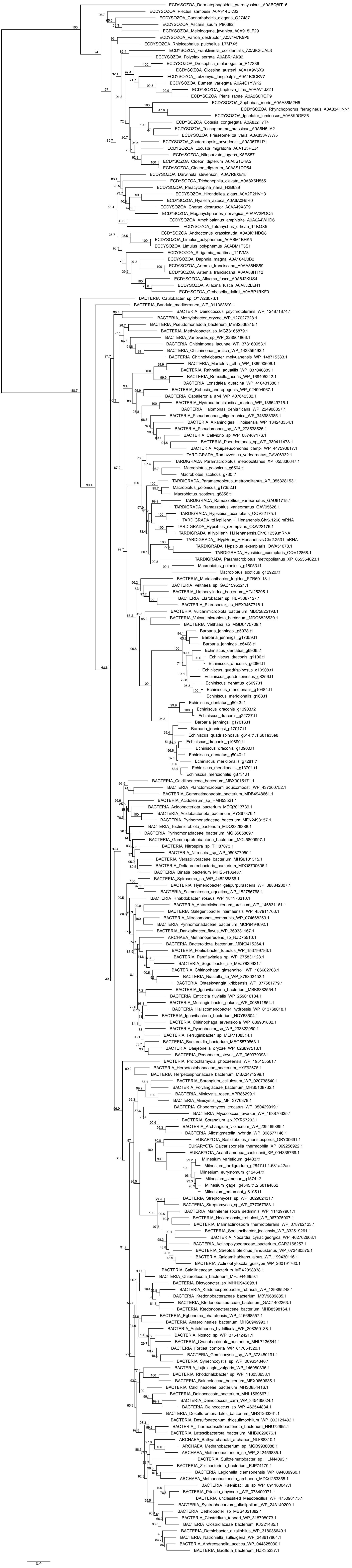

ECDYSOZOA_Dermatophagoides_pteronyssinus_A0ABQ8IT16
ECDYSOZOA_Plectus_sambesii_A0A914UKS2
ECDYSOZOA_Caenorhabditis_elegans_Q27487
ECDYSOZOA_Ascaris_suum_P90682
ECDYSOZOA_Meloidogyne_javanica_A0A915LF29
ECDYSOZOA_Varroa_destructor_A0A7M7K5P5
ECDYSOZOA_Rhipicephalus_pulchellus_L7M7X5
ECDYSOZOA_Frankliniella_occidentalis_A0A9C6UAL3
ECDYSOZOA_Polyplax_serrata_A0ABR1AK92
ECDYSOZOA_Drosophila_melanogaster_P17336
ECDYSOZOA_Glossina_austeni_A0A1A9V5X9
ECDYSOZOA_Lutzomyia_longipalpis_A0A1B0CRV7
ECDYSOZOA_Eumeta_variegata_A0A4C1YWK2
ECDYSOZOA_Leptosia_nina_A0AAV1JZZ1
ECDYSOZOA_Pieris_rapae_A0A2S0RQP9
ECDYSOZOA_Zophobas_morio_A0AA38M2H5
ECDYSOZOA_Rhynchophorus_ferrugineus_A0A834HNN1
ECDYSOZOA_Ignelater_luminosus_A0A8K0GEZ6
ECDYSOZOA_Cotesia_congregata_A0A8J2H7T4
ECDYSOZOA_Trichogramma_brassicae_A0A6H5IIA2
ECDYSOZOA_Frieseomelitta_varia_A0A833VWW5
ECDYSOZOA_Zootermopsis_nevadensis_A0A067RLP1
ECDYSOZOA_Locusta_migratoria_A0A1B3PEJ4
ECDYSOZOA_Nilaparvata_lugens_K8ES57
ECDYSOZOA_Cloeon_dipterum_A0A8S1D4A5
ECDYSOZOA_Cloeon_dipterum_A0A8S1DD54
ECDYSOZOA_Darwinula_stevensoni_A0A7R8XE15
ECDYSOZOA_Trichonephila_clavata_A0A8X6H555
ECDYSOZOA_Paracyclopina_nana_H2B639
ECDYSOZOA_Hirondellea_gigas_A0A2P2HVH3
ECDYSOZOA_Hyalella_azteca_A0A6A0H5R0
ECDYSOZOA_Cherax_destructor_A0AA49X8T9
ECDYSOZOA_Meganyctiphanes_norvegica_A0AAV2PQQ5
ECDYSOZOA_Amphibalanus_amphitrite_A0A6A4WHD6
ECDYSOZOA_Tetranychus_urticae_T1KQX5
ECDYSOZOA_Androctonus_crassicauda_A0A8K1NDQ8
ECDYSOZOA_Limulus_polyphemus_A0ABM1BHK5
ECDYSOZOA_Limulus_polyphemus_A0ABM1T3S1
ECDYSOZOA_Strigamia_maritima_T1IVM3
ECDYSOZOA_Daphnia_magna_A0A164U0B2
ECDYSOZOA_Artemia_franciscana_A0AA88HS59
ECDYSOZOA_Artemia_franciscana_A0AA88HT12
ECDYSOZOA_Allacma_fusca_A0A8J2KUS4
ECDYSOZOA_Allacma_fusca_A0A8J2LEH1
ECDYSOZOA_Orchesella_dallaii_A0ABP1RKF0
BACTERIA_Caulobacter_sp_OYW26073.1
BACTERIA_Banduia_mediterranea_WP_311363690.1
BACTERIA_Deinococcus_psychrotolerans_WP_124871874.1
BACTERIA_Methylobacter_oryzae_WP_127027728.1
BACTERIA_Pseudomonadota_bacterium_MES2536315.1
BACTERIA_Methylobacter_sp_MGZ8165879.1
BACTERIA_Variovorax_sp_WP_323501866.1
BACTERIA_Chitinimonas_lacunae_WP_378160953.1
BACTERIA_Chitinimonas_arctica_WP_143856492.1
BACTERIA_Chitinolyticbacter_meiyuanensis_WP_148715383.1
BACTERIA_Martelella_alba_WP_136990606.1
BACTERIA_Rahnella_aquatilis_WP_037040889.1
BACTERIA_Rouxiella_aceris_WP_169405242.1
BACTERIA_Lonsdalea_quercina_WP_410431380.1
BACTERIA_Robbsia_andropogonis_WP_024904967.1
BACTERIA_Caballeronia_arvi_WP_407642382.1
BACTERIA_Hydrocarboniclastica_marina_WP_136549715.1
BACTERIA_Halomonas_denitrificans_WP_224908857.1
BACTERIA_Pseudomonas_oligotrophica_WP_348983385.1
BACTERIA_Alkanindiges_illinoisensis_WP_134243354.1
BACTERIA_Pseudomonas_sp_WP_273538525.1
BACTERIA_Cellvibrio_sp_WP_087467176.1
BACTERIA_Pseudomonas_sp_WP_339411478.1
BACTERIA_Aquipseudomonas_campi_WP_447590617.1
TARDIGRADA_Ramazzottius_varieornatus_GAV06932.1
TARDIGRADA_Paramacrobiotus_metropolitanus_XP_055336647.1
Macrobiotus_polonicus_g6504.t1
Macrobiotus_scoticus_g730.t1
TARDIGRADA_Paramacrobiotus_metropolitanus_XP_055328153.1
Macrobiotus_polonicus_g17352.t1
Macrobiotus_scoticus_g8856.t1
TARDIGRADA_Ramazzottius_varieornatus_GAU91715.1
TARDIGRADA_Ramazzottius_varieornatus_GAV05626.1
TARDIGRADA_Hypsibius_exemplaris_OQV22175.1
TARDIGRADA_ttHypHenn_H.Henanensis.Chr6.1260.mRNA
TARDIGRADA_Hypsibius_exemplaris_OQV22176.1
TARDIGRADA_ttHypHenn_H.Henanensis.Chr6.1259.mRNA
TARDIGRADA_ttHypHenn_H.Henanensis.Chr2.2531.mRNA
TARDIGRADA_Hypsibius_exemplaris_OWA51078.1
TARDIGRADA_Hypsibius_exemplaris_OQV12868.1
TARDIGRADA_Paramacrobiotus_metropolitanus_XP_055354023.1
Macrobiotus_polonicus_g18053.t1
Macrobiotus_scoticus_g12920.t1
BACTERIA_Meridianibacter_frigidus_PZR60118.1
BACTERIA_Velthaea_sp_GAC1595321.1
BACTERIA_Limnocylindria_bacterium_HTJ25205.1
BACTERIA_Elarobacter_sp_HEV3087127.1
BACTERIA_Elarobacter_sp_HEX3467718.1
BACTERIA_Vulcanimicrobiota_bacterium_MBC5825193.1
BACTERIA_Vulcanimicrobiota_bacterium_MDQ6826539.1
BACTERIA_Velthaea_sp_MGD0475709.1
Barbaria_jenningsi_g5978.t1
Barbaria_jenningsi_g17359.t1
Barbaria_jenningsi_g6408.t1
Echiniscus_dentatus_g6906.t1
Echiniscus_draconis_g1106.t1
Echiniscus_draconis_g6086.t1
Echiniscus_quadrispinosus_g10908.t1
Echiniscus_quadrispinosus_g8256.t1
Echiniscus_dentatus_g6097.t1
Echiniscus_meridionalis_g10484.t1
Echiniscus_meridionalis_g168.t1
Echiniscus_dentatus_g5043.t1
Echiniscus_draconis_g10903.t2
Echiniscus_draconis_g22727.t1
Barbaria_jenningsi_g17016.t1
Barbaria_jenningsi_g17017.t1
Echiniscus_quadrispinosus_g614.t1.1.681a33e8
Echiniscus_draconis_g10899.t1
Echiniscus_draconis_g10900.t1
Echiniscus_dentatus_g5040.t1
Echiniscus_meridionalis_g7281.t1
Echiniscus_meridionalis_g13701.t1
Echiniscus_meridionalis_g8731.t1
BACTERIA_Caldilineaceae_bacterium_MBX3015171.1
BACTERIA_Planctomicrobium_aquicomposti_WP_437200752.1
BACTERIA_Gemmatimonadota_bacterium_MDB4948661.1
BACTERIA_Acidoferrum_sp_HMH53521.1
BACTERIA_Acidobacteriota_bacterium_MDQ3013739.1
BACTERIA_Acidobacteriota_bacterium_PYS67876.1
BACTERIA_Pyrinomonadaceae_bacterium_MFN2493157.1
BACTERIA_Tectimicrobiota_bacterium_MDQ3829388.1
BACTERIA_Pyrinomonadaceae_bacterium_MGI8565869.1
BACTERIA_Gammaproteobacteria_bacterium_MCL5800997.1
BACTERIA_Nitrospira_sp_THI87073.1
BACTERIA_Nitrospira_sp_WP_080877950.1
BACTERIA_Versatilivoraceae_bacterium_MHS6101315.1
BACTERIA_Deltaproteobacteria_bacterium_MDO8700606.1
BACTERIA_Binatia_bacterium_MHS5410648.1
BACTERIA_Spirosoma_sp_WP_445265856.1
BACTERIA_Hymenobacter_gelipurpurascens_WP_088842307.1
BACTERIA_Salmonirosea_aquatica_WP_152756768.1
BACTERIA_Rhabdobacter_roseus_WP_184176310.1
BACTERIA_Antarcticibacterium_arcticum_WP_146831161.1
BACTERIA_Salegentibacter_haimaensis_WP_457911703.1
BACTERIA_Nitrosomonas_communis_WP_074668259.1
BACTERIA_Pyrinomonadaceae_bacterium_MCP9494692.1
BACTERIA_Danxiaibacter_flavus_WP_369331167.1
ARCHAEA_Methanoperedens_sp_NJD75510.1
BACTERIA_Bacteroidota_bacterium_MBK9415264.1
BACTERIA_Foetidibacter_luteolus_WP_153799786.1
BACTERIA_Paraflavitalea_sp_WP_275831128.1
BACTERIA_Segetibacter_sp_MEJ7829921.1
BACTERIA_Chitinophaga_ginsengisoli_WP_106602708.1
BACTERIA_Niastella_sp_WP_375303452.1
BACTERIA_Ohtaekwangia_kribbensis_WP_377581779.1
BACTERIA_Ignavibacteria_bacterium_MBK8382554.1
BACTERIA_Emticicia_fluvialis_WP_259016184.1
BACTERIA_Mucilaginibacter_paludis_WP_008511854.1
BACTERIA_Haliscomenobacter_hydrossis_WP_013768018.1
BACTERIA_Ignavibacteria_bacterium_HQY53504.1
BACTERIA_Chitinophaga_arvensicola_WP_089901802.1
BACTERIA_Dyadobacter_sp_WP_233822950.1
BACTERIA_Ferruginibacter_sp_MEP7108514.1
BACTERIA_Bacteroidia_bacterium_MEO5570863.1
BACTERIA_Daejeonella_oryzae_WP_026897518.1
BACTERIA_Pedobacter_steynii_WP_069379098.1
BACTERIA_Protochlamydia_phocaeensis_WP_195155561.1
BACTERIA_Herpetosiphonaceae_bacterium_HYF62578.1
BACTERIA_Herpetosiphonaceae_bacterium_MBA3471299.1
BACTERIA_Sorangium_cellulosum_WP_020738540.1
BACTERIA_Polyangiaceae_bacterium_MHS5108732.1
BACTERIA_Minicystis_rosea_APR86299.1
BACTERIA_Minicystis_sp_MFT3776379.1
BACTERIA_Chondromyces_crocatus_WP_050429919.1
BACTERIA_Myxococcus_eversor_WP_163870335.1
BACTERIA_Sorangium_sp_XXR57202.1
BACTERIA_Archangium_violaceum_WP_239469889.1
BACTERIA_Allostigmatella_hybrida_WP_398577146.1
EUKARYOTA_Basidiobolus_meristosporus_ORY00691.1
EUKARYOTA_Calcarisporiella_thermophila_XP_069256922.1
EUKARYOTA_Acanthamoeba_castellanii_XP_004335769.1
Milnesium_variefidum_g4433.t1
Milnesium_tardigradum_g2847.t1.1.681a42ae
Milnesium_eurystomum_g12454.t1
Milnesium_simonae_g1574.t2
Milnesium_gagei_g4345.t1.2.681a4862
Milnesium_emersoni_g8105.t1
BACTERIA_Streptomyces_sp_WP_362962431.1
BACTERIA_Streptomyces_sp_WP_077057983.1
BACTERIA_Marinitenerispora_sediminis_WP_114397901.1
BACTERIA_Nocardiopsis_trehalosi_WP_067975007.1
BACTERIA_Marinactinospora_thermotolerans_WP_078762123.1
BACTERIA_Speluncibacter_jeojiensis_WP_332519261.1
BACTERIA_Nocardia_cyriacigeorgica_WP_462762608.1
BACTERIA_Actinopolysporaceae_bacterium_CAR2168257.1
BACTERIA_Streptoalloteichus_hindustanus_WP_073480575.1
BACTERIA_Qaidamihabitans_albus_WP_199430116.1
BACTERIA_Actinophytocola_gossypii_WP_260191760.1
BACTERIA_Caldilineaceae_bacterium_MBX2998838.1
BACTERIA_Chloroflexota_bacterium_MHJ9446959.1
BACTERIA_Dictyobacter_sp_MHH6946898.1
BACTERIA_Ktedonosporobacter_rubrisoli_WP_129885248.1
BACTERIA_Ktedonobacteraceae_bacterium_MBV9689835.1
BACTERIA_Ktedonobacteraceae_bacterium_GAC1402263.1
BACTERIA_Ktedonobacteraceae_bacterium_MHB8598164.1
BACTERIA_Egbenema_bharatensis_WP_416668557.1
BACTERIA_Anaerolineales_bacterium_MHS0949993.1
BACTERIA_Aetokthonos_hydrillicola_WP_208350138.1
BACTERIA_Nostoc_sp_WP_375472421.1
BACTERIA_Cyanobacteriota_bacterium_MHL7136544.1
BACTERIA_Fortiea_contorta_WP_017654320.1
BACTERIA_Geminocystis_sp_WP_373480191.1
BACTERIA_Synechocystis_sp_WP_009634346.1
BACTERIA_Lujinxingia_vulgaris_WP_146980336.1
BACTERIA_Rhodohalobacter_sp_WP_116033638.1
BACTERIA_Balneolaceae_bacterium_MEX0660635.1
BACTERIA_Caldilineaceae_bacterium_MHS0854416.1
BACTERIA_Deinococcota_bacterium_MHL1569667.1
BACTERIA_Deinococcus_carri_WP_345465024.1
BACTERIA_Deinococcus_sp_WP_462544834.1
BACTERIA_Desulfuromonadales_bacterium_MHS1263361.1
BACTERIA_Desulfonatronum_thiosulfatophilum_WP_092121492.1
BACTERIA_Thermodesulfobacteriota_bacterium_HNU72655.1
BACTERIA_Latescibacterota_bacterium_MHB9029876.1
ARCHAEA_Bathyarchaeota_archaeon_NLF88310.1
ARCHAEA_Methanobacterium_sp_MGB9938088.1
ARCHAEA_Methanobacterium_sp_WP_342459835.1
BACTERIA_Sulfotelmatobacter_sp_HLN44093.1
BACTERIA_Zixiibacteriota_bacterium_RJP74179.1
BACTERIA_Legionella_clemsonensis_WP_094089960.1
ARCHAEA_Methanobacteriota_archaeon_MDQ1253355.1
BACTERIA_Paenibacillus_sp_WP_091160047.1
BACTERIA_Priestia_abyssalis_WP_078409971.1
BACTERIA_unclassified_Mesobacillus_WP_475098175.1
BACTERIA_Syntrophocurvum_alkaliphilum_WP_243140200.1
BACTERIA_Dethiobacter_sp_MBS4021882.1
BACTERIA_Clostridium_tanneri_WP_318798073.1
BACTERIA_Clostridiaceae_bacterium_KJS21485.1
BACTERIA_Dethiobacter_alkaliphilus_WP_318036649.1
BACTERIA_Natroniella_sulfidigena_WP_248617864.1
BACTERIA_Andreesenella_acetica_WP_044825030.1
BACTERIA_Bacillota_bacterium_HZK35237.1
26.7
65.6
50.3
100
92
24
85.4
100
99.4
92.1
71.7
99.8
99.9
97
91.3
100
47.6
72.9
100
27
20.7
89.7
94.5
75.7
92.8
100
88.4
23.5
23.7
99
40.8
68.4
47.2
96.6
25.7
95.5
100
93.3
97.3
78
100
39.2
100
73.8
98.4
28.7
97.1
96.8
91.8
99
97.7
99.9
100
99.9
99.8
88.7
95.9
96.3
80.8
100
93.8
98.6
76.4
90.9
99.7
94.8
76.5
97.4
96.7
87.9
100
100
99.4
95.7
99.9
97.9
91.2
100
93.7
100
83.4
100
77.7
99.7
60.1
99.8
99.4
56.2
72.1
97.2
100
96.3
65.2
95.2
94.1
63.8
100
99.8
99.7
100
71.4
68.6
37.1
72.8
100
95.8
100
99.9
100
95.3
99.4
51.5
84.9
96.6
32.5
93.5
72.4
96.5
74.1
66.6
85.8
58.3
100
70.5
96.6
14
93
97.6
99.4
37
95.9
80.5
100
92.5
99.5
99.8
90.3
80.6
100
97.4
74.1
97.8
87.9
44.6
97.4
76
90.5
8.1
92
30.3
97.3
98.1
72.6
87.3
61
84.1
38
93.1
83.7
93.8
99.9
87.1
99.2
100
95.3
99.9
87.6
79.4
99.6
96.3
97
70.8
100
35.6
99.5
99.2
100
96.4
93.3
96.5
96.9
99.4
100
99.5
70.2
97.3
99.1
98.3
91.2
48.8
96.3
15.9
99.7
96.1
100
95.8
96
56.4
81.3
22.6
94.6
100
97.9
29.7
99.7
99.1
48.8
77.4
100
93.2
100
99.1
99.9
65.2
98.3
99.8
99.8
97.8
100
88.6
87.3
63.7
98.3
16.4
92.8
100
78.5
99.5
96.4
61
66.2
86.5
4
84.7
86
0.4

### Supplementary Figure 7

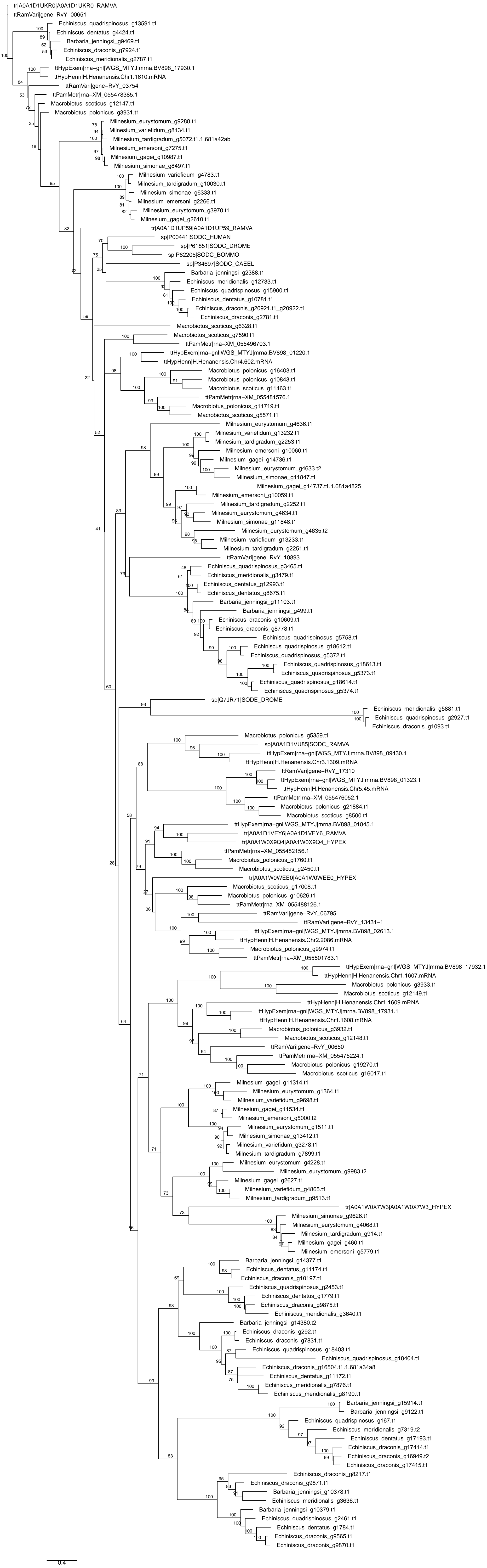

tr|A0A1D1UKR0|A0A1D1UKR0_RAMVA
ttRamVari|gene−RvY_00651
Echiniscus_quadrispinosus_g13591.t1
Echiniscus_dentatus_g4424.t1
Barbaria_jenningsi_g9469.t1
Echiniscus_draconis_g7924.t1
Echiniscus_meridionalis_g2787.t1
ttHypExem|rna−gnl|WGS_MTYJ|mrna.BV898_17930.1
ttHypHenn|H.Henanensis.Chr1.1610.mRNA
ttRamVari|gene−RvY_03754
ttPamMetr|rna−XM_055478385.1
Macrobiotus_scoticus_g12147.t1
Macrobiotus_polonicus_g3931.t1
Milnesium_eurystomum_g9288.t1
Milnesium_variefidum_g8134.t1
Milnesium_tardigradum_g5072.t1.1.681a42ab
Milnesium_emersoni_g7275.t1
Milnesium_gagei_g10987.t1
Milnesium_simonae_g8497.t1
Milnesium_variefidum_g4783.t1
Milnesium_tardigradum_g10030.t1
Milnesium_simonae_g6333.t1
Milnesium_emersoni_g2266.t1
Milnesium_eurystomum_g3970.t1
Milnesium_gagei_g2610.t1
tr|A0A1D1UP59|A0A1D1UP59_RAMVA
sp|P00441|SODC_HUMAN
sp|P61851|SODC_DROME
sp|P82205|SODC_BOMMO
sp|P34697|SODC_CAEEL
Barbaria_jenningsi_g2388.t1
Echiniscus_meridionalis_g12733.t1
Echiniscus_quadrispinosus_g15900.t1
Echiniscus_dentatus_g10781.t1
Echiniscus_draconis_g20921.t1_g20922.t1
Echiniscus_draconis_g2781.t1
Macrobiotus_scoticus_g6328.t1
Macrobiotus_scoticus_g7590.t1
ttPamMetr|rna−XM_055496703.1
ttHypExem|rna−gnl|WGS_MTYJ|mrna.BV898_01220.1
ttHypHenn|H.Henanensis.Chr4.602.mRNA
Macrobiotus_polonicus_g16403.t1
Macrobiotus_polonicus_g10843.t1
Macrobiotus_scoticus_g11463.t1
ttPamMetr|rna−XM_055481576.1
Macrobiotus_polonicus_g11719.t1
Macrobiotus_scoticus_g5571.t1
Milnesium_eurystomum_g4636.t1
Milnesium_variefidum_g13232.t1
Milnesium_tardigradum_g2253.t1
Milnesium_emersoni_g10060.t1
Milnesium_gagei_g14736.t1
Milnesium_eurystomum_g4633.t2
Milnesium_simonae_g11847.t1
Milnesium_gagei_g14737.t1.1.681a4825
Milnesium_emersoni_g10059.t1
Milnesium_tardigradum_g2252.t1
Milnesium_eurystomum_g4634.t1
Milnesium_simonae_g11848.t1
Milnesium_eurystomum_g4635.t2
Milnesium_variefidum_g13233.t1
Milnesium_tardigradum_g2251.t1
ttRamVari|gene−RvY_10893
Echiniscus_quadrispinosus_g3465.t1
Echiniscus_meridionalis_g3479.t1
Echiniscus_dentatus_g12993.t1
Echiniscus_dentatus_g8675.t1
Barbaria_jenningsi_g11103.t1
Barbaria_jenningsi_g499.t1
Echiniscus_draconis_g10609.t1
Echiniscus_draconis_g8778.t1
Echiniscus_quadrispinosus_g5758.t1
Echiniscus_quadrispinosus_g18612.t1
Echiniscus_quadrispinosus_g5372.t1
Echiniscus_quadrispinosus_g18613.t1
Echiniscus_quadrispinosus_g5373.t1
Echiniscus_quadrispinosus_g18614.t1
Echiniscus_quadrispinosus_g5374.t1
sp|Q7JR71|SODE_DROME
Echiniscus_meridionalis_g5881.t1
Echiniscus_quadrispinosus_g2927.t1
Echiniscus_draconis_g1093.t1
Macrobiotus_polonicus_g5359.t1
sp|A0A1D1VU85|SODC_RAMVA
ttHypExem|rna−gnl|WGS_MTYJ|mrna.BV898_09430.1
ttHypHenn|H.Henanensis.Chr3.1309.mRNA
ttRamVari|gene−RvY_17310
ttHypExem|rna−gnl|WGS_MTYJ|mrna.BV898_01323.1
ttHypHenn|H.Henanensis.Chr5.45.mRNA
ttPamMetr|rna−XM_055476052.1
Macrobiotus_polonicus_g21884.t1
Macrobiotus_scoticus_g8500.t1
ttHypExem|rna−gnl|WGS_MTYJ|mrna.BV898_01845.1
tr|A0A1D1VEY6|A0A1D1VEY6_RAMVA
tr|A0A1W0X9Q4|A0A1W0X9Q4_HYPEX
ttPamMetr|rna−XM_055482156.1
Macrobiotus_polonicus_g1760.t1
Macrobiotus_scoticus_g2450.t1
tr|A0A1W0WEE0|A0A1W0WEE0_HYPEX
Macrobiotus_scoticus_g17008.t1
Macrobiotus_polonicus_g10626.t1
ttPamMetr|rna−XM_055488126.1
ttRamVari|gene−RvY_06795
ttRamVari|gene−RvY_13431−1
ttHypExem|rna−gnl|WGS_MTYJ|mrna.BV898_02613.1
ttHypHenn|H.Henanensis.Chr2.2086.mRNA
Macrobiotus_polonicus_g9974.t1
ttPamMetr|rna−XM_055501783.1
ttHypExem|rna−gnl|WGS_MTYJ|mrna.BV898_17932.1
ttHypHenn|H.Henanensis.Chr1.1607.mRNA
Macrobiotus_polonicus_g3933.t1
Macrobiotus_scoticus_g12149.t1
ttHypHenn|H.Henanensis.Chr1.1609.mRNA
ttHypExem|rna−gnl|WGS_MTYJ|mrna.BV898_17931.1
ttHypHenn|H.Henanensis.Chr1.1608.mRNA
Macrobiotus_polonicus_g3932.t1
Macrobiotus_scoticus_g12148.t1
ttRamVari|gene−RvY_00650
ttPamMetr|rna−XM_055475224.1
Macrobiotus_polonicus_g19270.t1
Macrobiotus_scoticus_g16017.t1
Milnesium_gagei_g11314.t1
Milnesium_eurystomum_g1364.t1
Milnesium_variefidum_g9698.t1
Milnesium_gagei_g11534.t1
Milnesium_emersoni_g5000.t2
Milnesium_eurystomum_g1511.t1
Milnesium_simonae_g13412.t1
Milnesium_variefidum_g3278.t1
Milnesium_tardigradum_g7899.t1
Milnesium_eurystomum_g4228.t1
Milnesium_eurystomum_g9983.t2
Milnesium_gagei_g2627.t1
Milnesium_variefidum_g4865.t1
Milnesium_tardigradum_g9513.t1
tr|A0A1W0X7W3|A0A1W0X7W3_HYPEX
Milnesium_simonae_g9626.t1
Milnesium_eurystomum_g4068.t1
Milnesium_tardigradum_g914.t1
Milnesium_gagei_g460.t1
Milnesium_emersoni_g5779.t1
Barbaria_jenningsi_g14377.t1
Echiniscus_dentatus_g11174.t1
Echiniscus_draconis_g10197.t1
Echiniscus_quadrispinosus_g2453.t1
Echiniscus_dentatus_g1779.t1
Echiniscus_draconis_g9875.t1
Echiniscus_meridionalis_g3640.t1
Barbaria_jenningsi_g14380.t2
Echiniscus_draconis_g292.t1
Echiniscus_draconis_g7831.t1
Echiniscus_quadrispinosus_g18403.t1
Echiniscus_quadrispinosus_g18404.t1
Echiniscus_draconis_g16504.t1.1.681a34a8
Echiniscus_dentatus_g11172.t1
Echiniscus_meridionalis_g7876.t1
Echiniscus_meridionalis_g8190.t1
Barbaria_jenningsi_g15914.t1
Barbaria_jenningsi_g9122.t1
Echiniscus_quadrispinosus_g167.t1
Echiniscus_meridionalis_g7319.t2
Echiniscus_dentatus_g17193.t1
Echiniscus_draconis_g17414.t1
Echiniscus_draconis_g16949.t2
Echiniscus_draconis_g17415.t1
Echiniscus_draconis_g8217.t1
Echiniscus_draconis_g9871.t1
Barbaria_jenningsi_g10378.t1
Echiniscus_meridionalis_g3636.t1
Barbaria_jenningsi_g10379.t1
Echiniscus_quadrispinosus_g2461.t1
Echiniscus_dentatus_g1784.t1
Echiniscus_draconis_g9565.t1
Echiniscus_draconis_g9870.t1
100
100
89
52
53
84
100
53
72
35
18
95
78
94
100
97
98
82
100
100
89
81
82
72
59
75
70
100
25
100
92
81
100
100
22
52
100
41
98
100
100
100
91
99
100
60
83
98
99
100
100
99
99
100
99
100
96
97
92
98
98
79
100
48
61
100
88
89
100
92
99
100
98
100
100
100
28
93
100
100
64
58
88
100
96
100
100
100
100
100
100
79
91
94
100
100
100
27
100
98
36
100
100
99
100
100
66
71
100
100
100
100
99
100
100
92
100
94
100
100
71
100
100
100
87
100
94
90
92
73
100
100
99
100
73
100
83
84
97
99
98
69
100
98
100
100
100
100
100
100
87
95
87
75
100
83
100
100
92
97
97
100
99
100
95
83
91
100
100
100
100
0.4

### Supplementary Figure 8

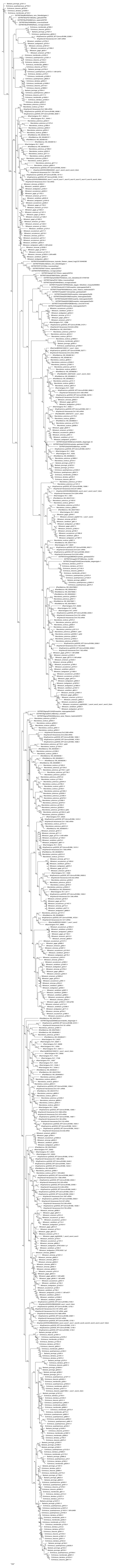

Barbaria_jenningsi_g1041.t1
Echiniscus_quadrispinosus_g7700.t1
Echiniscus_draconis_g6709.t2
Echiniscus_dentatus_g10306.t1
Echiniscus_meridionalis_g7125.t1
GSTREF|Mu|B8JIS5|Danio_rerio_Zebrafish|gstm.3
GSTREF|Mu|P20136|Gallus_gallus|GSTM2
GSTREF|Mu|P09488|Homo_sapiens|GSTM1
GSTREF|Mu|O35660|Mus_musculus|Gstm6
GSTREF|Mu|P04905|Rattus_norvegicus|Gstm1
Echiniscus_meridionalis_g7286.t1
Echiniscus_draconis_g5433.t1
Barbaria_jenningsi_g17627.t1
Echiniscus_quadrispinosus_g6552.t1
ttHypExem|rna-gnl|WGS_MTYJ|mrna.BV898_02380.1
ttHypHenn|H.Henanensis.Chr1.2497.mRNA
Milnesium_variefidum_g12764.t1
Milnesium_tardigradum_g7579.t1
Milnesium_simonae_g10919.t1
Milnesium_eurystomum_g11956.t1
Milnesium_gagei_g629.t1
Milnesium_emersoni_g7788.t1
Echiniscus_meridionalis_g14532.t1
Echiniscus_quadrispinosus_g13351.t1
Echiniscus_draconis_g17443.t1
Echiniscus_dentatus_g19342.t1
Echiniscus_meridionalis_g8996.t1
Echiniscus_draconis_g17764.t1
Barbaria_jenningsi_g12700.t1
Echiniscus_quadrispinosus_g12572.t1.1.681a347d
Echiniscus_dentatus_g1476.t1
Echiniscus_meridionalis_g10280.t1
Echiniscus_quadrispinosus_g9625.t1
Echiniscus_dentatus_g8353.t1
Echiniscus_meridionalis_g14908.t1
Echiniscus_draconis_g16118.t1
Echiniscus_draconis_g19898.t1
Barbaria_jenningsi_g17654.t1
Echiniscus_quadrispinosus_g9624.t1
Echiniscus_draconis_g16117.t1
Echiniscus_meridionalis_g14909.t1
Echiniscus_dentatus_g10305.t1
Echiniscus_dentatus_g8352.t1
Macrobiotus_polonicus_g13919.t1
Macrobiotus_scoticus_g1106.t1
ttHypHenn|H.Henanensis.Chr2.1885.mRNA
ttHypExem|rna-gnl|WGS_MTYJ|mrna.BV898_06086.1
ttHypExem|rna-gnl|WGS_MTYJ|mrna.BV898_06087.1
ttRamVari|gene-RvY_16445-2
ttRamVari|gene-RvY_16446-1
Macrobiotus_polonicus_g4322.t1
Macrobiotus_polonicus_g11073.t1
Macrobiotus_scoticus_g1969.t1
Macrobiotus_polonicus_g4555.t1
Macrobiotus_polonicus_g4554.t1
Macrobiotus_scoticus_g5366.t1
ttPamMetr|rna-XM_055492145.1
ttPamMetr|rna-XM_055498107.1
ttPamMetr|rna-XM_055498108.1
ttPamMetr|rna-XM_055498144.1
ttRamVari|gene-RvY_16447
ttPamMetr|rna-XM_055495705.1
Macrobiotus_polonicus_g11989.t1
Macrobiotus_scoticus_g5322.t1
Macrobiotus_scoticus_g4711.t1
Macrobiotus_scoticus_g8109.t1
Macrobiotus_polonicus_g7064.t1
Macrobiotus_scoticus_g5321.t1
Macrobiotus_polonicus_g8171.t1
Macrobiotus_scoticus_g6563.t1
ttHypExem|rna-gnl|WGS_MTYJ|mrna.BV898_04248.1
ttHypHenn|GWHDUDB00000001_exon1_exon2_exon3_exon4_2dom
ttHypHenn|H.Henanensis.Chr1.1762.mRNA
ttHypExem|rna-gnl|WGS_MTYJ|mrna.BV898_18110.1
ttHypExem|rna-gnl|WGS_MTYJ|mrna.BV898_19139.1
ttHypHenn|GWHDUDB00000003_exon17_exon18_exon11_exon15_exon10_exon12_exon13_exon16_exon9_4dom
ttHypHenn|H.Henanensis.Chr3.1120.mRNA
Milnesium_simonae_g12606.t1
Milnesium_variefidum_g9344.t1
Milnesium_tardigradum_g1005.t1
Milnesium_eurystomum_g3205.t1
Milnesium_gagei_g11792.t1
Milnesium_emersoni_g11317.t1
Milnesium_variefidum_g9345.t2
Milnesium_tardigradum_g1004.t2
Milnesium_eurystomum_g3206.t1
Milnesium_gagei_g11793.t1
Milnesium_emersoni_g11318.t1
Milnesium_gagei_g11803.t1
Milnesium_emersoni_g11327.t1
Milnesium_gagei_g11804.t1
Milnesium_emersoni_g11328.t1
Milnesium_gagei_g11805.t1
Milnesium_emersoni_g11338.t1
Milnesium_emersoni_g11329.t1
Milnesium_emersoni_g11339.t1
Milnesium_variefidum_g1374.t1
Milnesium_eurystomum_g3217.t1
Milnesium_eurystomum_g3218.t1
Milnesium_simonae_g12615.t1
Milnesium_eurystomum_g3215.t1
Milnesium_eurystomum_g3216.t1
Milnesium_variefidum_g9353.t1
Milnesium_tardigradum_g995.t1.2.681a42c6
Milnesium_simonae_g12636.t1
Milnesium_gagei_g11807.t1
Milnesium_emersoni_g11341.t1
Milnesium_simonae_g12635.t1.2.681a46f5
Milnesium_variefidum_g9357.t1
Milnesium_tardigradum_g992.t1
GSTREF|Pi|A0A6I8PW20|Xenopus_tropicalis_Western_clawed_frog|LOC100490385
GSTREF|Pi|Q50LC6|Danio_rerio_Zebrafish|gstp1.1
GSTREF|Pi|P19157|Mus_musculus|Gstp1
GSTREF|Pi|P09211|Homo_sapiens|GSTP1
GSTREF|Pi|P04906|Rattus_norvegicus|Gstp1
GSTREF|Alpha|O15217|Homo_sapiens|GSTA4
GSTREF|Alpha|P26697|Gallus_gallus|NA
GSTREF|Alpha|A0AB32TN34|Danio_rerio_Zebrafish|LOC137487349
GSTREF|Alpha|P30115|Mus_musculus|Gsta3
GSTREF|Alpha|P04904|Rattus_norvegicus|Gsta3
GSTREF|Theta|A0A1S4FIB3|Aedes_aegypti_Yellowfever_mosquito|5569853
GSTREF|Epsilon|Q7JYX0|Drosophila_melanogaster|GstE14
GSTREF|Theta|P46430|Manduca_sexta_Tobacco_hawkmoth|GST1
GSTREF|Theta|Q93112|Anopheles_gambiae|GstD1
GSTREF|Delta|Q9VG94|Drosophila_melanogaster|GstD6
GSTREF|Delta|Q9VG98|Drosophila_melanogaster|GstD2
GSTREF|Delta|Q9VG95|Drosophila_melanogaster|GstD5
GSTREF|Delta|Q9VG96|Drosophila_melanogaster|GstD4
GSTREF|Theta|A0A8R2HQB5|Bombyx_mori|100141443
GSTREF|Theta|Q9VRA4|Drosophila_melanogaster|GstT3
Milnesium_eurystomum_g12249.t1
Milnesium_variefidum_g10251.t1
Milnesium_tardigradum_g2532.t1
Milnesium_simonae_g1741.t1
Milnesium_gagei_g4007.t1
Milnesium_emersoni_g1827.t1
ttRamVari|gene-RvY_12586
ttHypExem|rna-gnl|WGS_MTYJ|mrna.BV898_01074.1
ttHypHenn|H.Henanensis.Chr6.623.mRNA
ttPamMetr|rna-XM_055472005.1
Macrobiotus_polonicus_g16273.t1
Macrobiotus_polonicus_g5244.t1
Macrobiotus_scoticus_g9723.t1
Macrobiotus_scoticus_g16656.t1
Echiniscus_meridionalis_g2040.t1
Barbaria_jenningsi_g2063.t1
Echiniscus_quadrispinosus_g14359.t1
ttRamVari|BDGG01000014.1_exon1_2dom
ttHypExem|rna-gnl|WGS_MTYJ|mrna.BV898_03277.1
ttHypHenn|H.Henanensis.Chr3.2432.mRNA
ttPamMetr|rna-XM_055488139.1
ttPamMetr|rna-XM_055488148.1
Macrobiotus_scoticus_g6393.t1
Macrobiotus_polonicus_g15646.t1
Macrobiotus_polonicus_g19367.t1
Macrobiotus_polonicus_g4144.t1
Macrobiotus_scoticus_g6383.t1
ttPamMetr|rna-XM_055488206.1
ttPamMetr|NW_026570228.1_exon1_exon2_2dom
ttPamMetr|rna-XM_055488201.1
ttPamMetr|rna-XM_055488202.1
Macrobiotus_polonicus_g4151.t1
Macrobiotus_scoticus_g6382.t1
Macrobiotus_scoticus_g6672.t1
ttRamVari|gene-RvY_16357
ttHypExem|rna-gnl|WGS_MTYJ|mrna.BV898_06962.1
ttHypHenn|H.Henanensis.Chr4.1308.mRNA
ttHypExem|rna-gnl|WGS_MTYJ|mrna.BV898_03278.1
ttHypHenn|H.Henanensis.Chr3.2431.mRNA
Milnesium_simonae_g4859.t1
Milnesium_gagei_g2873.t1
Milnesium_tardigradum_g7425.t1
ttRamVari|gene-RvY_16062-1
ttHypExem|rna-gnl|WGS_MTYJ|mrna.BV898_03011.1
ttHypHenn|H.Henanensis.Chr1.823.mRNA
ttPamMetr|NW_026570270.1_exon1_2dom
Macrobiotus_polonicus_g12178.t1
Macrobiotus_scoticus_g6369.t1
ttPamMetr|rna-XM_055488024.1
Macrobiotus_polonicus_g12179.t1
Macrobiotus_scoticus_g6368.t1
Milnesium_gagei_g8297.t1
Milnesium_emersoni_g12238.t1
Milnesium_eurystomum_g6590.t1
Milnesium_simonae_g3991.t1
Milnesium_variefidum_g114.t1
Milnesium_tardigradum_g10283.t1
GSTREF|Zeta|Q18938|Caenorhabditis_elegans|gst-42
GSTREF|Zeta|F5HKG3|Anopheles_gambiae|1273066
GSTREF|Zeta|A5HSJ9|Bombyx_mori|NA
ttHypExem|rna-gnl|WGS_MTYJ|mrna.BV898_03279.1
ttRamVari|gene-RvY_16352
ttRamVari|gene-RvY_16353
ttPamMetr|rna-XM_055488203.1
Macrobiotus_polonicus_g14889.t1
Macrobiotus_scoticus_g4724.t1
Barbaria_jenningsi_g14677.t1
Barbaria_jenningsi_g14676.t1
Barbaria_jenningsi_g17375.t1
Echiniscus_quadrispinosus_g13284.t1
Echiniscus_quadrispinosus_g9547.t1
Echiniscus_meridionalis_g14983.t1
Echiniscus_dentatus_g6180.t1
Echiniscus_draconis_g6814.t1
Macrobiotus_polonicus_g11329.t1
Macrobiotus_polonicus_g11331.t1
ttHypExem|rna-gnl|WGS_MTYJ|mrna.BV898_15066.1
ttHypHenn|H.Henanensis.Chr6.247.mRNA
ttHypHenn|GWHDUDB00000004_exon3_exon1_exon2_exon7_2dom
ttHypHenn|H.Henanensis.Chr4.2284.mRNA
ttRamVari|gene-RvY_13901
ttPamMetr|rna-XM_055472145.1
Macrobiotus_polonicus_g11493.t2
Macrobiotus_scoticus_g8752.t1
Macrobiotus_polonicus_g13376.t1
Macrobiotus_scoticus_g3869.t1
ttPamMetr|rna-XM_055477940.1
ttRamVari|gene-RvY_06303
Milnesium_gagei_g3548.t1
Milnesium_emersoni_ptg000110l_1_exon1_exon2
Milnesium_simonae_g5190.t1
Milnesium_variefidum_g691.t1
Milnesium_tardigradum_g11988.t1
Milnesium_gagei_g3547.t1
Milnesium_emersoni_g10824.t1
Milnesium_simonae_g5189.t1
Milnesium_eurystomum_g11586.t2
Milnesium_variefidum_g692.t1
Milnesium_tardigradum_g11987.t1
Macrobiotus_scoticus_g3867.t1
ttPamMetr|rna-XM_055477735.1
ttRamVari|gene-RvY_06291
ttHypExem|rna-gnl|WGS_MTYJ|mrna.BV898_00527.1
ttHypHenn|H.Henanensis.Chr4.2231.mRNA
ttHypExem|rna-gnl|WGS_MTYJ|mrna.BV898_00528.1
ttHypHenn|H.Henanensis.Chr4.2232.mRNA
GSTREF|Omega|Q86D85|Anopheles_gambiae|GSTo1
GSTREF|Omega|Q1HPV9|Bombyx_mori|NA
GSTREF|Omega|P34345|Caenorhabditis_elegans|gsto-1
Echiniscus_dentatus_g12077.t1
Echiniscus_dentatus_g13132.t1
Echiniscus_draconis_g17145.t1
Echiniscus_draconis_g20942.t1
Echiniscus_meridionalis_g7446.t1
Echiniscus_quadrispinosus_g15370.t1
Echiniscus_quadrispinosus_g17225.t1
Barbaria_jenningsi_g9686.t1
Echiniscus_quadrispinosus_g16843.t1
Echiniscus_quadrispinosus_g6275.t1
ttPamMetr|rna-XM_055479806.1
ttPamMetr|rna-XM_055500165.1
ttPamMetr|rna-XM_055479856.1
ttPamMetr|rna-XM_055500500.1
Macrobiotus_polonicus_g20055.t1
Macrobiotus_polonicus_g3557.t1
ttPamMetr|rna-XM_055479807.1
ttPamMetr|rna-XM_055479824.1
ttRamVari|gene-RvY_06283
ttRamVari|gene-RvY_04766
ttRamVari|gene-RvY_04767
ttHypExem|rna-gnl|WGS_MTYJ|mrna.BV898_00483.1
ttHypHenn|H.Henanensis.Chr4.2181.mRNA
ttHypHenn|H.Henanensis.Chr4.703.mRNA
Macrobiotus_scoticus_g7673.t1
Macrobiotus_polonicus_g3572.t2
Macrobiotus_scoticus_g3828.t1
Macrobiotus_scoticus_g3825.t1
Macrobiotus_polonicus_g18112.t1
Macrobiotus_polonicus_g20056.t1_split1
Macrobiotus_polonicus_g20056.t1_split2
Macrobiotus_polonicus_g3556.t1
Macrobiotus_polonicus_g19932.t1
Macrobiotus_polonicus_g19933.t1
ttHypExem|rna-gnl|WGS_MTYJ|mrna.BV898_02906.1
ttHypHenn|H.Henanensis.Chr4.1140.mRNA
ttHypExem|rna-gnl|WGS_MTYJ|mrna.BV898_02946.1
ttHypHenn|H.Henanensis.Chr4.1165.mRNA
Milnesium_gagei_g7873.t1.1.681a4688
Milnesium_emersoni_g12525.t1
Milnesium_gagei_g8772.t1.2.681a46a9
Milnesium_emersoni_g12526.t1
Milnesium_simonae_g3398.t2
Milnesium_eurystomum_g7369.t1
Milnesium_eurystomum_g7370.t1
Milnesium_variefidum_g5044.t1
Milnesium_tardigradum_g11569.t1
Milnesium_eurystomum_g14298.t1
Milnesium_eurystomum_g14302.t1
Milnesium_gagei_g4813.t1
Milnesium_tardigradum_g5650.t1
Milnesium_tardigradum_g10876.t1
Milnesium_tardigradum_g13883.t1
Milnesium_variefidum_g14407.t1
Milnesium_variefidum_g802.t1
Milnesium_simonae_g10607.t1
Milnesium_gagei_g5906.t1
Milnesium_emersoni_g12012.t1
Milnesium_emersoni_g4683.t1
Milnesium_eurystomum_g9880.t1
Milnesium_eurystomum_ptg000026l_1_exon4_exon2_exon1_exon3_2dom
Milnesium_variefidum_g7809.t1
Milnesium_tardigradum_g4143.t1
GSTREF|Sigma|P41043|Drosophila_melanogaster|GstS1
GSTREF|Sigma|Q5CCJ4|Bombyx_mori|GST
GSTREF|Sigma|P46429|Manduca_sexta_Tobacco_hawkmoth|GST2
Macrobiotus_polonicus_g12397.t1
Macrobiotus_scoticus_g4594.t1
Macrobiotus_scoticus_g4590.t1
Macrobiotus_scoticus_g4593.t1
Macrobiotus_scoticus_g4591.t1
Macrobiotus_scoticus_g4592.t1
ttHypHenn|H.Henanensis.Chr2.2365.mRNA
ttHypHenn|H.Henanensis.Chr2.2538.mRNA
ttHypExem|rna-gnl|WGS_MTYJ|mrna.BV898_19082.1
ttHypExem|rna-gnl|WGS_MTYJ|mrna.BV898_15785.1
ttHypExem|rna-gnl|WGS_MTYJ|mrna.BV898_19080.1
Macrobiotus_polonicus_g21735.t1_split2
Macrobiotus_scoticus_g11504.t1
ttPamMetr|rna-XM_055490051.1
Macrobiotus_polonicus_g12398.t1
Macrobiotus_scoticus_g4595.t1
ttPamMetr|rna-XM_055490048.1
ttPamMetr|rna-XM_055490041.1
ttPamMetr|rna-XM_055490046.1
ttPamMetr|rna-XM_055489981.1
Macrobiotus_scoticus_g11505.t1
Macrobiotus_polonicus_g21728.t2
Macrobiotus_polonicus_g21735.t1_split1
Macrobiotus_polonicus_g21736.t1
Macrobiotus_polonicus_g3323.t1
Macrobiotus_polonicus_g18074.t2
Macrobiotus_scoticus_g17189.t1
Macrobiotus_polonicus_g23544.t1
Macrobiotus_scoticus_g14785.t1
Macrobiotus_scoticus_g2051.t1
Macrobiotus_scoticus_g3158.t1
Macrobiotus_polonicus_g21095.t1
Macrobiotus_polonicus_g23556.t1
Macrobiotus_polonicus_g12385.t1
Macrobiotus_polonicus_g23478.t1
Macrobiotus_polonicus_g12386.t1
Macrobiotus_polonicus_g23479.t1
Macrobiotus_polonicus_g21093.t1
Macrobiotus_polonicus_g23558.t1
Macrobiotus_polonicus_g21092.t2_split2
Macrobiotus_polonicus_g21092.t2_split1
Macrobiotus_polonicus_g23559.t1
ttRamVari|gene-RvY_00525
ttHypExem|rna-gnl|WGS_MTYJ|mrna.BV898_13218.1
ttHypHenn|H.Henanensis.Chr1.1092.mRNA
Macrobiotus_scoticus_g12721.t1
Macrobiotus_polonicus_g22013.t1
ttPamMetr|rna-XM_055480975.1
Milnesium_emersoni_g6161.t1
Milnesium_simonae_g5711.t1
Milnesium_gagei_g3172.t1.3.681a4804
Milnesium_eurystomum_g11459.t1
Milnesium_variefidum_g3479.t1
Milnesium_tardigradum_g6871.t1
ttRamVari|gene-RvY_15018
ttHypExem|rna-gnl|WGS_MTYJ|mrna.BV898_13219.1
ttHypHenn|H.Henanensis.Chr1.1093.mRNA
ttPamMetr|rna-XM_055480976.1
Macrobiotus_polonicus_g22014.t1
Macrobiotus_scoticus_g12722.t1
Milnesium_simonae_g5712.t1
Milnesium_eurystomum_g11458.t2
Milnesium_variefidum_g3478.t1
Milnesium_tardigradum_g6870.t1
Milnesium_gagei_g3174.t1
Milnesium_emersoni_g6160.t1
ttRamVari|gene-RvY_13928
ttHypExem|rna-gnl|WGS_MTYJ|mrna.BV898_00828.2
ttHypHenn|H.Henanensis.Chr6.422.mRNA
Macrobiotus_polonicus_g3439.t1
Macrobiotus_polonicus_g332.t2
Macrobiotus_scoticus_g8735.t1
Macrobiotus_polonicus_g16944.t1
ttPamMetr|rna-XM_055494245.1
ttRamVari|gene-RvY_02111
ttHypExem|rna-gnl|WGS_MTYJ|mrna.BV898_13528.1
ttHypHenn|H.Henanensis.Chr1.546.mRNA
Milnesium_emersoni_g6159.t1
Milnesium_gagei_g3175.t1
Milnesium_eurystomum_g11457.t1
Milnesium_simonae_g5713.t1
Milnesium_variefidum_g3477.t1
Milnesium_tardigradum_g6869.t1
Macrobiotus_polonicus_g21727.t1
ttPamMetr|rna-XM_055489909.1
ttHypExem|rna-gnl|WGS_MTYJ|mrna.BV898_16729.1
ttHypHenn|H.Henanensis.Chr1.817.mRNA
ttRamVari|BDGG01000001.1_exon1_exon2
ttRamVari|gene-RvY_08683
Milnesium_eurystomum_g13852.t1
Milnesium_variefidum_g12028.t1
Milnesium_tardigradum_g4645.t1
Milnesium_gagei_g11165.t1
Milnesium_emersoni_g5410.t1
Milnesium_simonae_g8059.t1
Milnesium_eurystomum_g10137.t1
Milnesium_gagei_g5968.t1
Milnesium_emersoni_g269.t1
Milnesium_simonae_g10067.t1
Milnesium_eurystomum_g10139.t1
Milnesium_variefidum_g9740.t1
Milnesium_tardigradum_g9176.t1
Milnesium_eurystomum_g7879.t1
Milnesium_simonae_g7844.t1
Milnesium_eurystomum_g1689.t1
Milnesium_variefidum_g10497.t1
Milnesium_tardigradum_g223.t1
Milnesium_simonae_g12793.t1
Milnesium_gagei_g9802.t1
Milnesium_emersoni_g2454.t1
Milnesium_emersoni_g12668.t2
Milnesium_gagei_g9753.t1
Milnesium_eurystomum_g7881.t1
Milnesium_simonae_g7843.t1
Milnesium_variefidum_g2995.t1
Milnesium_tardigradum_g4406.t1
Milnesium_variefidum_g2997.t1
Milnesium_variefidum_g2998.t1
Milnesium_variefidum_g2996.t1
Milnesium_eurystomum_g7884.t1
Milnesium_simonae_g7842.t1
Milnesium_gagei_g12932.t1.1.681a4780
Milnesium_emersoni_g10712.t1
Milnesium_variefidum_g13298.t1
Milnesium_tardigradum_g8171.t1
Milnesium_simonae_g2704.t1
Milnesium_eurystomum_g1989.t1
Milnesium_eurystomum_g1992.t1
ttPamMetr|rna-XM_055473810.1
GSTREF|Sigma|Q09596|Caenorhabditis_elegans|gst-5
ttHypExem|rna-gnl|WGS_MTYJ|mrna.BV898_00181.1
ttHypHenn|H.Henanensis.Chr4.161.mRNA
Macrobiotus_polonicus_g15891.t1
ttPamMetr|rna-XM_055479425.1
ttPamMetr|rna-XM_055485462.1
Macrobiotus_polonicus_g2189.t1
ttPamMetr|rna-XM_055485437.1
ttRamVari|gene-RvY_04327
ttRamVari|gene-RvY_08287-1
ttRamVari|gene-RvY_08289
ttRamVari|gene-RvY_10040
ttRamVari|gene-RvY_10041-1
ttRamVari|BDGG01000015.1_exon1_exon2_2dom
ttRamVari|gene-RvY_08362
ttRamVari|gene-RvY_17337
ttRamVari|gene-RvY_17338
ttRamVari|gene-RvY_10057
ttRamVari|gene-RvY_10347
ttRamVari|gene-RvY_10348-1
ttRamVari|gene-RvY_10348-2
ttPamMetr|rna-XM_055482421.1
ttPamMetr|rna-XM_055472769.1
ttPamMetr|rna-XM_055484854.1
Macrobiotus_polonicus_g6660.t1
Macrobiotus_scoticus_g5645.t1
Macrobiotus_scoticus_g5053.t1
Macrobiotus_scoticus_g5644.t1
ttHypExem|rna-gnl|WGS_MTYJ|mrna.BV898_12584.1
ttHypHenn|H.Henanensis.Chr3.1671.mRNA
ttPamMetr|rna-XM_055472770.1
Macrobiotus_polonicus_g6655.t1
Macrobiotus_scoticus_g5641.t1
Macrobiotus_polonicus_g12406.t1
Macrobiotus_polonicus_g6656.t1
Macrobiotus_scoticus_g5052.t1
Macrobiotus_scoticus_g5643.t1
ttRamVari|gene-RvY_10056
ttHypExem|rna-gnl|WGS_MTYJ|mrna.BV898_12585.1
ttHypHenn|H.Henanensis.Chr3.1669.mRNA
ttHypHenn|H.Henanensis.Chr3.1670.mRNA
ttHypExem|rna-gnl|WGS_MTYJ|mrna.BV898_14987.1
ttHypHenn|H.Henanensis.Chr3.180.mRNA
ttHypHenn|H.Henanensis.Chr3.152.mRNA
ttHypExem|rna-gnl|WGS_MTYJ|mrna.BV898_15644.1
ttHypExem|rna-gnl|WGS_MTYJ|mrna.BV898_16433.1
ttHypExem|rna-gnl|WGS_MTYJ|mrna.BV898_16432.1
ttHypHenn|H.Henanensis.Chr3.96.mRNA
Milnesium_emersoni_g9492.t1
Milnesium_gagei_g7585.t1
Milnesium_eurystomum_g10994.t2
Milnesium_simonae_g8283.t1
Milnesium_variefidum_g2938.t1
Milnesium_tardigradum_g4463.t1
ttPamMetr|rna-XM_055478409.1
ttRamVari|gene-RvY_00932
ttRamVari|gene-RvY_00931
ttRamVari|gene-RvY_00933
ttHypExem|rna-gnl|WGS_MTYJ|mrna.BV898_15740.1
ttHypHenn|H.Henanensis.Chr1.1806.mRNA
ttHypExem|rna-gnl|WGS_MTYJ|mrna.BV898_04445.1
ttHypExem|rna-gnl|WGS_MTYJ|mrna.BV898_10304.1
ttHypExem|rna-gnl|WGS_MTYJ|mrna.BV898_10244.1
ttPamMetr|rna-XM_055485731.1
Macrobiotus_polonicus_g3486.t1
Macrobiotus_scoticus_g478.t1.1.681a3623
ttHypExem|rna-gnl|WGS_MTYJ|mrna.BV898_08927.1
ttHypHenn|H.Henanensis.Chr1.1099.mRNA
ttHypExem|rna-gnl|WGS_MTYJ|mrna.BV898_03504.1
ttHypHenn|H.Henanensis.Chr2.205.mRNA
ttHypExem|rna-gnl|WGS_MTYJ|mrna.BV898_03499.1
ttHypHenn|H.Henanensis.Chr2.208.mRNA
ttHypExem|rna-gnl|WGS_MTYJ|mrna.BV898_04405.1
ttHypExem|rna-gnl|WGS_MTYJ|mrna.BV898_03501.1
ttHypExem|rna-gnl|WGS_MTYJ|mrna.BV898_03502.1
ttHypHenn|H.Henanensis.Chr4.1957.mRNA
ttHypExem|rna-gnl|WGS_MTYJ|mrna.BV898_03500.1
ttHypHenn|H.Henanensis.Chr2.207.mRNA
ttHypHenn|H.Henanensis.Chr2.206.mRNA
ttHypExem|rna-gnl|WGS_MTYJ|mrna.BV898_14638.1
ttHypHenn|H.Henanensis.Chr3.755.mRNA
Milnesium_simonae_g9088.t1
Milnesium_gagei_g8047.t1
Milnesium_emersoni_g7812.t1
Milnesium_eurystomum_g1188.t1
Milnesium_eurystomum_g1204.t1
Milnesium_variefidum_g1710.t1
Milnesium_tardigradum_g12424.t1
Milnesium_gagei_g8012.t1
Milnesium_emersoni_g7752.t1
Milnesium_gagei_g8013.t1
Milnesium_emersoni_g7751.t1
Milnesium_gagei_ptg000026l_1_exon2_exon4_exon3
Milnesium_emersoni_g7753.t1
Milnesium_eurystomum_g1187.t1
Milnesium_simonae_g9690.t1
Milnesium_tardigradum_STRG.9034.1.p1
Milnesium_variefidum_g1390.t1
Milnesium_tardigradum_STRG.9032.1.p2
Milnesium_simonae_g9086.t1
Milnesium_simonae_g13331.t1
Milnesium_simonae_g9900.t1
Milnesium_simonae_g9901.t1
Milnesium_simonae_g9928.t1
Milnesium_simonae_g9087.t1
Milnesium_simonae_g9082.t1
Milnesium_simonae_g9085.t1
Milnesium_emersoni_g7813.t1
Milnesium_gagei_g8044.t1
Milnesium_gagei_g8045.t1.1.681a46f2
Milnesium_gagei_g8046.t1.1.681a46f3
Milnesium_eurystomum_g2557.t1
Milnesium_variefidum_g1709.t1
Milnesium_tardigradum_g12423.t1
Milnesium_eurystomum_g1206.t1
Milnesium_variefidum_g1708.t1
Milnesium_tardigradum_g12422.t1.1.681a4271
Milnesium_variefidum_g4393.t1
Milnesium_variefidum_g12946.t1
Milnesium_variefidum_g4394.t1
ttHypExem|rna-gnl|WGS_MTYJ|mrna.BV898_01483.1
ttHypHenn|GWHDUDB00000005_exon1_exon3_2dom
ttHypExem|rna-gnl|WGS_MTYJ|mrna.BV898_12193.1
ttHypHenn|H.Henanensis.Chr3.187.mRNA_split1
ttHypHenn|H.Henanensis.Chr3.187.mRNA_split2
ttHypHenn|H.Henanensis.Chr3.1668.mRNA
ttHypExem|rna-gnl|WGS_MTYJ|mrna.BV898_00987.1
ttHypHenn|H.Henanensis.Chr6.557.mRNA
ttHypExem|rna-gnl|WGS_MTYJ|mrna.BV898_12192.1
ttHypHenn|GWHDUDB00000003_exon2_exon21_exon1_exon20_exon6_exon22_exon5_exon3_exon7_8dom
ttHypExem|rna-gnl|WGS_MTYJ|mrna.BV898_12191.1
ttHypExem|rna-gnl|WGS_MTYJ|mrna.BV898_12189.1
ttHypExem|rna-gnl|WGS_MTYJ|mrna.BV898_12190.1
Barbaria_jenningsi_g2748.t1
Echiniscus_draconis_g12901.t1
Echiniscus_quadrispinosus_g15476.t1
Echiniscus_meridionalis_g11633.t1
Echiniscus_dentatus_g11502.t2
Echiniscus_dentatus_g15762.t1
Echiniscus_draconis_g5654.t1
Echiniscus_meridionalis_g5646.t1
Echiniscus_quadrispinosus_g1483.t1
Barbaria_jenningsi_g1645.t1
Echiniscus_dentatus_g13761.t1
Echiniscus_dentatus_g13973.t1
Barbaria_jenningsi_g7275.t1
Echiniscus_dentatus_g5761.t1
Echiniscus_draconis_g4097.t1
Barbaria_jenningsi_g10649.t1
Barbaria_jenningsi_g5033.t1
Barbaria_jenningsi_g5369.t1
Barbaria_jenningsi_g741.t1
Echiniscus_quadrispinosus_g14271.t1
Echiniscus_draconis_g20492.t1
Echiniscus_meridionalis_g338.t1
Echiniscus_quadrispinosus_g16042.t1
Echiniscus_meridionalis_g8247.t1
Echiniscus_dentatus_g16417.t1
Echiniscus_draconis_ptg001565l_1_exon1_exon2_2dom
Barbaria_jenningsi_g13210.t1
Echiniscus_dentatus_g1759.t1
Echiniscus_dentatus_g14435.t1
Echiniscus_draconis_g8161.t1
Echiniscus_quadrispinosus_g4662.t1
Echiniscus_meridionalis_g3659.t1
Echiniscus_meridionalis_g9969.t1
Echiniscus_meridionalis_g5772.t1
Echiniscus_meridionalis_g5774.t1
Echiniscus_quadrispinosus_g4663.t1
Echiniscus_quadrispinosus_g4664.t1
Echiniscus_quadrispinosus_g4660.t1
Echiniscus_quadrispinosus_g4661.t1
Echiniscus_quadrispinosus_g2431.t1
Echiniscus_quadrispinosus_g2430.t1
Barbaria_jenningsi_g13209.t1
Echiniscus_draconis_g12434.t1
Echiniscus_meridionalis_g13997.t1
Echiniscus_meridionalis_g3658.t1
Echiniscus_dentatus_g1760.t1
Echiniscus_draconis_g5975.t1
Barbaria_jenningsi_g15263.t1
Barbaria_jenningsi_g14488.t1
Barbaria_jenningsi_g15262.t1
Echiniscus_quadrispinosus_g13122.t1
Echiniscus_dentatus_g15689.t1
Echiniscus_meridionalis_g12170.t1
Barbaria_jenningsi_g3966.t2
Echiniscus_quadrispinosus_g19.t1
Echiniscus_dentatus_g7263.t1
Echiniscus_meridionalis_g9254.t1
Barbaria_jenningsi_g11497.t1
Echiniscus_dentatus_g525.t1
Echiniscus_draconis_g5969.t1
Echiniscus_meridionalis_g10716.t1
Barbaria_jenningsi_g11786.t1
Barbaria_jenningsi_g8623.t1
Barbaria_jenningsi_g8625.t1
Echiniscus_quadrispinosus_g2400.t1
Echiniscus_quadrispinosus_g2401.t1
Echiniscus_draconis_g17278.t1
Echiniscus_draconis_g20482.t1
Echiniscus_meridionalis_g651.t1
Echiniscus_dentatus_g7412.t1
Echiniscus_dentatus_g12227.t1
Echiniscus_dentatus_g15174.t1
Barbaria_jenningsi_g14237.t1
Barbaria_jenningsi_g13091.t1
Echiniscus_quadrispinosus_g3972.t1
Echiniscus_quadrispinosus_g10673.t1
Echiniscus_quadrispinosus_g11633.t1.1.681a3469
Echiniscus_quadrispinosus_g16160.t1
Echiniscus_dentatus_g13284.t1
Echiniscus_meridionalis_g4291.t1
Echiniscus_meridionalis_g4292.t1
Echiniscus_meridionalis_g11278.t1
Echiniscus_meridionalis_g1703.t1
Echiniscus_dentatus_g142.t2
Echiniscus_dentatus_g7570.t1
Echiniscus_draconis_g6391.t1
Echiniscus_draconis_g10194.t1
Echiniscus_draconis_g10621.t1
Echiniscus_draconis_g2831.t1
Echiniscus_dentatus_g7402.t2
Barbaria_jenningsi_g2156.t1
Echiniscus_quadrispinosus_g16035.t1
Barbaria_jenningsi_g2163.t1
Barbaria_jenningsi_g9729.t1
Echiniscus_quadrispinosus_g15708.t1
Echiniscus_meridionalis_g8587.t1
Echiniscus_dentatus_g14234.t1
Echiniscus_draconis_g8817.t1
90 47 99 99 100 70 100 57 87 71 100 79 99 43 27 90 65 50 70 100 59 91 73 42 100 3 7 65 63 100 66 100 100 100 97 62 100 94 62 56 96 100 100 100 100 73 100 94 80 70 84 61 95 63 96 100 85 100 92 56 63 100 70 96 83 100 42 100 97 100 76 66 100 100 100 100 100 62 76 48 31 100 94 38 100 99 83 86 100 73 92 83 41 99 33 62 31 12 86 72 99 42 75 100 100 100 99
99 100 99 70 100 22 23 98 94 100 77 35 100 97 100 64 79 100 55 100 100 100 85 75 76 100 64 100 64 94 41 99 100 99 73 98 71 100 100 74 88 97 100 91 96 100 50 100 99 49 99 100 43 72 100 83 61
100 65 100 61 82 71 100 100 98 99 93 100 98 77 80 100 93 56 97 62 100 79 86 44 97 97 30 94 98 99 95 94 100 100 100 52 66 95 100 83 94 97 100 65 71 80 23 65 99 33 100 72 99 100 56 100 100 99 100 71 86 100 100 100 48 39 100 91 76 100 100 90 96 69 100 98 46 29 100 50 99 100 100 60 100 59 84 100 100 74 60 85 86 81 100 44 80 84 64 100 34 59 36 41 100 100 100 100 100 100 95 84 81 87 70 100 99 97 68 100 100 100 65 100 100 100 70 97 99 91 100 86 80 98 51
100 100 100 100 54 52 26 98 78 100 70 100 46 100 68 85 100 95 77 100 32 100 69 93 99 79 89 23 95 86 100 63 99 98 100 100 100 93 100 99 58 100 64 100 63 67 93 100 94 25 71 57 100 82 75 82 85 63 78 99 100 100 62 100 100 94 88 79 93 82 44 100 100 100 63 100 100 41 56 74 100 91 100 74 57 91 94 100 100 97 95 83 100 66 84 71 86 87 83 69 100 71 84 67 96 100 92 100 91 100 100 44 43 99 94 99 67 69 68 77 66 100 83 72 79 71 100 100 100 85 47 92
100 42 57 97 67 100 49 60 89 99 100 100 70 72 74 99 78 100 50 92 100 59 91 41 98 74 100 99 52 100 94 90 67 63 62 100 99 100 100 96 85 71 100 92 100 100 49 100 100 68 95 48 32 97 88 100 94 95 73 99 100 51 96 74 98 98 100 77 100 100 100 35 82 64 100 90 74 99 100 82 100 97 100 95 67 100 93 98 100 85 92 96 73 96 70 100 93 79 29 89 100 74 99 100 100 74 53 42 92 52 58 99 93 85 100 53 24 100 88 100 100 100 100 100 100 38 98 100 21 72 71 99
100 77 100 87 38 26 97 100 53 21 43 100 100 100 95 100 95 99 100 100 90 100 98 100 100 81 81 70 83 48 80 99 91 58 73 47 98 100 51 100 97 82 77 59 47 94 54 85 83 100 90 45 100 74 52 100 54 89 36 62 98 66 100 100 100 100 100 74 96 87 98 91 71 87 100 66 42 95 88 41 100 84 60 68 34 76 96 44 88 99 40 71 86 89 100 99 100 95 89
0.4

### Supplementary Figure 9

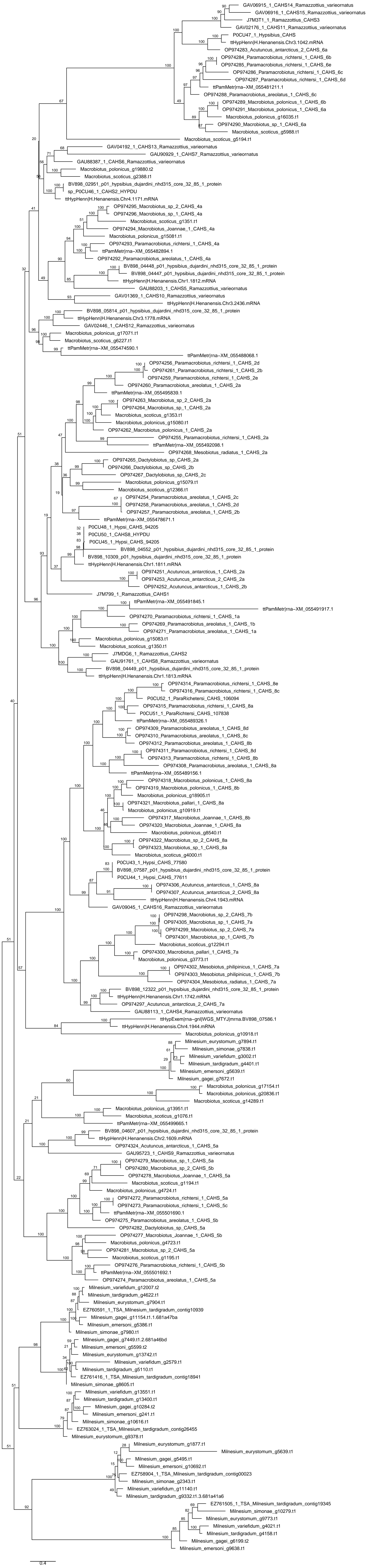

GAV06915_1_CAHS14_Ramazzottius_varieornatus
GAV06916_1_CAHS15_Ramazzottius_varieornatus
J7M3T1_1_Ramazzottius_CAHS3
GAV02176_1_CAHS11_Ramazzottius_varieornatus
P0CU47_1_Hypsibius_CAHS
ttHypHenn|H.Henanensis.Chr3.1042.mRNA
OP974283_Acutuncus_antarcticus_2_CAHS_6a
OP974284_Paramacrobiotus_richtersi_1_CAHS_6b
OP974285_Paramacrobiotus_richtersi_1_CAHS_6e
OP974286_Paramacrobiotus_richtersi_1_CAHS_6c
OP974287_Paramacrobiotus_richtersi_1_CAHS_6d
ttPamMetr|rna-XM_055481211.1
OP974288_Paramacrobiotus_areolatus_1_CAHS_6c
OP974289_Macrobiotus_polonicus_1_CAHS_6b
OP974291_Macrobiotus_polonicus_1_CAHS_6a
Macrobiotus_polonicus_g16035.t1
OP974290_Macrobiotus_sp_1_CAHS_6a
Macrobiotus_scoticus_g5988.t1
Macrobiotus_scoticus_g5194.t1
GAV04192_1_CAHS13_Ramazzottius_varieornatus
GAU90929_1_CAHS7_Ramazzottius_varieornatus
GAU88387_1_CAHS6_Ramazzottius_varieornatus
Macrobiotus_polonicus_g19880.t2
Macrobiotus_scoticus_g2388.t1
BV898_02951_p01_hypsibius_dujardini_nhd315_core_32_85_1_protein
sp_P0CU46_1_CAHS2_HYPDU
ttHypHenn|H.Henanensis.Chr4.1171.mRNA
OP974295_Macrobiotus_sp_2_CAHS_4a
OP974296_Macrobiotus_sp_1_CAHS_4a
Macrobiotus_scoticus_g1351.t1
OP974294_Macrobiotus_Joannae_1_CAHS_4a
Macrobiotus_polonicus_g15081.t1
OP974293_Paramacrobiotus_richtersi_1_CAHS_4a
ttPamMetr|rna-XM_055482894.1
OP974292_Paramacrobiotus_areolatus_1_CAHS_4a
BV898_04448_p01_hypsibius_dujardini_nhd315_core_32_85_1_protein
BV898_04447_p01_hypsibius_dujardini_nhd315_core_32_85_1_protein
ttHypHenn|H.Henanensis.Chr1.1812.mRNA
GAU88203_1_CAHS5_Ramazzottius_varieornatus
GAV01369_1_CAHS10_Ramazzottius_varieornatus
ttHypHenn|H.Henanensis.Chr3.2436.mRNA
BV898_05814_p01_hypsibius_dujardini_nhd315_core_32_85_1_protein
ttHypHenn|H.Henanensis.Chr3.1778.mRNA
GAV02446_1_CAHS12_Ramazzottius_varieornatus
Macrobiotus_polonicus_g17071.t1
Macrobiotus_scoticus_g6227.t1
ttPamMetr|rna-XM_055474590.1
ttPamMetr|rna-XM_055488068.1
OP974256_Paramacrobiotus_richtersi_1_CAHS_2d
OP974261_Paramacrobiotus_richtersi_1_CAHS_2b
OP974259_Paramacrobiotus_richtersi_1_CAHS_2e
OP974260_Paramacrobiotus_areolatus_1_CAHS_2a
ttPamMetr|rna-XM_055495839.1
OP974263_Macrobiotus_sp_2_CAHS_2a
OP974264_Macrobiotus_sp_1_CAHS_2a
Macrobiotus_scoticus_g1353.t1
Macrobiotus_polonicus_g15080.t1
OP974262_Macrobiotus_polonicus_1_CAHS_2a
OP974255_Paramacrobiotus_richtersi_1_CAHS_2a
ttPamMetr|rna-XM_055492098.1
OP974268_Mesobiotus_radiatus_1_CAHS_2a
OP974265_Dactylobiotus_sp_CAHS_2a
OP974266_Dactylobiotus_sp_CAHS_2b
OP974267_Dactylobiotus_sp_CAHS_2c
Macrobiotus_polonicus_g15079.t1
Macrobiotus_scoticus_g12366.t1
OP974254_Paramacrobiotus_areolatus_1_CAHS_2c
OP974258_Paramacrobiotus_areolatus_1_CAHS_2d
OP974257_Paramacrobiotus_areolatus_1_CAHS_2b
ttPamMetr|rna-XM_055478671.1
P0CU48_1_Hypsi_CAHS_94205
P0CU50_1_CAHS8_HYPDU
P0CU45_1_Hypsi_CAHS_94205
BV898_04552_p01_hypsibius_dujardini_nhd315_core_32_85_1_protein
BV898_10309_p01_hypsibius_dujardini_nhd315_core_32_85_1_protein
ttHypHenn|H.Henanensis.Chr1.1811.mRNA
OP974251_Acutuncus_antarcticus_1_CAHS_2a
OP974253_Acutuncus_antarcticus_2_CAHS_2a
OP974252_Acutuncus_antarcticus_1_CAHS_2b
J7M799_1_Ramazzottius_CAHS1
ttPamMetr|rna-XM_055491845.1
ttPamMetr|rna-XM_055491917.1
OP974270_Paramacrobiotus_richtersi_1_CAHS_1a
OP974269_Paramacrobiotus_areolatus_1_CAHS_1b
OP974271_Paramacrobiotus_areolatus_1_CAHS_1a
Macrobiotus_polonicus_g15083.t1
Macrobiotus_scoticus_g1350.t1
J7MDG6_1_Ramazzottius_CAHS2
GAU91761_1_CAHS8_Ramazzottius_varieornatus
BV898_04449_p01_hypsibius_dujardini_nhd315_core_32_85_1_protein
ttHypHenn|H.Henanensis.Chr1.1813.mRNA
OP974314_Paramacrobiotus_richtersi_1_CAHS_8e
OP974316_Paramacrobiotus_richtersi_1_CAHS_8c
P0CU52_1_ParaRichetersi_CAHS_106094
OP974315_Paramacrobiotus_richtersi_1_CAHS_8a
P0CU51_1_ParaRichtersi_CAHS_107838
ttPamMetr|rna-XM_055489326.1
OP974309_Paramacrobiotus_areolatus_1_CAHS_8d
OP974310_Paramacrobiotus_areolatus_1_CAHS_8c
OP974312_Paramacrobiotus_areolatus_1_CAHS_8b
OP974311_Paramacrobiotus_richtersi_1_CAHS_8d
OP974313_Paramacrobiotus_richtersi_1_CAHS_8b
OP974308_Paramacrobiotus_areolatus_1_CAHS_8a
ttPamMetr|rna-XM_055489156.1
OP974318_Macrobiotus_polonicus_1_CAHS_8a
OP974319_Macrobiotus_polonicus_1_CAHS_8b
Macrobiotus_polonicus_g18905.t1
OP974321_Macrobiotus_pallari_1_CAHS_8a
Macrobiotus_polonicus_g10919.t1
OP974317_Macrobiotus_Joannae_1_CAHS_8b
OP974320_Macrobiotus_Joannae_1_CAHS_8a
Macrobiotus_polonicus_g8540.t1
OP974322_Macrobiotus_sp_2_CAHS_8a
OP974323_Macrobiotus_sp_1_CAHS_8a
Macrobiotus_scoticus_g4000.t1
P0CU43_1_Hypsi_CAHS_77580
BV898_07587_p01_hypsibius_dujardini_nhd315_core_32_85_1_protein
P0CU44_1_Hypsi_CAHS_77611
OP974306_Acutuncus_antarcticus_1_CAHS_8a
OP974307_Acutuncus_antarcticus_2_CAHS_8a
ttHypHenn|H.Henanensis.Chr4.1943.mRNA
GAV09045_1_CAHS16_Ramazzottius_varieornatus
OP974298_Macrobiotus_sp_2_CAHS_7b
OP974305_Macrobiotus_sp_1_CAHS_7a
OP974299_Macrobiotus_sp_2_CAHS_7a
OP974301_Macrobiotus_sp_1_CAHS_7b
Macrobiotus_scoticus_g12294.t1
OP974300_Macrobiotus_pallari_1_CAHS_7a
Macrobiotus_polonicus_g3773.t1
OP974302_Mesobiotus_philipinicus_1_CAHS_7a
OP974303_Mesobiotus_philipinicus_1_CAHS_7b
OP974304_Mesobiotus_radiatus_1_CAHS_7a
BV898_12322_p01_hypsibius_dujardini_nhd315_core_32_85_1_protein
ttHypHenn|H.Henanensis.Chr1.1742.mRNA
OP974297_Acutuncus_antarcticus_2_CAHS_7a
GAU88113_1_CAHS4_Ramazzottius_varieornatus
ttHypExem|rna-gnl|WGS_MTYJ|mrna.BV898_07586.1
ttHypHenn|H.Henanensis.Chr4.1944.mRNA
Macrobiotus_polonicus_g10918.t1
Milnesium_eurystomum_g7894.t1
Milnesium_simonae_g7838.t1
Milnesium_variefidum_g3002.t1
Milnesium_tardigradum_g4401.t1
Milnesium_emersoni_g5639.t1
Milnesium_gagei_g7672.t1
Macrobiotus_polonicus_g17154.t1
Macrobiotus_polonicus_g20836.t1
Macrobiotus_scoticus_g14289.t1
Macrobiotus_polonicus_g13951.t1
Macrobiotus_scoticus_g1076.t1
ttPamMetr|rna-XM_055499665.1
BV898_04607_p01_hypsibius_dujardini_nhd315_core_32_85_1_protein
ttHypHenn|H.Henanensis.Chr2.1609.mRNA
OP974324_Acutuncus_antarcticus_1_CAHS_5a
GAU95723_1_CAHS9_Ramazzottius_varieornatus
OP974279_Macrobiotus_sp_1_CAHS_5a
OP974280_Macrobiotus_sp_2_CAHS_5b
OP974278_Macrobiotus_Joannae_1_CAHS_5a
Macrobiotus_scoticus_g1194.t1
Macrobiotus_polonicus_g4724.t1
OP974272_Paramacrobiotus_richtersi_1_CAHS_5a
OP974273_Paramacrobiotus_richtersi_1_CAHS_5c
ttPamMetr|rna-XM_055501690.1
OP974275_Paramacrobiotus_areolatus_1_CAHS_5b
OP974282_Dactylobiotus_sp_CAHS_5a
OP974277_Macrobiotus_Joannae_1_CAHS_5b
Macrobiotus_polonicus_g4723.t1
OP974281_Macrobiotus_sp_2_CAHS_5a
Macrobiotus_scoticus_g1195.t1
OP974276_Paramacrobiotus_richtersi_1_CAHS_5b
ttPamMetr|rna-XM_055501692.1
OP974274_Paramacrobiotus_areolatus_1_CAHS_5a
Milnesium_variefidum_g12007.t2
Milnesium_tardigradum_g4622.t1
Milnesium_eurystomum_g7904.t1
EZ760591_1_TSA_Milnesium_tardigradum_contig10939
Milnesium_gagei_g11154.t1.1.681a47ba
Milnesium_emersoni_g5386.t1
Milnesium_simonae_g7980.t1
Milnesium_gagei_g7449.t1.2.681a46bd
Milnesium_emersoni_g5599.t2
Milnesium_eurystomum_g13742.t1
Milnesium_variefidum_g2579.t1
Milnesium_tardigradum_g5110.t1
EZ761416_1_TSA_Milnesium_tardigradum_contig18941
Milnesium_simonae_g8605.t1
Milnesium_variefidum_g13551.t1
Milnesium_tardigradum_g13400.t1
Milnesium_gagei_g10284.t2
Milnesium_emersoni_g241.t1
Milnesium_simonae_g10616.t1
EZ763024_1_TSA_Milnesium_tardigradum_contig26455
Milnesium_eurystomum_g9378.t1
Milnesium_eurystomum_g1877.t1
Milnesium_eurystomum_g5639.t1
Milnesium_gagei_g5495.t1
Milnesium_emersoni_g10692.t1
EZ758904_1_TSA_Milnesium_tardigradum_contig00023
Milnesium_simonae_g2343.t1
Milnesium_variefidum_g11140.t1
Milnesium_tardigradum_g9332.t1.3.681a41a6
EZ761505_1_TSA_Milnesium_tardigradum_contig19345
Milnesium_simonae_g10279.t1
Milnesium_eurystomum_g9773.t1
Milnesium_variefidum_g4021.t1
Milnesium_tardigradum_g4158.t1
Milnesium_gagei_g6199.t2
Milnesium_emersoni_g9638.t1
90 90 100 100 100 100 100 96 100 96 97 97 67 100 49 100 89 87
20 68 71 56 100 56 100 100
100 41 100 51 100 94 100 100 90 100 100 85 49 32 93
100 100 96 100 98 99
100 100 100 99 100 98 100 100 100 100 47 51 99
100 38 99 36 99 19 67 100 97 19
32 38 83 98 99 93 37 100 100
96 100 100 100 100 100 100 100 100 100 100
100 100 100 100 40 100 100 100 100 100 100 100 100
100 100 100 100 100 46 100 46 100 100 100 100
83 100 87 100 91 99 100
100 100 100 51 100 100 100 100 57 100 100 100 100 99
100 84
88 61 73 29 100 60 100 100 21
100 100 21 99 100 100
100 71 69 99 22 100 100 100 100 100
100 100 98 98 100 100 100
100 88 87 100 100 100
59 21 98 34 100 62 100
51 100 87 100 87 79 100
28 51 12 100 15 75 100 49
69 82 85 100 92 85 100
0.4

### Supplementary Figure 10

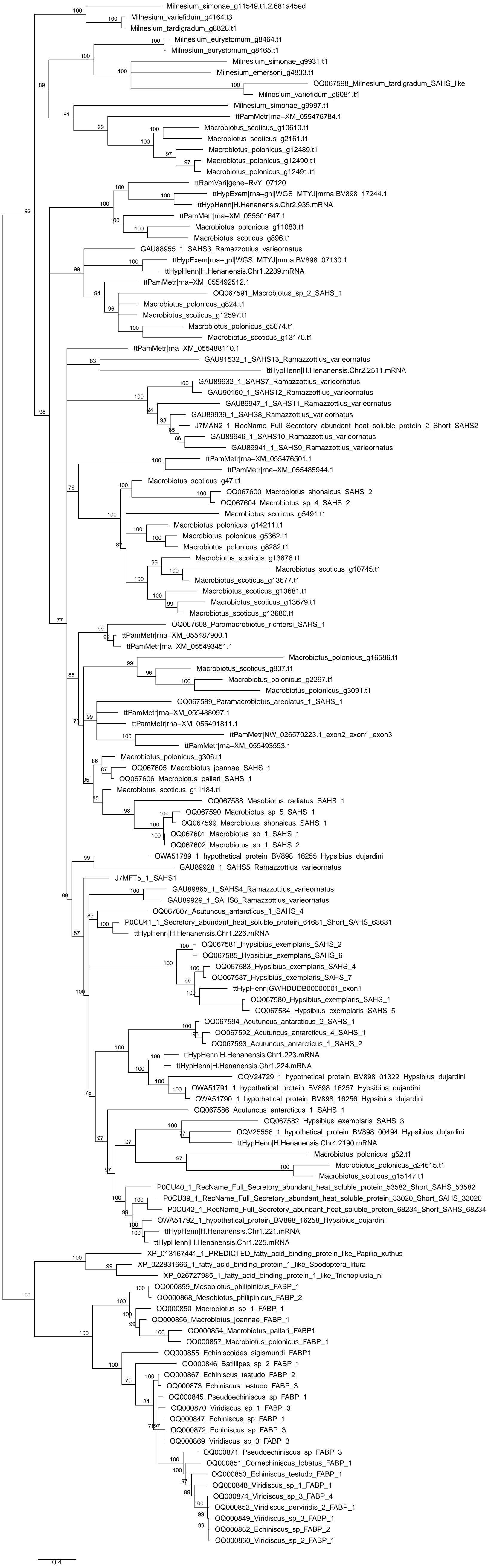

Milnesium_simonae_g11549.t1.2.681a45ed
Milnesium_variefidum_g4164.t3
Milnesium_tardigradum_g8828.t1
Milnesium_eurystomum_g8464.t1
Milnesium_eurystomum_g8465.t1
Milnesium_simonae_g9931.t1
Milnesium_emersoni_g4833.t1
OQ067598_Milnesium_tardigradum_SAHS_like
Milnesium_variefidum_g6081.t1
Milnesium_simonae_g9997.t1
ttPamMetr|rna−XM_055476784.1
Macrobiotus_scoticus_g10610.t1
Macrobiotus_scoticus_g2161.t1
Macrobiotus_polonicus_g12489.t1
Macrobiotus_polonicus_g12490.t1
Macrobiotus_polonicus_g12491.t1
ttRamVari|gene−RvY_07120
ttHypExem|rna−gnl|WGS_MTYJ|mrna.BV898_17244.1
ttHypHenn|H.Henanensis.Chr2.935.mRNA
ttPamMetr|rna−XM_055501647.1
Macrobiotus_polonicus_g11083.t1
Macrobiotus_scoticus_g896.t1
GAU88955_1_SAHS3_Ramazzottius_varieornatus
ttHypExem|rna−gnl|WGS_MTYJ|mrna.BV898_07130.1
ttHypHenn|H.Henanensis.Chr1.2239.mRNA
ttPamMetr|rna−XM_055492512.1
OQ067591_Macrobiotus_sp_2_SAHS_1
Macrobiotus_polonicus_g824.t1
Macrobiotus_scoticus_g12597.t1
Macrobiotus_polonicus_g5074.t1
Macrobiotus_scoticus_g13170.t1
ttPamMetr|rna−XM_055488110.1
GAU91532_1_SAHS13_Ramazzottius_varieornatus
ttHypHenn|H.Henanensis.Chr2.2511.mRNA
GAU89932_1_SAHS7_Ramazzottius_varieornatus
GAU90160_1_SAHS12_Ramazzottius_varieornatus
GAU89947_1_SAHS11_Ramazzottius_varieornatus
GAU89939_1_SAHS8_Ramazzottius_varieornatus
J7MAN2_1_RecName_Full_Secretory_abundant_heat_soluble_protein_2_Short_SAHS2
GAU89946_1_SAHS10_Ramazzottius_varieornatus
GAU89941_1_SAHS9_Ramazzottius_varieornatus
ttPamMetr|rna−XM_055476501.1
ttPamMetr|rna−XM_055485944.1
Macrobiotus_scoticus_g47.t1
OQ067600_Macrobiotus_shonaicus_SAHS_2
OQ067604_Macrobiotus_sp_4_SAHS_2
Macrobiotus_scoticus_g5491.t1
Macrobiotus_polonicus_g14211.t1
Macrobiotus_polonicus_g5362.t1
Macrobiotus_polonicus_g8282.t1
Macrobiotus_scoticus_g13676.t1
Macrobiotus_scoticus_g10745.t1
Macrobiotus_scoticus_g13677.t1
Macrobiotus_scoticus_g13681.t1
Macrobiotus_scoticus_g13679.t1
Macrobiotus_scoticus_g13680.t1
OQ067608_Paramacrobiotus_richtersi_SAHS_1
ttPamMetr|rna−XM_055487900.1
ttPamMetr|rna−XM_055493451.1
Macrobiotus_polonicus_g16586.t1
Macrobiotus_scoticus_g837.t1
Macrobiotus_polonicus_g2297.t1
Macrobiotus_polonicus_g3091.t1
OQ067589_Paramacrobiotus_areolatus_1_SAHS_1
ttPamMetr|rna−XM_055488097.1
ttPamMetr|rna−XM_055491811.1
ttPamMetr|NW_026570223.1_exon2_exon1_exon3
ttPamMetr|rna−XM_055493553.1
Macrobiotus_polonicus_g306.t1
OQ067605_Macrobiotus_joannae_SAHS_1
OQ067606_Macrobiotus_pallari_SAHS_1
Macrobiotus_scoticus_g11184.t1
OQ067588_Mesobiotus_radiatus_SAHS_1
OQ067590_Macrobiotus_sp_5_SAHS_1
OQ067599_Macrobiotus_shonaicus_SAHS_1
OQ067601_Macrobiotus_sp_1_SAHS_1
OQ067602_Macrobiotus_sp_1_SAHS_2
OWA51789_1_hypothetical_protein_BV898_16255_Hypsibius_dujardini
GAU89928_1_SAHS5_Ramazzottius_varieornatus
J7MFT5_1_SAHS1
GAU89865_1_SAHS4_Ramazzottius_varieornatus
GAU89929_1_SAHS6_Ramazzottius_varieornatus
OQ067607_Acutuncus_antarcticus_1_SAHS_4
P0CU41_1_Secretory_abundant_heat_soluble_protein_64681_Short_SAHS_63681
ttHypHenn|H.Henanensis.Chr1.226.mRNA
OQ067581_Hypsibius_exemplaris_SAHS_2
OQ067585_Hypsibius_exemplaris_SAHS_6
OQ067583_Hypsibius_exemplaris_SAHS_4
OQ067587_Hypsibius_exemplaris_SAHS_7
ttHypHenn|GWHDUDB00000001_exon1
OQ067580_Hypsibius_exemplaris_SAHS_1
OQ067584_Hypsibius_exemplaris_SAHS_5
OQ067594_Acutuncus_antarcticus_2_SAHS_1
OQ067592_Acutuncus_antarcticus_4_SAHS_1
OQ067593_Acutuncus_antarcticus_1_SAHS_2
ttHypHenn|H.Henanensis.Chr1.223.mRNA
ttHypHenn|H.Henanensis.Chr1.224.mRNA
OQV24729_1_hypothetical_protein_BV898_01322_Hypsibius_dujardini
OWA51791_1_hypothetical_protein_BV898_16257_Hypsibius_dujardini
OWA51790_1_hypothetical_protein_BV898_16256_Hypsibius_dujardini
OQ067586_Acutuncus_antarcticus_1_SAHS_1
OQ067582_Hypsibius_exemplaris_SAHS_3
OQV25556_1_hypothetical_protein_BV898_00494_Hypsibius_dujardini
ttHypHenn|H.Henanensis.Chr4.2190.mRNA
Macrobiotus_polonicus_g52.t1
Macrobiotus_polonicus_g24615.t1
Macrobiotus_scoticus_g15147.t1
P0CU40_1_RecName_Full_Secretory_abundant_heat_soluble_protein_53582_Short_SAHS_53582
P0CU39_1_RecName_Full_Secretory_abundant_heat_soluble_protein_33020_Short_SAHS_33020
P0CU42_1_RecName_Full_Secretory_abundant_heat_soluble_protein_68234_Short_SAHS_68234
OWA51792_1_hypothetical_protein_BV898_16258_Hypsibius_dujardini
ttHypHenn|H.Henanensis.Chr1.221.mRNA
ttHypHenn|H.Henanensis.Chr1.225.mRNA
XP_013167441_1_PREDICTED_fatty_acid_binding_protein_like_Papilio_xuthus
XP_022831666_1_fatty_acid_binding_protein_1_like_Spodoptera_litura
XP_026727985_1_fatty_acid_binding_protein_1_like_Trichoplusia_ni
OQ000859_Mesobiotus_philipinicus_FABP_1
OQ000868_Mesobiotus_philipinicus_FABP_2
OQ000850_Macrobiotus_sp_1_FABP_1
OQ000856_Macrobiotus_joannae_FABP_1
OQ000854_Macrobiotus_pallari_FABP1
OQ000857_Macrobiotus_polonicus_FABP_1
OQ000855_Echiniscoides_sigismundi_FABP1
OQ000846_Batillipes_sp_2_FABP_1
OQ000867_Echiniscus_testudo_FABP_2
OQ000873_Echiniscus_testudo_FABP_3
OQ000845_Pseudoechiniscus_sp_FABP_1
OQ000870_Viridiscus_sp_1_FABP_3
OQ000847_Echiniscus_sp_FABP_1
OQ000872_Echiniscus_sp_FABP_3
OQ000869_Viridiscus_sp_3_FABP_3
OQ000871_Pseudoechiniscus_sp_FABP_3
OQ000851_Cornechiniscus_lobatus_FABP_1
OQ000853_Echiniscus_testudo_FABP_1
OQ000848_Viridiscus_sp_1_FABP_1
OQ000874_Viridiscus_sp_3_FABP_4
OQ000852_Viridiscus_perviridis_2_FABP_1
OQ000849_Viridiscus_sp_3_FABP_1
OQ000862_Echiniscus_sp_FABP_2
OQ000860_Viridiscus_sp_2_FABP_1
100
100
100
100
100
89
100
91
99
100
100
97
97
100
100
100
92
100
100
100
99
94
96
100
83
100
100
94
98
85
86
98
100
79
100
100
100
82
100
100
99
100
100
100
99
77
99
99
99
96
100
85
99
73
100
86
87
95
85
98
100
100
100
99
88
100
89
100
87
100
100
100
99
100
100
100
93
100
100
100
100
100
75
100
77
97
97
97
100
97
100
100
99
100
100
100
99
100
100
100
100
99
100
100
100
70
100
84
71
97
100
100
97
99
100
99
99
0.4

### Supplementary Figure 11

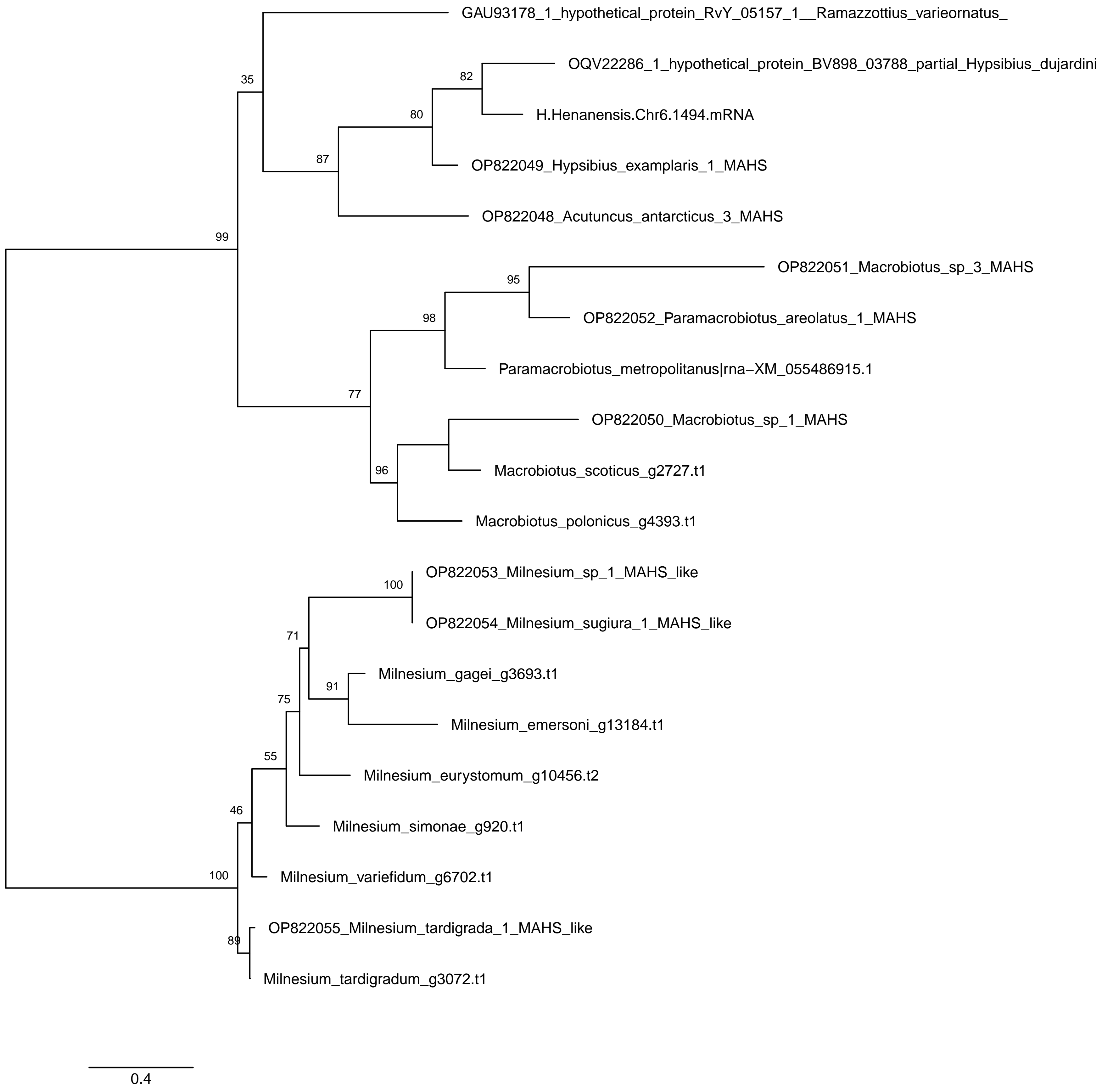

GAU93178_1_hypothetical_protein_RvY_05157_1__Ramazzottius_varieornatus_
35
OQV22286_1_hypothetical_protein_BV898_03788_partial_Hypsibius_dujardini
82
H.Henanensis.Chr6.1494.mRNA
80
OP822049_Hypsibius_examplaris_1_MAHS
87
OP822048_Acutuncus_antarcticus_3_MAHS
99
OP822051_Macrobiotus_sp_3_MAHS
95
OP822052_Paramacrobiotus_areolatus_1_MAHS
98
Paramacrobiotus_metropolitanus|rna–XM_055486915.1
77
OP822050_Macrobiotus_sp_1_MAHS
Macrobiotus_scoticus_g2727.t1
96
Macrobiotus_polonicus_g4393.t1
OP822053_Milnesium_sp_1_MAHS_like
100
OP822054_Milnesium_sugiura_1_MAHS_like
71
Milnesium_gagei_g3693.t1
91
Milnesium_emersoni_g13184.t1
75
Milnesium_eurystomum_g10456.t2
55
Milnesium_simonae_g920.t1
46
Milnesium_variefidum_g6702.t1
100
OP822055_Milnesium_tardigrada_1_MAHS_like
89
Milnesium_tardigradum_g3072.t1
0.4

### Supplementary Figure 12

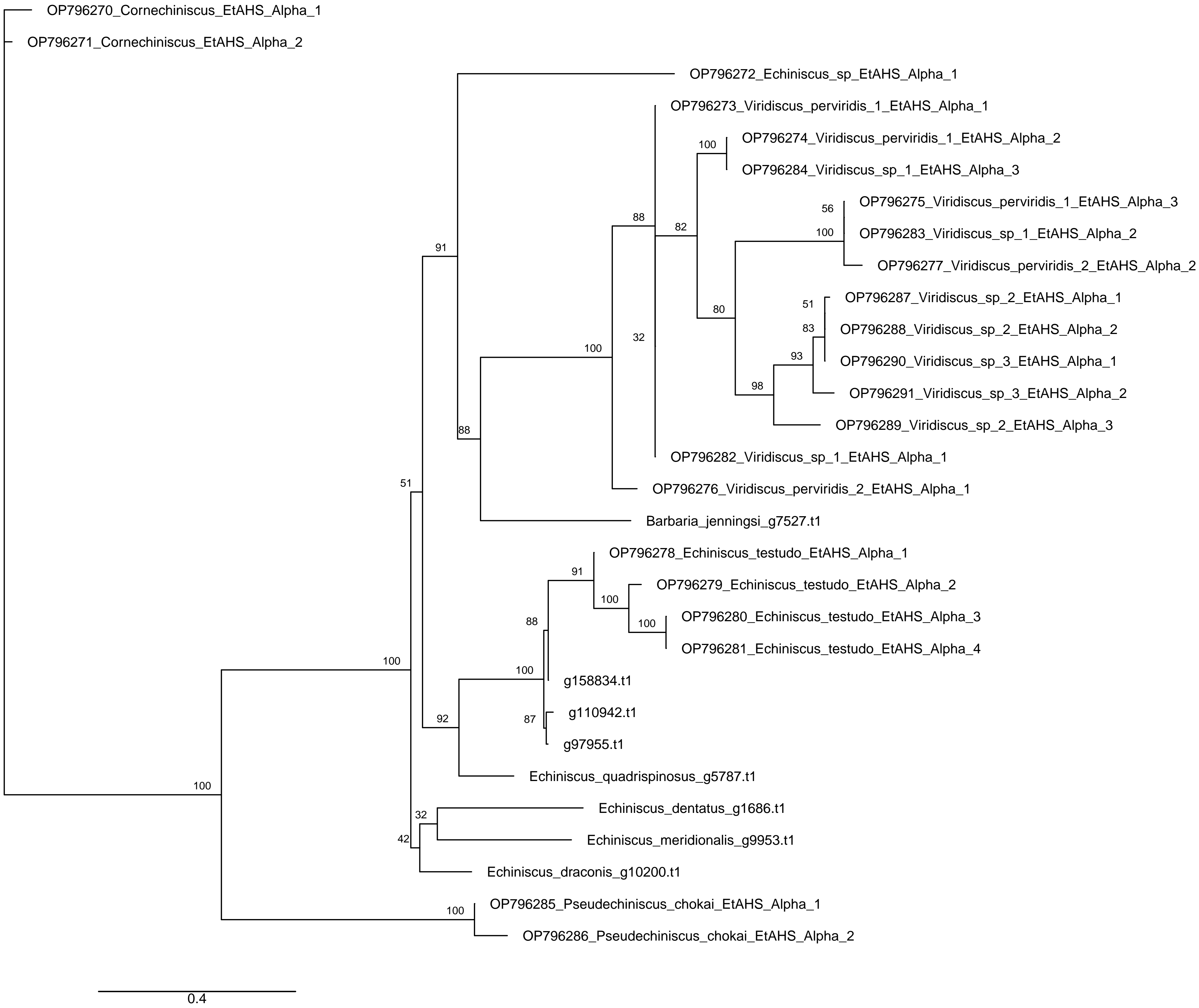

OP796270_Cornechiniscus_EtAHS_Alpha_1
OP796271_Cornechiniscus_EtAHS_Alpha_2
OP796272_Echiniscus_sp_EtAHS_Alpha_1
OP796273_Viridiscus_perviridis_1_EtAHS_Alpha_1
100
OP796274_Viridiscus_perviridis_1_EtAHS_Alpha_2
OP796284_Viridiscus_sp_1_EtAHS_Alpha_3
56
OP796275_Viridiscus_perviridis_1_EtAHS_Alpha_3
88
82
100
OP796283_Viridiscus_sp_1_EtAHS_Alpha_2
91
OP796277_Viridiscus_perviridis_2_EtAHS_Alpha_2
51
OP796287_Viridiscus_sp_2_EtAHS_Alpha_1
80
83
OP796288_Viridiscus_sp_2_EtAHS_Alpha_2
32
100
93
OP796290_Viridiscus_sp_3_EtAHS_Alpha_1
98
OP796291_Viridiscus_sp_3_EtAHS_Alpha_2
88
OP796289_Viridiscus_sp_2_EtAHS_Alpha_3
OP796282_Viridiscus_sp_1_EtAHS_Alpha_1
51
OP796276_Viridiscus_perviridis_2_EtAHS_Alpha_1
Barbaria_jenningsi_g7527.t1
OP796278_Echiniscus_testudo_EtAHS_Alpha_1
91
OP796279_Echiniscus_testudo_EtAHS_Alpha_2
100
OP796280_Echiniscus_testudo_EtAHS_Alpha_3
88
100
OP796281_Echiniscus_testudo_EtAHS_Alpha_4
100
100
g158834.t1
92
87
g110942.t1
g97955.t1
Echiniscus_quadrispinosus_g5787.t1
100
Echiniscus_dentatus_g1686.t1
32
42
Echiniscus_meridionalis_g9953.t1
Echiniscus_draconis_g10200.t1
OP796285_Pseudechiniscus_chokai_EtAHS_Alpha_1
100
OP796286_Pseudechiniscus_chokai_EtAHS_Alpha_2
0.4

### Supplementary Figure 13

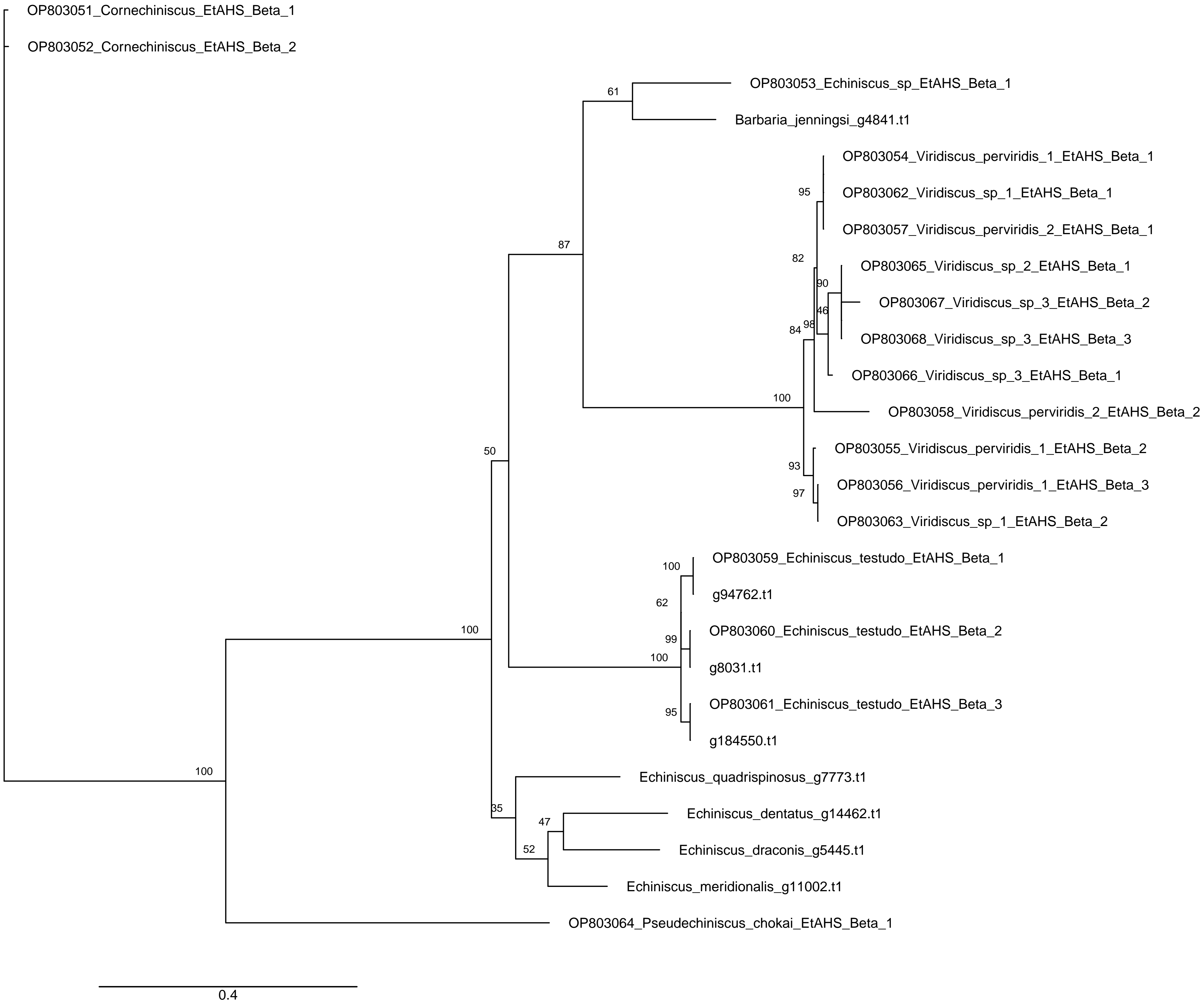

OP803051_Cornechiniscus_EtAHS_Beta_1
OP803052_Cornechiniscus_EtAHS_Beta_2
61
OP803053_Echiniscus_sp_EtAHS_Beta_1
Barbaria_jenningsi_g4841.t1
87
95
OP803054_Viridiscus_perviridis_1_EtAHS_Beta_1
OP803062_Viridiscus_sp_1_EtAHS_Beta_1
OP803057_Viridiscus_perviridis_2_EtAHS_Beta_1
82
90
46
98
84
OP803065_Viridiscus_sp_2_EtAHS_Beta_1
OP803067_Viridiscus_sp_3_EtAHS_Beta_2
OP803068_Viridiscus_sp_3_EtAHS_Beta_3
OP803066_Viridiscus_sp_3_EtAHS_Beta_1
100
OP803058_Viridiscus_perviridis_2_EtAHS_Beta_2
50
93
97
OP803055_Viridiscus_perviridis_1_EtAHS_Beta_2
OP803056_Viridiscus_perviridis_1_EtAHS_Beta_3
OP803063_Viridiscus_sp_1_EtAHS_Beta_2
100
62
OP803059_Echiniscus_testudo_EtAHS_Beta_1
g94762.t1
99
100
OP803060_Echiniscus_testudo_EtAHS_Beta_2
g8031.t1
95
OP803061_Echiniscus_testudo_EtAHS_Beta_3
g184550.t1
100
100
35
Echiniscus_quadrispinosus_g7773.t1
47
52
Echiniscus_dentatus_g14462.t1
Echiniscus_draconis_g5445.t1
Echiniscus_meridionalis_g11002.t1
OP803064_Pseudechiniscus_chokai_EtAHS_Beta_1
0.4
